# Building the experimental foundations for rubber dandelion as a plant model system

**DOI:** 10.64898/2026.12.05.771388

**Authors:** Michael Burgis, Anne Schmitt, Merle Wagner, Cedric K. Brinkmann, Timo Engelsdorf, Jennifer A. N. Brophy, Felix Willmund, René Inckemann

**Author notes:** corresponding authors: René Inckemann; Felix Willmund.

## Abstract

Natural rubber is an indispensable industrial material supplied almost exclusively by the tropical tree *Hevea brasiliensis*, leaving global supply fundamentally fragile. Rubber dandelion (*Taraxacum kok-saghyz*, TKS) is a promising alternative and model for rubber and laticifer biology. However, genetic studies remain hindered by a lack of rapid transient assays and reliable regulatory elements, as the CaMV 35S promoter performs poorly and undergoes silencing in Asteraceae. Here, we address both gaps by establishing three complementary experimental platforms and a genetic toolkit. First, we developed an efficient *Agrobacterium*-mediated leaf infiltration protocol by systematic optimisation of strain choice, infiltration procedure and a T-DNA architecture that suppresses host immunity and post-transcriptional gene silencing, enabling robust betalain (RUBY) and fluorescent readouts. Second, we optimised PEG-mediated protoplast transfection by varying cell density, PEG concentration and incubation time, enabling ratiometric part screening. Third, we established a tissue-culture-free *Rhizobium rhizogenes* K599 hairy root system by transferring the induction conditions,developed for leaf infiltration and combining them with a binary vector carrying Ri-plasmid T-DNA borders, yielding stably transformed roots within 14 days. Using these platforms, we characterised 13 transcriptome-selected endogenous and 5 heterologous promoter–5′UTR elements alongside 18 terminators, the most active of which form a core toolkit of 3 endogenous and 5 heterologous ubiquitin promoters spanning tunable to high expression in leaves and roots. Together, these platforms and parts establish TKS as a tractable system for rubber and laticifer biology, providing the tools for engineering a temperate source of natural rubber.

## Introduction

Natural rubber (NR) is an indispensable industrial raw material whose blend of mechanical and thermal properties is still not matched by any synthetic polymer. It underpins the manufacture of more than 50,000 distinct products, from tires to medical devices, and global consumption has risen to roughly 15 million tonnes per year (Cherian *et al*., 2019; Yong *et al*., 2025). Despite this scale and strategic relevance, essentially all commercial NR is obtained from the latex of a single tropical tree species, *Hevea brasiliensis*. This dependence makes the global NR supply structurally fragile, as close to 90% of production comes from a small number of Southeast Asian countries. Plantations take several years to reach their first harvest, and the crop remains vulnerable to fungal pathogens, most notably *Pseudocercospora ulei*, the causal agent of South American leaf blight (Guyot and Le Guen, 2018). Climate change and land-use competition in the producing regions add further pressure. Establishing a temperate, geographically diversified source of high-quality NR is therefore of utmost importance. Finding a viable alternative to Hevea, however, is far from straightforward. Although more than 2,500 plant species synthesise *cis*-1,4-polyisoprene, only a small subset accumulates it in quantities and qualities that are economically relevant. Guayule (*Parthenium argentatum*) and rubber dandelion (*Taraxacum kok-saghyz*, TKS) have consistently emerged as the most promising alternatives (Beilen and Poirier, 2007). TKS is particularly attractive, because the rubber that accumulates in its roots is chemically and physically comparable to *Hevea* rubber, and, unlike a tree crop, it is compatible with fully mechanised planting and harvesting in temperate agricultural systems. Beyond its agronomic potential, TKS has considerable value as an experimental model system for rubber biology and laticifer biology. *Hevea* is poorly suited to this role, given a juvenile phase of typically five to eight years from planting to flowering and persistent constraints on genetic transformation efficiency (Clément-Demange *et al*., 2007). TKS, by contrast, has shorter generation times, can be genetically transformed with reasonable efficiency (Yang *et al*., 2024, 2026) and can be propagated clonally through tissue culture or, more simply, through root cuttings, a convenience shared by only a few model species. However, the molecular toolbox available for TKS still lags behind that of established models, a limitation shared across the Asteraceae. Despite being the largest angiosperm family, the Asteraceae remain among the most poorly represented in terms of validated genetic tools, sequenced genomes and transient testing methods (Darqui *et al*., 2021; Xie *et al*., 2024).

Although a simplified stable transformation system for TKS is available (Cao, Xie, Song, Zhao, *et al*., 2023), no efficient transient leaf infiltration method for the rapid validation of gene function and the optimisation of biotechnological tools has been described, with the only protocol reported for the genus, in common dandelion (*T. officinale*), achieving limited efficiency (Dinkeloo *et al*., 2021). As a result, studies on TKS genes usually rely on *Nicotiana benthamiana* instead. This substitute does not always give a true picture: when TKS *cis*-prenyltransferases were expressed in tobacco leaves, they were also found in the nucleus, which is hard to reconcile with polyisoprene synthesis at the rubber particle membrane and is more likely an artefact of the foreign host (Xu *et al*., 2025). More fundamentally, none of the established model species contains laticifers, the specialised cells in which rubber is synthesised and stored, and which in other plants produce pharmaceutically important alkaloids.

A second major constraint lies in the lack of suitable regulatory sequences to drive gene expression in these species. The Cauliflower Mosaic Virus 35S promoter, the default constitutive driver in plant biotechnology, performs poorly and unpredictably across the Asteraceae. In lettuce, *chrysanthemum* and sunflower, 35S-driven transgenes have repeatedly been reported to be weakly or non-constitutively expressed, to be silenced in association with methylation of the promoter sequence, and to become unstable and lost after only two or three generations (Pang *et al*., 1996; McCabe *et al*., 1999; Annadana *et al*., 2002; Outchkourov *et al*., 2003; Dubois *et al*., 2005; Hirai *et al*., 2011; Okumura *et al*., 2016; Kishi-Kaboshi *et al*., 2019). The consequences extend beyond the gene of interest, since 35S can also interfere with the expression of the adjacent selection marker and thereby depress transformation efficiency itself, an effect that is relieved by substituting a promoter of Asteraceae origin. Reliable expression in this family has therefore generally depended on endogenous or closely related regulatory sequences rather than on the standard viral element (Darqui *et al*., 2021; Radonic, 2010). Promoters, however, are only a part of an expression cassette. Terminators are increasingly recognised as active determinants of expression strength (Diamos and Mason, 2018) rather than passive stop signals, strongly influencing transcript levels and the likelihood that a transgene is silenced (Kawazu *et al*., 2019; Felippes *et al*., 2020). Since the strengths of both elements differ between species, neither can simply be imported from *Arabidopsis* or tobacco, and no characterised set of parts is currently available for TKS.

Here we address both bottlenecks. By combining a set of improvements in genetic construct design with a systematic test of infiltration parameters, we developed a highly efficient *Agrobacterium*-mediated leaf infiltration protocol for TKS, to our knowledge, the first reported for this species. Among the variables tested, the *Agrobacterium* strain had the greatest impact. We further optimised transient protoplast transformation with a focus on the DNA delivery step, and established a rapid hairy root system that yields stably integrated constructs within 14 days without any tissue culture. Using these complementary platforms, we screened 13 endogenous and 5 heterologous promoters together with 18 terminators. From this we defined a toolkit of 3 endogenous and 5 heterologous promoters that support high, reliable and tunable expression in dandelion, and confirmed the activity of selected promoters in root tissue by stable hairy root transformation. Together, these methods and validated parts provide a foundation for functional genetics, rapid gene validation and metabolic engineering in TKS, and offer a starting point for the wider Asteraceae family.

## Results

### Three complementary testing platforms for *T. kok-saghyz*

To develop *T. kok-saghyz* (TKS) into a tractable model system and close the gap to established plant models such as *Nicotiana benthamiana*, we set out to establish rapid transient assays, an improved composite hairy root protocol, and a validated set of genetic parts for this species (Figure 1).

**Figure 1:**
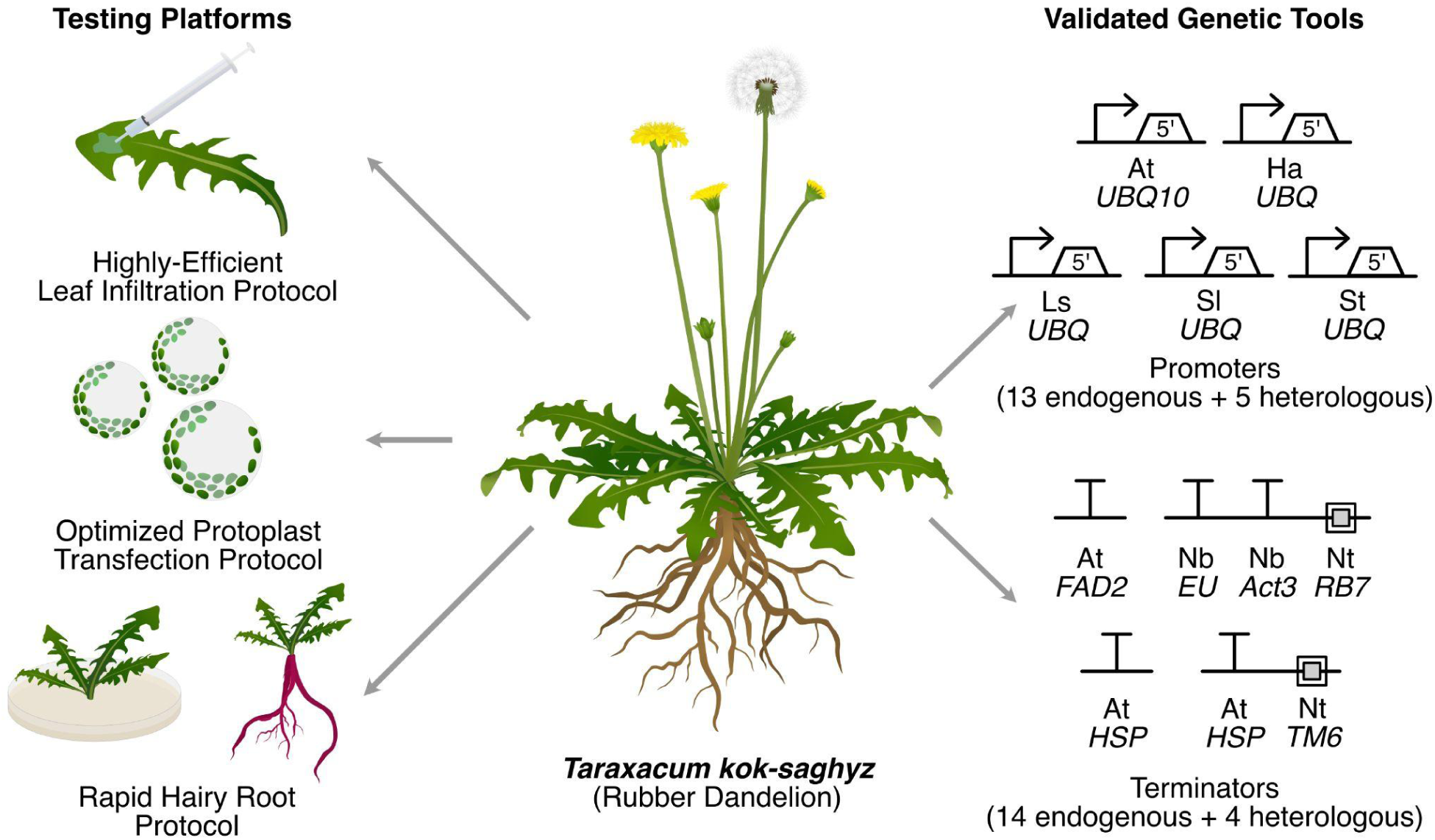
Three complementary testing platforms were used for rapid part characterisation in *Taraxacum kok-saghyz*: a highly efficient leaf infiltration protocol, an optimised protoplast transfection protocol, and a rapid hairy root transformation protocol. These platforms were used to validate a set of genetic parts comprising 13 endogenous and 5 heterologous promoter–5′UTR combinations and 14 endogenous and 4 heterologous terminators. Genetic elements are represented using [SBOL (Synthetic Biology Open Language) visual glyphs](https://sbolstandard.org/visual-glyphs/), with the addition of a 5’ label within the trapezoidal glyph to indicate the 5’ untranslated region. Abbreviations: At*: Arabidopsis thaliana;* Ha*: Helianthus annuus;* Ls*: Lactuca sativa;* Nb*: Nicotiana benthamiana;* Nt*: Nicotiana tabacum;* Sl*: Solanum lycopersicum;* St*: Solanum tuberosum*.

### *Agrobacterium* strain choice and T-DNA design enable efficient leaf infiltration in *T. kok-saghyz*

As a first platform, we aimed for a leaf-infiltration based transient assay as straightforward as agroinfiltration in *N. benthamiana*. As a readout we chose the RUBY reporter, which converts tyrosine into the red pigment betalain (He *et al*., 2020). Initial infiltrations, however, yielded little or no detectable betalain, indicating that the standard procedure was not directly transferable to TKS (data not shown).

We therefore first examined the influence of the *Agrobacterium* strain. Four strains (LBA4404, GV3101, EHA105 and AGL-1) were compared under otherwise identical conditions (Figure 2a,b). Infiltration with GV3101, the strain used in our initial attempts, as well as with LBA4404, gave betalain levels indistinguishable from the non-expressing control. In contrast, EHA105 and AGL-1 produced strong, visible pigmentation with significantly higher betalain contents, identifying strain choice as a decisive and previously unappreciated parameter for this species. AGL-1 yielded the highest betalain levels and was used for all subsequent experiments.

**Figure 2:**
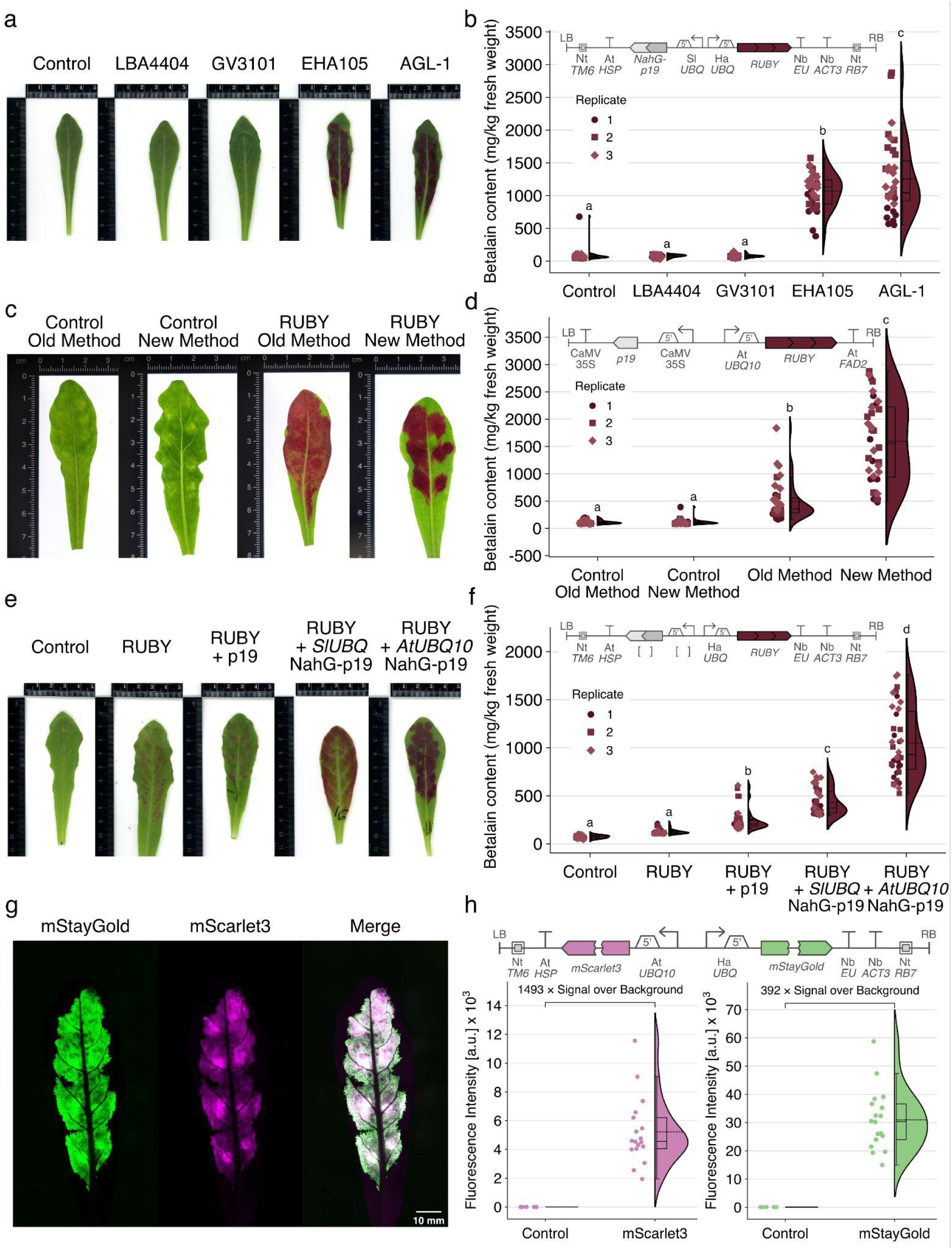
Optimisation of *Agrobacterium-*mediated leaf infiltration in *T. kok-saghyz*. **(a, b)** Betalain accumulation from the RUBY reporter 7 days post infiltration (dpi; counted from the start of the 24 h dark incubation) after infiltration with *Agrobacterium tumefaciens* strains LBA4404, GV3101, EHA105 and AGL-1. Control: wild-type leaves infiltrated with *A. tumefaciens* carrying NahG-p19 only. **(c, d)** Betalain accumulation after bacterial preparation by the previously established protocol (Old Method; Mangano *et al*., 2014) or the optimised protocol (New Method; Zhang *et al*., 2020). Controls: wild-type leaves infiltrated with *A. tumefaciens* carrying NahG–p19 only, prepared by the corresponding method. **(e, f)** Betalain accumulation in leaves infiltrated with RUBY alone or together with p19, Sl *UBQ*-driven NahG–p19 or At *UBQ10*-driven NahG–p19. Control: wild-type leaves infiltrated with p19. **(g, h)** The orthogonal fluorescent reporters mStayGold and mScarlet3 in infiltrated leaves, giving 1,493-fold and 392-fold signal over background, respectively. Point shape in (b, d, f) denotes one of three separate experimental days, consisting of three biological replicates (three individual plants) with four technical replicates each (n = 12; individual leaf disks); points in (h) are 18 replicates (n = 18; individual leaf disks) from three biological replicates (individual plants). Statistical significance was assessed by Tukey’s HSD test in (b, d, f). Raincloud plots: centre line, median; dashed line, mean; box limits, 25th/75th percentile; whiskers, 1.5× interquartile range. Ruler in cm in (a, c, e); scale bar in (g), 10 mm.

We next asked whether the infiltration procedure itself could be improved. We compared our standard liquid-culture-based protocol (Mangano *et al*., 2014) with the method of Zhang *et al*., 2020, which was reported to enable transient transformation across multiple plant species. The two procedures differ in three main respects: bacteria are grown on solid YEB induction medium rather than in liquid culture prior to infiltration, a different infiltration buffer is used, and infiltrated plants are incubated in the dark for 24 h. The Zhang-based procedure significantly increased betalain accumulation over the liquid-culture protocol (Figure 2c,d), and was adopted as the standard method hereafter.

Having optimised the biological and procedural parameters, we turned to the design of the T-DNA construct itself. Transient expression in leaves is limited by the plant immune response and by post-transcriptional gene silencing (PTGS), both of which restrict the duration and level of transgene expression. We therefore incorporated a cassette encoding the salicylate hydroxylase NahG and the viral silencing suppressor p19 (Wang *et al*., 2026) as a single open reading frame separated by a P2A self-cleaving peptide, so both processes are counteracted at once. In addition, we replaced single terminators with chimeric long terminator arrangements, including matrix attachment regions (MARs), which have been reported to strongly enhance transient expression. Leaves infiltrated with RUBY constructs carrying the NahG-p19 cassette accumulated significantly more betalain than the control and more than constructs expressing p19 alone (Figure 2e,f). The promoter driving NahG-p19 also influenced the outcome, with the *Arabidopsis thaliana UBQ10* promoter giving significantly higher betalain levels than the tomato *UBQ* promoter.

Finally, we tested whether the optimised system also supports the detection of fluorescent reporters. Leaves infiltrated with constructs encoding the green fluorescent protein mStayGold and the red fluorescent protein mScarlet3 showed bright, uniform fluorescence across the infiltrated area (Figure 2g), corresponding to 1,493-fold and 392-fold signal over the non-infiltrated control, respectively (Figure 2h).

### Optimised PEG-mediated DNA delivery enables efficient protoplast transfection

Leaf infiltration provides a convenient in-planta readout, but its throughput is limited by the number of leaves that can be infiltrated and processed in parallel. We therefore optimised mesophyll protoplast transfection as a complementary platform, better suited to screening larger numbers of genetic parts in a multiwell format. Isolation of mesophyll protoplasts from *T. kok-saghyz* has recently been described (Li *et al*., 2026). We established our own digestion conditions (see Material and Methods) and first verified that they yield intact, metabolically active cells. Viability was assessed by staining with fluorescein diacetate (FDA). Ten independent fields of view were imaged by confocal microscopy and viability was scored as the fraction of protoplasts showing both fluorescein and chlorophyll autofluorescence relative to those showing autofluorescence alone (Figure 3a). Mean viability of freshly isolated protoplasts was 94.3% (Figure 3b), comparable to the highest viability reported for *T. kok-saghyz* mesophyll protoplasts (Li *et al*., 2026). With the isolation step not limiting, we concentrated our optimisation on DNA delivery.

**Figure 3:**
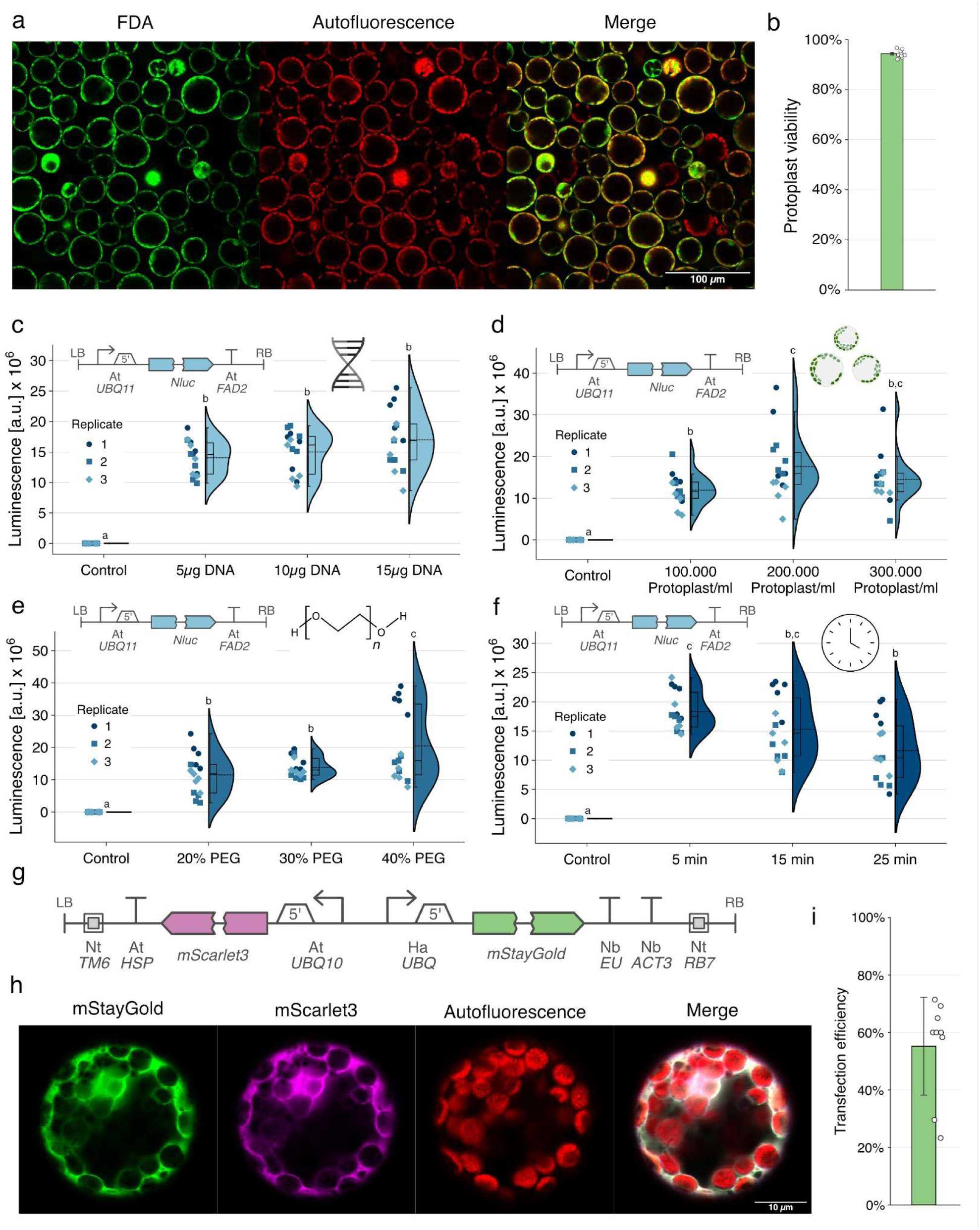
Isolation and optimisation of PEG-mediated transfection of *T. kok-saghyz* mesophyll protoplasts. (a) Fluorescein diacetate (FDA) staining (0.01% for 2 min) and chlorophyll autofluorescence of freshly isolated protoplasts, used to assess viability prior to transfection. (b) Protoplast viability, calculated as the fraction of protoplasts showing both fluorescein and autofluorescence signal relative to those showing autofluorescence alone (mean ± SD; n = 10 images from a single protoplast isolation). (c–f) NanoLuc luminescence as a function of DNA amount, protoplast density, PEG concentration, and PEG incubation time, each varied while the remaining parameters were held at [10 µg DNA, 2 × 10⁵ protoplasts ml⁻¹, 40% PEG4000, 5 min]. Control: untransfected protoplasts. (g) The dual-reporter construct pTKS_L2_004 was used for orthogonal validation. (h) mStayGold and mScarlet3 fluorescence in single protoplasts. Point shape in (c–f) denotes one of three independent protoplast isolations (three separate days), each comprising 5 technical replicates (n = 5; individual transfections). Statistical significance was assessed by Tukey’s HSD test (different letters denote p < 0.05). Raincloud plots: centre line, median; dashed line, mean; box limits, 25th/75th percentile; whiskers, 1.5× interquartile range. Scale bars, 100 µm in (a) and 10 µm in (h). (i) Transfection efficiency, calculated as the fraction of protoplasts showing mStayGold and mScarlet fluorescence relative to those showing chlorophyll autofluorescence, 16 h after transfection with pTKS_L2_004 (mean ± SD; n = 9 images, 169 protoplasts, from a single protoplast isolation).

Transfection efficiency was monitored using a construct encoding the small luciferase NanoLuc, whose luminescence served as a proxy for the efficiency of DNA uptake and expression. Each parameter was varied individually while all others were held constant.

We first varied the amount of plasmid DNA per transfection. Luminescence was indistinguishable across the range tested (Figure 3c), and 10 µg was adopted for all further experiments as a compromise between robust signal and DNA consumption. We next varied protoplast density. Increasing the density from 1 × 10⁵ to 2 × 10⁵ protoplasts/ml resulted in significantly higher luminescence, whereas a further increase to 3 × 10⁵ protoplasts/ml gave no additional gain (Figure 3d), and 2 × 10⁵ protoplasts/ml was used subsequently. Variation of the PEG4000 concentration showed that 40% PEG yielded significantly higher luminescence than 20% or 30% (Figure 3e), and this concentration was retained. Finally, the duration of the PEG incubation significantly affected the readout, with 5 and 25 min differing significantly from one another (Figure 3f). We adopted the 5 min incubation, as it showed the highest signal. In practice, large sets of constructs are therefore processed in successive batches rather than in a single run.

We then validated the protocol with an orthogonal fluorescent readout. Protoplasts were transfected with a dual-reporter construct expressing mScarlet3 and mStayGold from separate cassettes (Figure 3g). Both reporters produced a strong signal distributed throughout the cytosol and clearly distinct from the chloroplast-associated autofluorescence, confirming that the signal originates from the transgenes rather than from endogenous pigments (Figure 3h). Quantification in a plate reader gave a 206-fold and 26-fold signal over the non-transfected control for mScarlet3 and mStayGold, respectively (Figure S1).

We next used the same construct to determine what fraction of the population is transfected under these conditions. Nine independent fields of view were imaged by confocal microscopy 16 h after transfection, and transfection efficiency was scored as the fraction of protoplasts showing mStayGold and mScarlet3 fluorescence relative to those showing chlorophyll autofluorescence (Figure S2). Across 169 protoplasts, mean transfection efficiency was 55.2% (Figure 3i).

### Transcriptome analysis identifies constitutively expressed genes as a source of endogenous parts

With two transient testing platforms in place, we next used them to test a set of characterised regulatory parts for *T. kok-saghyz*. The standard elements of plant biotechnology are a poor starting point for this species. The CaMV 35S promoter is expressed weakly and unpredictably across the Asteraceae and is prone to methylation-associated silencing (Kishi-Kaboshi *et al*., 2019; Okumura *et al*., 2016), and the widely used nos terminator is among the weakest terminators available. Its inefficient 3′-end processing allows read-through and unpolyadenylated transcripts that are converted by RDR6 into siRNAs, triggering PTGS (Felippes *et al*., 2020). We therefore deliberately excluded viral and *Agrobacterium*-derived elements and sought parts of plant origin that would support both strong constitutive overexpression and the finer tuning of expression levels.

Two complementary strategies were pursued. The first was the de novo identification of endogenous *T. kok-saghyz* regulatory elements from transcriptome data. The second drew on published work: a *Lactuca sativa* UBQ promoter has already been shown to be functional in *T. kok-saghyz (Känel et al., 2026)*, and we extended this by including UBQ promoters from further species that have been reported to drive high expression in *Nicotiana tabacum (Kumar et al., 2022)*.

To identify endogenous parts, we reanalysed the publicly available *T. kok-saghyz* tissue transcriptome (Lin *et al*., 2018), which covers twelve conditions across eight tissue types, with main root, lateral root, stem and leaf each sampled at a young and a mature stage. Reads were requantified against a re-annotated version of the *T. kok-saghyz* genome that includes 5′UTRs, coding sequences and putative 3′UTRs, so that regulatory sequences could be assigned to individual transcripts.

Following the approach of Zhou *et al*., 2023, genes were selected on two criteria simultaneously: a high mean expression level across all tissues, and a low variance between them. Plotting transcript mean against variance resolved these two properties across the transcriptome and allowed thresholds to be placed at the 95th percentile of mean expression and the 35th percentile of variance (Figure 4a). This intersection retained 257 candidate genes, from which 18 were selected for part construction (see Material and Methods).

**Figure 4:**
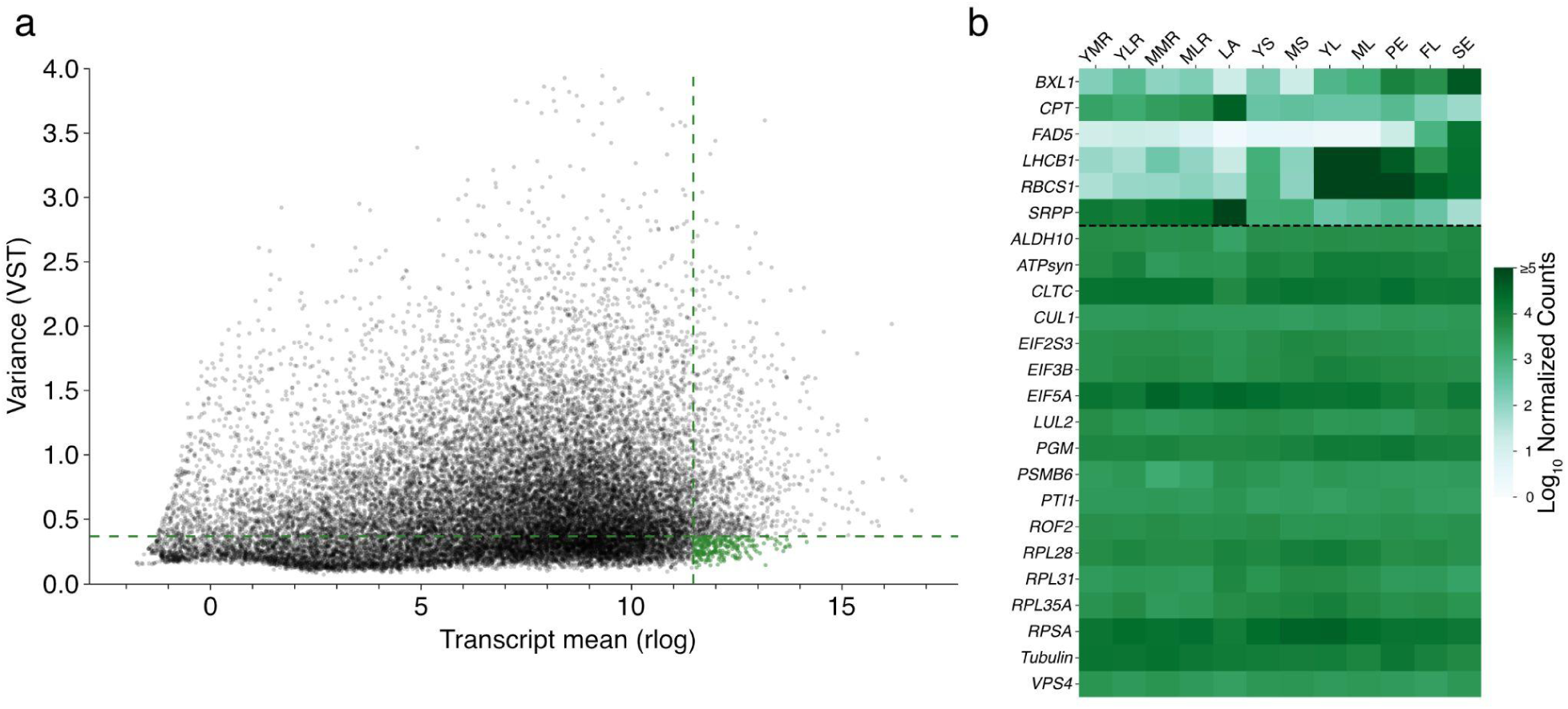
Transcriptome-guided selection of candidate promoters and terminators. **(a)** Transcript mean against variance across the *T. kok-saghyz* tissue transcriptome (Lin *et al*., 2018). Dashed lines mark the selection thresholds (mean > 95th percentile; variance < 35th percentile); green points are the candidates taken forward (final selection described in methods section). **(b)** Heatmap of log₁₀-normalised expression across twelve tissues for known variably expressed genes (top) and the 18 candidate stably expressed genes selected for characterisation (bottom). Tissue abbreviations: YMR, young main root; YLR, young lateral root; MMR, mature main root; MLR, mature lateral root; LA, latex; YS, young stem; MS, mature stem; YL, young leaf; ML, mature leaf; PE, peduncle; FL, flower; SE, seed. Quality control of the underlying RNA-seq data is shown in Figure S3 and the corresponding bar plots to Figure 4b in Figure S4.

Comparison of the selected genes with a reference set of known variably expressed genes confirmed the selection (Figure 4b). Transcripts such as *RBCS1* and *LHCB1*, encoding photosynthetic components, and the rubber biosynthesis genes *SRPP* and *CPT1* showed the expected strong tissue dependence. The 18 candidates, in contrast, were expressed at uniformly high levels across all twelve tissues, including latex, with no apparent tissue or developmental bias. Quality control of the underlying RNA-seq data is given in Figure S3, and the corresponding bar plots in Figure S4.

### Endogenous promoter–5′UTR and terminator parts span a wide range of activities in protoplasts

Because the number of parts to be tested exceeded what could reasonably be handled by leaf infiltration, characterisation was carried out in the optimised protoplast system. To compare parts across independent protoplast isolations and transfections, we used a ratiometric construct in which NanoLuc reports the activity of the tested part and a Firefly luciferase cassette, held constant across all constructs, serves as an internal normalisation standard. Within each series, the constructs differ only at the position of the element being characterised, so that differences in the NanoLuc/Firefly ratio can be attributed to the part itself rather than to variation in transfection efficiency or cell number.

Promoter-5′UTR parts spanned a wide range of activities, covering roughly three orders of magnitude between the weakest and the strongest candidate (Figure 5a). Several endogenous candidates supported high expression, identifying them as promising elements for constitutive overexpression in *T. kok-saghyz*, while the remainder of the series fills the intermediate range and provides the graded set required for tuning expression levels. For comparison, we included the UBQ promoter-5′UTR from *Helianthus annuus* (Ha *UBQ*), an Asteraceae element we subsequently used as the reference part throughout this work. Ha *UBQ* gave a higher signal than the CaMV 35S promoter assayed in parallel.

**Figure 5:**
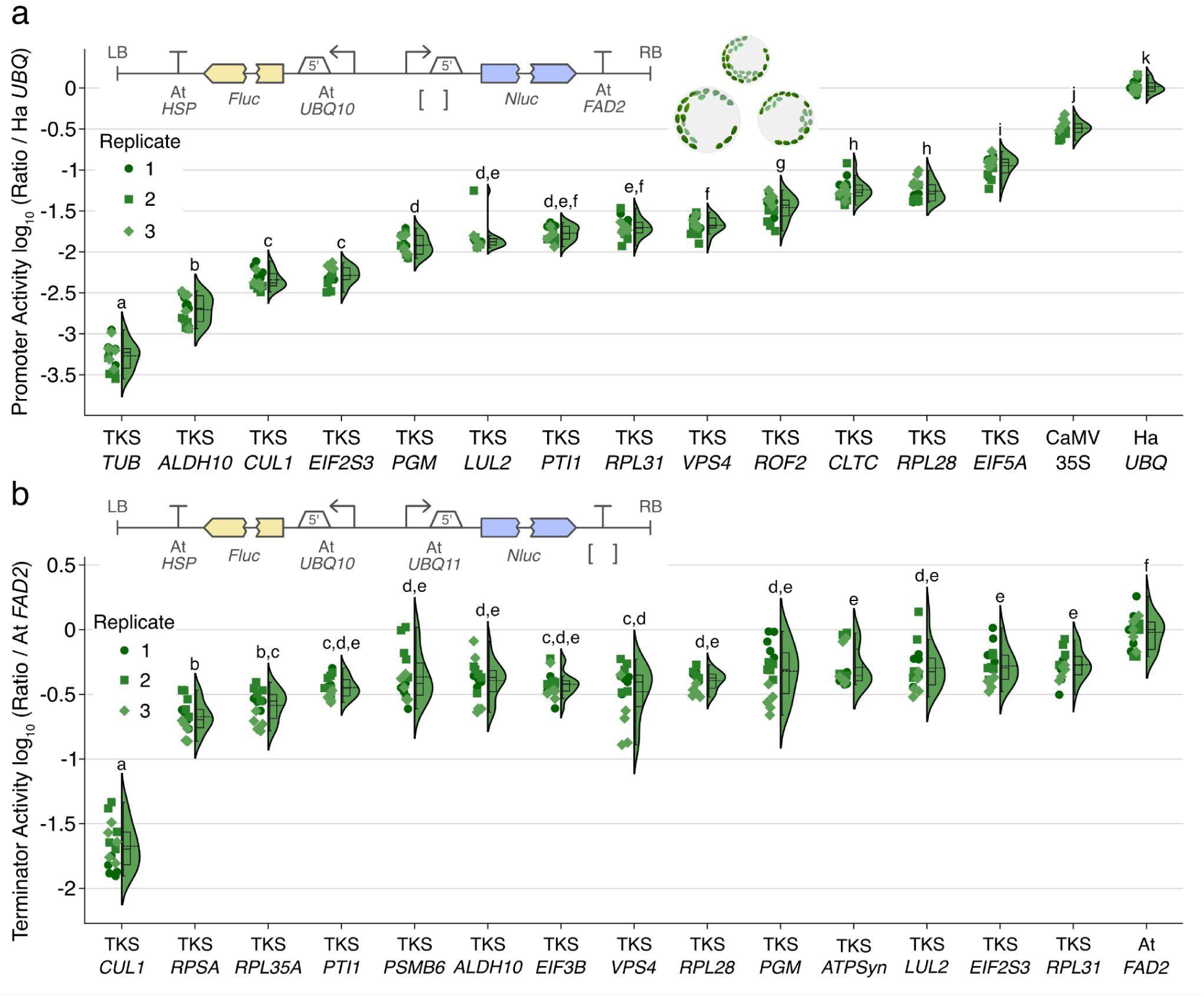
Dual-luciferase characterisation of candidate promoter-5′UTR and terminator parts in *T. kok-saghyz* protoplasts. Parts identified in the RNA-seq screen (Figure 4) were assayed alongside heterologous reference parts. **(a)** Promoter–5′UTR activity, given as log₁₀ (Nluc/Fluc) relative to the Ha *UBQ* promoter-5′UTR. **(b)** Terminator activity, given as log₁₀ (Nluc/Fluc) relative to the At *FAD2* terminator. Point shape denotes one of three independent protoplast isolations (three separate days), each comprising 5 technical replicates (n = 5; individual transfections). Statistical significance was assessed by Tukey’s HSD test (different letters denote p < 0.05). Raincloud plots: centre line, median; dashed line, mean; box limits, 25th/75th percentile; whiskers, 1.5× interquartile range.

For the characterisation of 3′UTR parts, NanoLuc was instead driven by the *A. thaliana UBQ11* promoter. This promoter of intermediate strength was chosen deliberately, since expression from a very strong promoter risks saturating the readout and masking the comparatively smaller contribution of the terminator. Under these conditions expression varied between the 3’UTR parts, although the overall range was considerably narrower than for the promoters (Figure 5b).

### Endogenous promoter ranking changes in leaves but activity is retained in stably transformed roots

Having characterised the endogenous parts in protoplasts, we asked whether their relative activities are preserved in a different testing system and with a different reporter. Three promoter-5′UTR parts spanning the upper range of the protoplast data, TKS *EIF5A*, TKS *RPL31* and TKS *RPL28*, were cloned upstream of RUBY and assayed by leaf infiltration using the optimised protocol described above.

All three drove visible betalain accumulation in the infiltrated areas and were significantly above the control (Figure 6a,b). The ranking, however, did not follow the protoplast data. TKS *EIF5A*, the strongest promoter–5′UTR in protoplasts, gave only weak pigmentation in leaves, whereas TKS *RPL31* and TKS *RPL28* supported moderate expression, with TKS *RPL28* being the strongest of the three.

**Figure 6:**
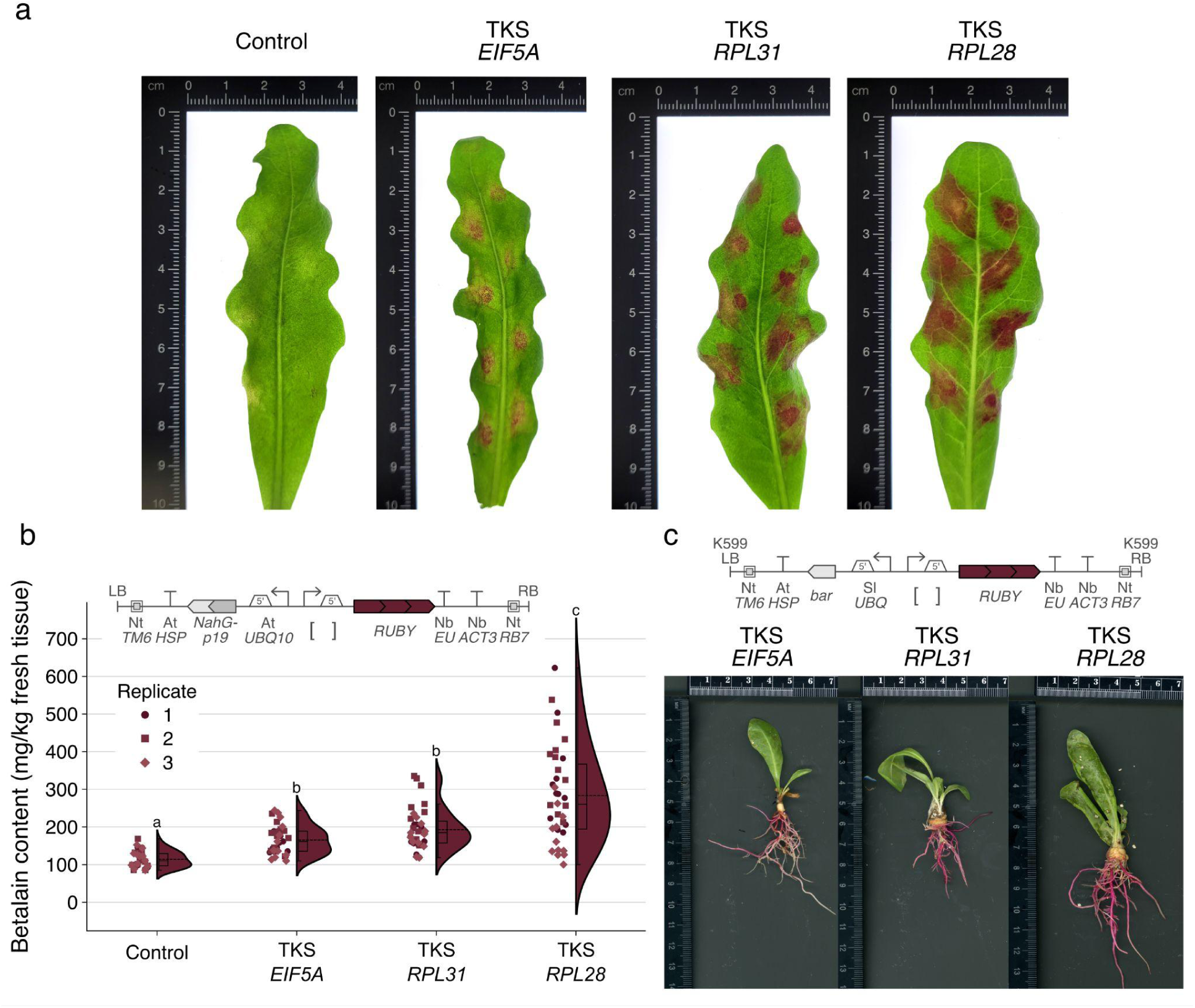
Validation of endogenous promoter–5′UTR parts in leaves and hairy roots. **(a, b)** Betalain accumulation 7 dpi in leaves infiltrated with RUBY constructs driven by the TKS *EIF5A*, TKS *RPL31* or TKS *RPL28* promoter-5′UTR. Control: wild-type leaves infiltrated with NahG–p19. **(c)** Representative hairy roots expressing RUBY under the same three promoter-5′UTRs, generated by *Rhizobium rhizogenes* K599-mediated transformation, as a qualitative *in-planta* validation of relative promoter strength. Point shape in (b) denotes one of three independent biological replicates (three separate days), each comprising 12 technical replicates (n = 12); (c) shows one representative plant per construct from 2 independent transformations (on separate days) with two biological replicates each (individual plants; Figure S6). Statistical significance was assessed by Tukey’s HSD test (different letters denote p < 0.05). Raincloud plots: centre line, median; dashed line, mean; box limits, 25th/75th percentile; whiskers, 1.5× interquartile range. Ruler in cm in (c).

All characterisations up to this point had been carried out transiently and in leaf tissue alone. Two questions remained: whether these parts remain active once stably integrated, where chromatin context rather than T-DNA copy number determines expression, and whether they are active in root tissue, which is the organ of interest for rubber accumulation. To address both questions, we optimised a composite hairy root system based on *Rhizobium rhizogenes*, which is derived from the cut-dip-budding approach previously reported (Cao, Xie, Song, Lu, *et al*., 2023). Rather than optimising it independently, we carried over the conditions established above for leaf infiltration, using solid acetosyringone-containing induction plates in place of liquid culture, the same washing and incubation buffers, and a 24 h dark co-cultivation. The protocol requires no tissue culture at any step, is carried out in vermiculite, and yields transformed hairy roots 14 days after inoculation. It also uses a new binary vector carrying the T-DNA borders of the R. rhizogenes Ri plasmid rather than the A. tumefaciens borders in common use.

Using the same RUBY constructs, all three promoter–5′UTR parts produced pigmented hairy roots, confirming that they are active in root tissue and remain so after stable integration, although TKS *EIF5A* did so in only one of four replicates whereas TKS *RPL31* and TKS *RPL28* were pigmented in all four (Figure 6c).

Taken together, the screen of endogenous elements yielded three promoter-5′UTR parts that drive distinct expression levels and that are active in roots as well as leaves, in both transient and stably integrated contexts.

### Heterologous UBQ promoters drive high expression across all three platforms

We next turned to the second strategy for identifying strong promoter elements. Ubiquitin promoters are among the most reliable constitutive drivers in plants, and a *Lactuca sativa* UBQ promoter has already been shown to be functional in *T. kok-saghyz* (Känel *et al*., 2026). We therefore selected a series of UBQ promoter–5′UTR parts, which have been previously reported and characterised as high-expressing (Kumar *et al*., 2022), covering *Helianthus annuus* (Ha), *Solanum lycopersicum* (Sl), *Solanum tuberosum* (St) and the Ls promoter. The widely used *A. thaliana UBQ10* promoter and the CaMV 35S promoter were included as references (Grefen *et al*., 2010; Odell *et al*., 1985).

Assayed in protoplasts by dual-luciferase, all five UBQ promoters supported high NanoLuc expression (Figure 7a). In contrast to the endogenous series, which spanned several orders of magnitude, the UBQ promoters differed from one another by less than a factor of three, with Ls *UBQ* the strongest and At *UBQ10* the weakest. Three of the promoters exceeded the 35S promoter in this assay, with Ls *UBQ* significantly higher.

**Figure 7:**
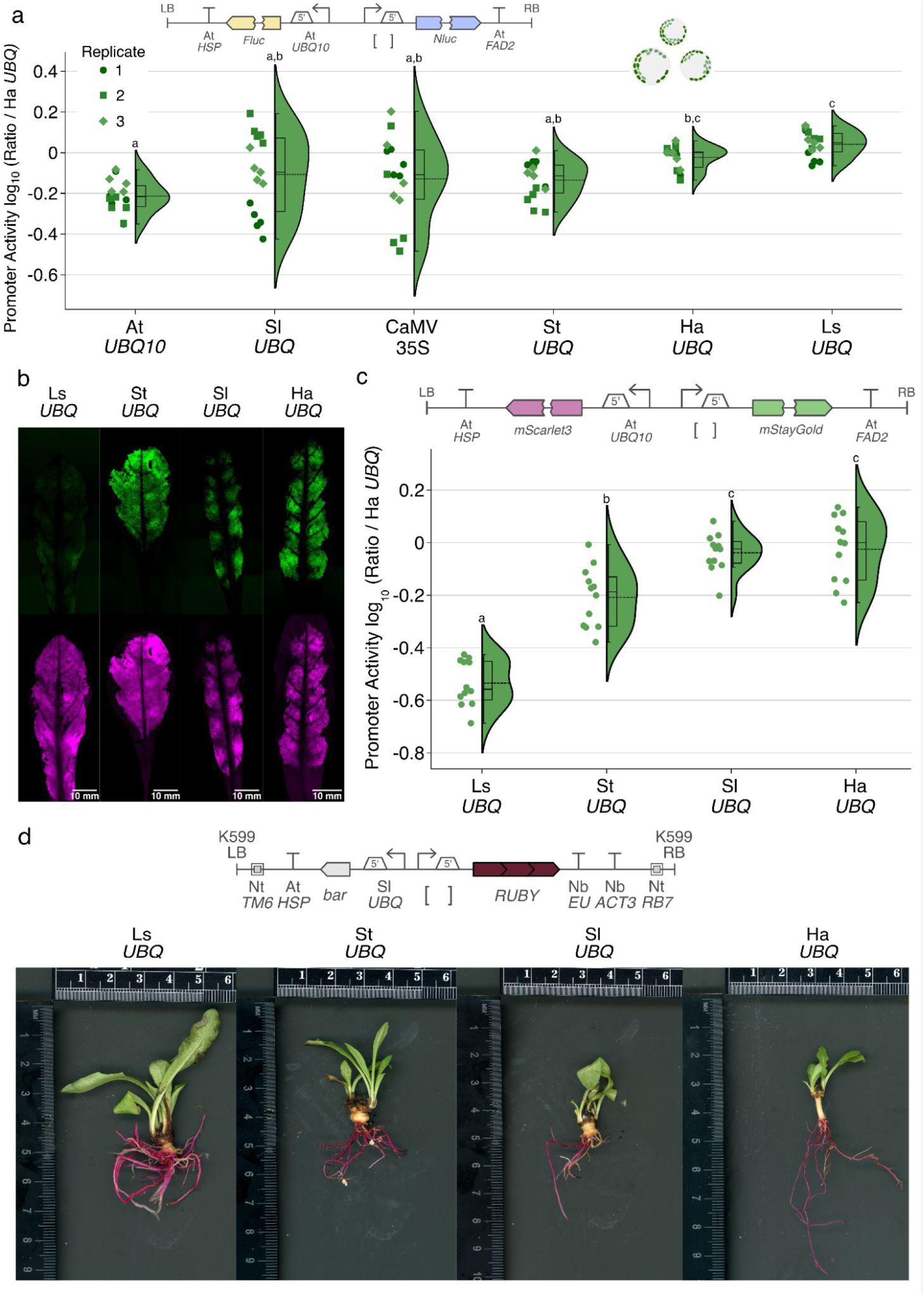
Activity of *UBQ* promoters from five species across three platforms. **(a)** Promoter activity of *UBQ* promoters from *Arabidopsis thaliana* (At), *Solanum lycopersicum* (Sl), *Solanum tuberosum* (St), *Lactuca sativa* (Ls) and *Helianthus annuus* (Ha), together with the Cauliflower mosaic virus (CaMV) 35S promoter, assayed by dual luciferase in protoplasts and given as log₁₀ (Nluc/Fluc) relative to the Ha *UBQ* promoter–5′UTR. **(b)** Infiltrated leaves co-expressing mStayGold driven by the indicated *UBQ* promoters together with a constant At *UBQ10*-driven mScarlet3 cassette as an internal reference. **(c)** Quantification of (b), given as log₁₀ (mStayGold/mScarlet3) relative to Ha *UBQ*. (d) Representative hairy roots expressing RUBY under the indicated *UBQ* promoter–5′UTR, generated by *R. rhizogenes* K599-mediated transformation, as a qualitative in planta validation of relative promoter strength. Point shape in (a) denotes one of three independent biological replicates (three separate days), each comprising 5 technical replicates (n = 5, individual transfections); data in (c) shows 12 replicates (individual leaf disks) from three biological replicates (individual plants) from a single experimental day; **(d)** shows one representative plant per construct from 2 independent transformations (on separate days) with two biological replicates each (individual plants; Figure S7). Statistical significance in (a) and (c) was assessed by Tukey’s HSD test (different letters denote p < 0.05). Raincloud plots: centre line, median; dashed line, mean; box limits, 25th/75th percentile; whiskers, 1.5× interquartile range. Scale bars in (b), 10 mm; ruler in cm in (d).

Having found that protoplast activity was not predictive of leaf activity for the endogenous parts, we next tested the same promoters by leaf infiltration. Because all of them supported strong expression, RUBY was not suitable for resolving the differences between them, and we switched to a ratiometric dual-fluorescence readout: mStayGold under the control of the UBQ promoter to be tested, together with a constant mScarlet3 cassette driven by the At *UBQ10* promoter-5′UTR as an internal reference. All four UBQ promoters gave fluorescence distributed broadly across the infiltrated area and the mScarlet3 reference signal was comparable between constructs (Figure 7b). Quantification of the mStayGold/mScarlet3 ratio ranked Ls *UBQ* as the weakest and Ha *UBQ* as the strongest of the series (Figure 7c), again a different order from the protoplast assay, and in this case an inversion of the two extremes.

Finally, the same promoters were introduced stably into the *T. kok-saghyz* genome using the hairy root system described above. All four promoters drove strong, visible betalain accumulation in the transformed roots (Figure 7d), confirming that they are active in root tissue and in a stably integrated context.

Together, these experiments define a set of heterologous UBQ promoters-5′UTR parts that support high expression across tissues and testing platforms, and that offer a well-characterised alternative to 35S as a constitutive workhorse for *T. kok-saghyz*.

To test whether the infiltration protocol and the constructs developed here are specific to *T. kok-saghyz*, we applied both, unchanged, to *Lactuca serriola*, a latex-bearing wild lettuce and a second member of the Asteraceae (Bell *et al*., 2015; Asheri *et al*., 2024). Leaves infiltrated with the RUBY construct driven by the Ha *UBQ* promoter-5′UTR developed strong betalain pigmentation that filled the infiltrated areas (Figure S8). That the method transfers directly to a related species without re-optimisation suggests that both the infiltration protocol and the construct architecture described here may be of value for functional work in other non-model Asteraceae.

## Discussion

Functional characterisation of genes involved in natural rubber biosynthesis has largely been performed in species that neither accumulate rubber nor possess the cell types in which it is produced. Genes from *T. kok-saghyz* are commonly assayed in *Arabidopsis thaliana* or *Nicotiana benthamiana*, principally because genetic transformation and expression in these hosts is rapid and reliable. Such heterologous assays can be misleading. TKS *cis*-prenyltransferases expressed in tobacco leaves were reported to localise in part to the nucleus (Xu *et al*., 2025), a distribution difficult to reconcile with polyisoprene synthesis at the rubber particle membrane and plausibly an artefact of the heterologous host. A more general limitation is that none of the established model species contains laticifers, the specialised cells in which rubber is synthesised and stored. Laticifer biology consequently remains poorly characterised, despite the economic importance of laticifer-derived metabolites, which include morphine in *Papaver somniferum* and the monoterpene indole alkaloids from which vincristine is derived in *Catharanthus roseus* (Onoyovwe *et al*., 2013; Yamamoto *et al*., 2016). This situation reflects the limited availability of routine genetic tools in laticifer-bearing species rather than a lack of experimental interest.

*T. kok-saghyz* possesses several properties favourable to its use as an experimental system, including short generation times, clonal propagation from root cuttings and a tissue culture-free transformation route (Cao, Xie, Song, Lu, *et al*., 2023). The present study was undertaken to provide the transient methods and characterised genetic parts that were still lacking. The *Agrobacterium*-mediated leaf infiltration protocol described here is, to our knowledge, the first one described for *T. kok-saghyz*, and two factors accounted for most of the improvement obtained. The first was the choice of *Agrobacterium* strain. Infiltration with GV3101 or LBA4404 gave betalain levels indistinguishable from the non-expressing control, whereas EHA105 and AGL-1 produced strong pigmentation. Both effective strains carry *vir* regions derived from the hypervirulent pTiBo542 plasmid of *A. tumefaciens* A281 (Hood *et al*., 1986; Lazo *et al*., 1991), which suggests that T-DNA transfer in TKS is limited by *vir* induction or effector delivery rather than by an intrinsic property of the host tissue.

The large effect of strain choice observed here suggests that further improvement is most likely to come from the same direction. Other strains can be compared directly with the readout and constructs described here, including the engineered *R. rhizogenes* strain AS109, which outperformed standard laboratory strains across several dicot species including *Lactuca sativa* (King et al., 2026). The second factor was the architecture of the T-DNA construct. Inclusion of a NahG–p19 cassette (Wang *et al*., 2026), which counteracts salicylate-dependent immunity and post-transcriptional gene silencing, together with the substitution of chimeric long terminators containing matrix attachment regions for single terminators, increased reporter accumulation substantially. The promoter driving the suppressor cassette also influenced the outcome, indicating that silencing suppression requires optimisation in the same manner as other components of the construct. Applied without modification, the protocol and the constructs also supported strong reporter expression in *Lactuca serriola*, which suggests that the constraints addressed here are shared within the family.

In addition to betalain, the optimised leaf infiltration protocol supported strong expression of the fluorescent proteins mStayGold and mScarlet3, which gave 1,493-fold and 392-fold signal over background. This is relevant to the problem set out above, because fluorescent reporters allow subcellular localisation and time-resolved measurement, neither of which is accessible with RUBY or GUS.

The throughput of the assay is nevertheless limited by the number of leaves that can be infiltrated and processed in parallel, and it was this limitation that led us to establish a protoplast system in addition. Isolation of TKS mesophyll protoplasts has already been described (Li *et al*., 2026), and since our own conditions gave a comparable mean viability of 94.3%, we directed the optimisation at the DNA delivery step instead. The amount of plasmid DNA had no detectable effect across the range tested, whereas protoplast density, PEG4000 concentration and the duration of the PEG incubation each influenced the readout. Because handling a large construct set exceeds the 5 min incubation time, sets are processed in successive batches, with the internal standard accommodating the variation. In this form the assay provides a quantitative platform for ranking genetic parts, and it should also extend to the guide RNAs and genome editor variants that TKS protoplasts have been shown to support (Li *et al*., 2026). Both of these assays report on leaf-derived material, whereas rubber accumulates in the root.

We therefore established a composite hairy root system, based on the cut-dip-budding protocol (Cao, Xie, Song, Lu, et al., 2023). It does not require tissue culture at any step and yields stably integrated constructs in root tissue as early as 14 days after inoculation, so that parts can be assessed in the chromatin context in which they will be used. Although composite plants were obtained reliably, root suckering did not yield stable transformants. Shoots regenerated rapidly from several hundred transformed root pieces across independent experiments, but none were transgenic (data not shown). One possible explanation is the Ri T-DNA itself. Its *rol* genes are known to alter growth and development in *T. kok-saghyz*, where they reduce or eliminate taproot formation and lower the photosynthetic rate (Lankitus et al., 2023). Transformed tissue carrying these genes may therefore regenerate shoots less readily under our conditions than the untransformed tissue in the same explant. For these reasons, we view hairy roots and composite plants as a tool for testing constructs rather than generating transgenic lines.

Having the three platforms available in a single species allowed a direct comparison of the same part between assay formats, and the rankings did not transfer between them. TKS *EIF5A*, the most active endogenous promoter–5′UTR in protoplasts, gave only weak betalain accumulation in leaves, in which TKS *RPL28* was the most active of the three parts tested. Protoplast assays therefore remain well suited to the ranking of large numbers of parts, as applied here, provided that the rankings obtained are treated as provisional and confirmed in the tissue in which a part is to be used.

The parts ranked in this way comprise 18 promoter–5′UTR elements and 18 terminators, all of plant origin. Viral and *Agrobacterium*-derived elements were excluded deliberately, since the CaMV 35S promoter is weakly and unpredictably expressed in Asteraceae and is subject to methylation-associated silencing (Darqui *et al*., 2021; Kishi-Kaboshi *et al*., 2019; Okumura *et al*., 2016), while the *nos* terminator generates unpolyadenylated transcripts that are converted by RDR6 into siRNAs (Felippes *et al*., 2020). Three of the *UBQ* promoter–5′UTR parts exceeded 35S in protoplasts, significantly so for Ls *UBQ*, which indicates that the viral element can be substituted without a loss of expression strength.

To lower the barrier of adopting these tools, we assembled a set of placeholder constructs in which a single Golden Gate reaction is sufficient to insert either a promoter-5′UTR to be characterised or a coding sequence of interest, with the remaining cassette elements, reporters and silencing-suppressor components already in place. Testing a new part therefore requires one cloning step rather than a full hierarchical assembly. In addition, the individual Level 0 parts of the core set are provided separately, so that they can be combined freely into constructs of the user’s own design. A core set of the plasmids described here is available through Addgene (see Data Availability).

Taken together, the methods and parts described here allow rubber biosynthesis genes to be studied in a plant that produces rubber. This would bring the whole workflow within a single species, and would remove the main practical reason for characterising rubber biosynthesis genes in species that neither accumulate rubber nor possess laticifers.

## Material and Methods

### Plant Growth

*Taraxacum kok-saghyz* seeds were obtained from the laboratory of Prof. Dr Dirk Prüfer (University of Münster and Fraunhofer IME, Münster, Germany) and from the USDA-ARS National Plant Germplasm System (accession KAZ08-017, W6 35172). Plants were propagated from seeds or root cuttings and grown in a 3:1 (v/v) mixture of soil (Fruhstorfer Erde LD80, HAWITA, Vechta, Germany) and vermiculite in Percival Scientific AR75L plant chambers under a 16 h photoperiod at 24 °C/22 °C (day/night), 60% relative humidity, and illumination by fluorescent tubes (OSRAM DULUX L 55W/840). Photosynthetic photon flux density at canopy height was 200 μmol m^-2^ s^-1^, measured with a LI-250A light meter and LI-190R quantum sensor (LI-COR Biosciences, Lincoln, NE, USA); the spectrum of the tubes is shown in Figure S9.

### Identification of Constitutive Genes

Published RNA-seq data covering 12 conditions across eight T. kok-saghyz tissues in three biological replicates (BioProject PRJCA000437; Lin et al., 2018) were requantified against the *T. kok-saghyz* genome (BioProject PRJCA005187) using a custom Nextflow pipeline (https://github.com/Willmund-lab/Tks). Following Zhou et al. (2023), genes were retained if they combined high expression (mean > 95th percentile) with low variability (variance < 35th percentile), yielding 257 candidates, of which 18 spanning a range of coefficients of variation were taken forward for part construction. Candidates were named after their closest homolog, identified by sequence (BLASTp) and by structure comparison against the AlphaFold Protein Structure Database (Foldseek); both assignments are listed in Table S1. Software versions, pipeline parameters and the annotation workflow are given in Methods S4.

### Design of Genetic Constructs

For each of the 18 candidate genes, the promoter–5′UTR part was defined as the 2 kb immediately upstream of the annotated start codon and the terminator as the annotated 3′UTR extended by 150 bp. All heterologous regulatory elements were obtained by gene synthesis. The coding sequences of mStayGold and mScarlet3 were codon-optimised for Zea mays to raise GC content, which has been associated with higher expression in plants (Dvir et al., 2025; Kaufman et al., 2025; Sidorenko et al., 2017), and NanoLuc and Firefly luciferase for A. thaliana. Because the T-DNA borders of the R. rhizogenes K599 Ri plasmid differ substantially in sequence from those of the A. tumefaciens plasmids in common use, a new backbone carrying the K599 borders was constructed. Codon-optimisation settings, synthesis suppliers and the full part boundaries are given in Methods S4; the origin and reference of each part are given in Table S2.

### Assembly of Genetic Constructs

All constructs were cloned by Golden Gate assembly (Engler *et al*., 2014). Level 0 parts are compatible with the Marburg Collection (Stukenberg *et al*., 2021) and adhere to the PhytoBrick standard (Patron *et al*., 2015). Level 0 parts were either PCR-amplified from *Taraxacum kok-saghyz* genomic DNA or chemically synthesised and inserted into a universal acceptor vector ([pME_Cp_UAV_sfGFP](https://www.addgene.org/235973/)) using BsmBI-v2. Level 1 reactions were performed using BsaI-HF v2, and level 2 reactions BsmBI-v2, with the corresponding NEBridge Golden Gate Assembly Kit (New England Biolabs, Ipswich, MA, USA; Cat. Nr.: E1601 and E1602). Reactions were assembled in 20 μl containing 10 fmol vector and 20 fmol of each insert, following the longest protocol recommended for each kit; 5 μl of the reaction mixture was transformed into chemically competent *Escherichia coli* NEB 5-alpha.

Plasmid sequences are available in GenBank format in Data S1; a core set is available through Addgene, comprising the strongest promoter–5′UTRs and terminators, several coding sequences, one test construct for each of the three platforms, and the Level 2 acceptors for the promoter–5′UTR and CDS positions.

### Transformation of *Agrobacterium*

*Agrobacterium tumefaciens* LBA4404, GV3101, EHA105, and AGL-1, and *Rhizobium rhizogenes* K599, were transformed by electroporation (2.5 kV, 25 µF, 400 Ω, 2 mm cuvettes), recovered for 3 h at 28 °C in LB, and plated on LB agar with the appropriate antibiotics.

### Leaf infiltration

Leaves of *T. kok-saghyz* plants 3-4 weeks old (rosette diameter ∼18 cm) were used for all leaf infiltration experiments. Unless stated otherwise, *Agrobacterium tumefaciens* AGL-1 was used; strains LBA4404, GV3101, and EHA105 were additionally tested for comparison using the New Method (Figure 2a,b). For most infiltrations, bacteria were prepared following a modified version of the protocol described by (Zhang *et al*., 2020). For direct comparison in Figure 2c,d, bacteria were alternatively prepared following the protocol of Mangano *et al*., 2014. A detailed step-by-step protocol is given in Method S1.

### *Lactuca serriola* infiltration

*Lactuca serriola* plants were grown from seed (collected locally on the Marburg campus) under the same conditions as *T. kok-saghyz* and infiltrated 3.5 weeks after germination (rosette diameter ∼12 cm). Leaves were infiltrated with *A. tumefaciens* AGL-1 carrying pTKS_L2_001 using the same procedure, bacterial density (OD₆₀₀ 0.5) and incubation as described for *T. kok-saghyz*; infiltration with AGL-1 carrying NahG–p19 alone served as the control. Betalain was extracted and quantified 7 days post-infiltration as described below, from 16 leaf discs of 4 plants.

### Protoplast Extraction and Transfection

Leaf protoplasts were isolated by enzymatic digestion and purified by differential centrifugation, then transfected with 10 μg plasmid DNA at 2 × 10^5^ protoplasts/ml using 40% PEG4000 for 5 min and incubated in the dark for 16 h before analysis (five technical replicates per construct). Protoplast density, plasmid DNA amount, PEG4000 concentration and PEG incubation time were varied systematically for optimisation (Figure 3c–f), with all other parameters held constant. Full details are given in Method S2.

### Whole-Leaf Fluorescence Imaging

Whole-leaf fluorescence images were acquired using a Leica M205 FCA fluorescence stereomicroscope (Leica Microsystems, Wetzlar, Germany) with a K8 CMOS camera and a 1×/0.02 objective. mStayGold and mScarlet3 fluorescence were detected with excitation 470 nm / emission 525 nm and excitation 560 nm / emission 630 nm filter sets, respectively. Exposure times were adjusted per sample.

### Betalain Quantification

Betalain accumulation was measured 7 days post-infiltration. One disc per infiltrated area was excised with a 6 mm cork borer, transferred individually into a 2 ml Safe-Lock tube with a 5 mm stainless steel bead and lysed in 200 μl extraction buffer (35% (v/v) ethanol, pH 5 adjusted with 0.1M HCl) in a Retsch MM 400 bead mill. After bead removal, samples were centrifuged at 20,000 g for 10 min and 100 μl of the supernatant was transferred to a transparent 96-well plate and diluted 1:2 with extraction buffer for absorbance measurement at 536 nm on a CLARIOstar Plus (BMG labtech, Ortenberg, Germany). Betalain content was calculated as described in (Pramanik *et al*., 2024): Betalain content (mg/kg fresh tissue) = (A × DF × MW × V × 1,000) / (ε × L × m) Symbols are defined in Methods S4.

### Luminescence Assays

After 16 h of incubation, the protoplast suspension was resuspended by pipetting and 10 µl was transferred to a white 384-well plate (Greiner Bio-One, Kremsmünster, Austria). Using the reagent injection module of a CLARIOstar Plus plate reader, 10 µl ONE-Glo EX Reagent was injected and incubated for 3 min with continuous double-orbital agitation at 800 rpm, after which the firefly luciferase signal was measured. 10 µl NanoDLR Stop & Glo Reagent was then injected and incubated for 10 min under the same conditions, after which the NanoLuc signal was measured. Integration time was 1 s for both measurements and full spectra were recorded.

### Confocal Fluorescence Microscopy

Confocal laser-scanning microscopy was performed on a Leica STELLARIS 8 equipped with a white light laser and a PL APO CS2 40×/1.10 water objective (Leica Microsystems, Wetzlar, Germany). Acquisition parameters were held constant within each experiment. Sample preparation, the excitation and emission settings for each fluorophore, and image deconvolution are given in Methods S4.

### Calculation of Relative Reporter Activity

Relative reporter activity was calculated as the NanoLuc signal divided by the corresponding firefly signal for each sample. Ratios for promoter-5′UTR parts were normalised to the within-day median of the reference part Ha *UBQ* and those for terminator parts to the reference part At *FAD2*; normalised ratios were log_10_-transformed and plotted as activity relative to the corresponding reference. The same calculation was applied to the leaf fluorescence data in Figure 7c, with the mStayGold signal divided by the mScarlet3 signal of the same leaf disc as the internal reference, normalised to Ha *UBQ* and log_10_-transformed.

### Fluorescence Quantification

Fluorescence was quantified from excised 6 mm leaf discs on a Tecan Spark plate reader (Tecan, Männedorf, Switzerland) in bottom-reading mode, using black-walled, clear-bottom 96-well plates (Corning, Corning, NY, USA; Cat. nr. 3631). mStayGold and mScarlet3 fluorescence were measured with monochromator-based excitation/emission settings of 496/512 nm and 569/594 nm (5 nm bandwidth), respectively, at a manual gain of 135, 10 flashes per well and an integration time of 40 µs for both channels. The Z-position was fixed at 30,000 µm throughout.

### Hairy root transformation

Hairy roots were induced on soil-grown *T. kok-saghyz* plants (5-12 weeks old) by cut-dip budding (CDB) with *Rhizobium rhizogenes* K599, without sterile culture or in vitro material, following Cao, Xie, Song, Lu, *et al*., 2023. The full step-by-step procedure, including all media and buffer recipes, is given in Method S3.

### Data Analysis and Visualization

Data were handled in Python (v 3.11.9) using pandas (v 2.3.2) and NumPy (v 2.3.2), analysed statistically with SciPy (v 1.16.1) and visualised using Plotly (v 6.3.0).

### Statistical tests

Pairwise comparisons between all groups were performed for all technical replicate data points using Tukey’s honestly significant difference (HSD) test (SciPy v1.16.1, scipy.stats.tukey_hsd), which controls the family-wise error rate across all comparisons; groups sharing a letter do not differ at α = 0.05. An unpaired two-tailed Welch’s t-test was used in Figure S8b (SciPy v1.16.1, ttest_ind, equal_var=False) to test for significant betalain accumulation in *L. serriola*.

## Abbreviations

TKS: Taraxacum kok-saghyz
Dpi: days post infiltration
PTGS: Post transcriptional gene silencing
MAR: Matrix attachment region
CDB: cut-dip-budding
FDA: Fluorescein diacetate
NR: Natural rubber
5’UTR: 5’ untranslated region
SBOL: Synthetic Biology Open Language

## Author Contributions

M.B. and R.I. performed the experiments presented in Figures 2, 3, 6 and 7, and A.S. those in Figures 3 and 5. C.B. performed the transcriptomic analysis presented in Figure 4 and T.E. the confocal microscopy in Figure 3. M.B., R.I. and M.W. cloned all constructs. M.W. carried out the preliminary infiltration experiments on which the optimised protocol was based. M.B. and R.I. designed the study and wrote the manuscript. J.B. and F.W. secured funding, supervised the project and edited the manuscript. All authors read and approved the final manuscript.

## Acknowledgments

We thank the members of the iGEM Team Marburg 2024 for initial experiments in *T. kok-saghyz* and Vinca Seiler for illustrations in Figure 1. Microscopy was performed with support of the Centre for Advanced Light Microscopy (CALM) Marburg, funded by the Deutsche Forschungsgemeinschaft (DFG, German Research Foundation) under project number 446988475.

## Data Availability Statement

All plasmid sequences are provided in GenBank format in Data S1, and the parts are listed in Table S2. Sequences have been deposited in GenBank under the accession numbers QB445247 - QB445351. A core set of plasmids is available through Addgene (deposit in progress). RNA-seq data and the genome assembly are available from the National Genomics Data Center (NGDC) under BioProjects PRJCA000437 and PRJCA005187, respectively. The transcriptomic pipeline is available at https://github.com/Willmund-lab/Tks (subdirectory Transcriptomics/pipeline). All statistical comparisons underlying the figures are provided in Table S3.

