## Supporting Information for "Building the experimental foundations for rubber dandelion as a plant model system"

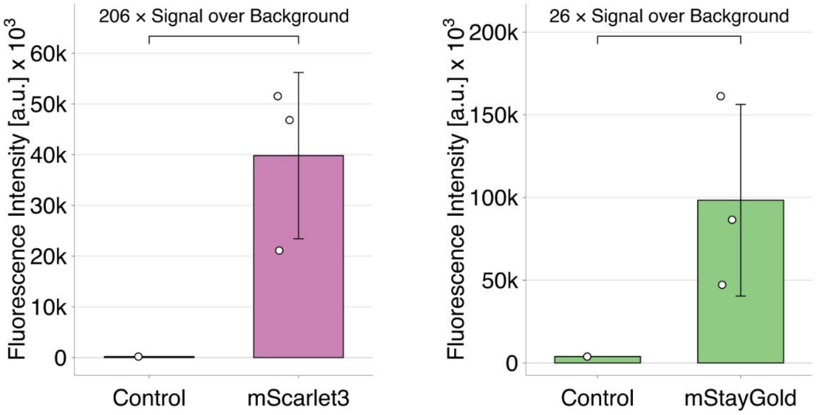


**Figure S1:** Fluorescence Intensity of mScarlet3 and mStayGold from protoplast transformed with construct pTKS_L2_004 against non transformed protoplasts.

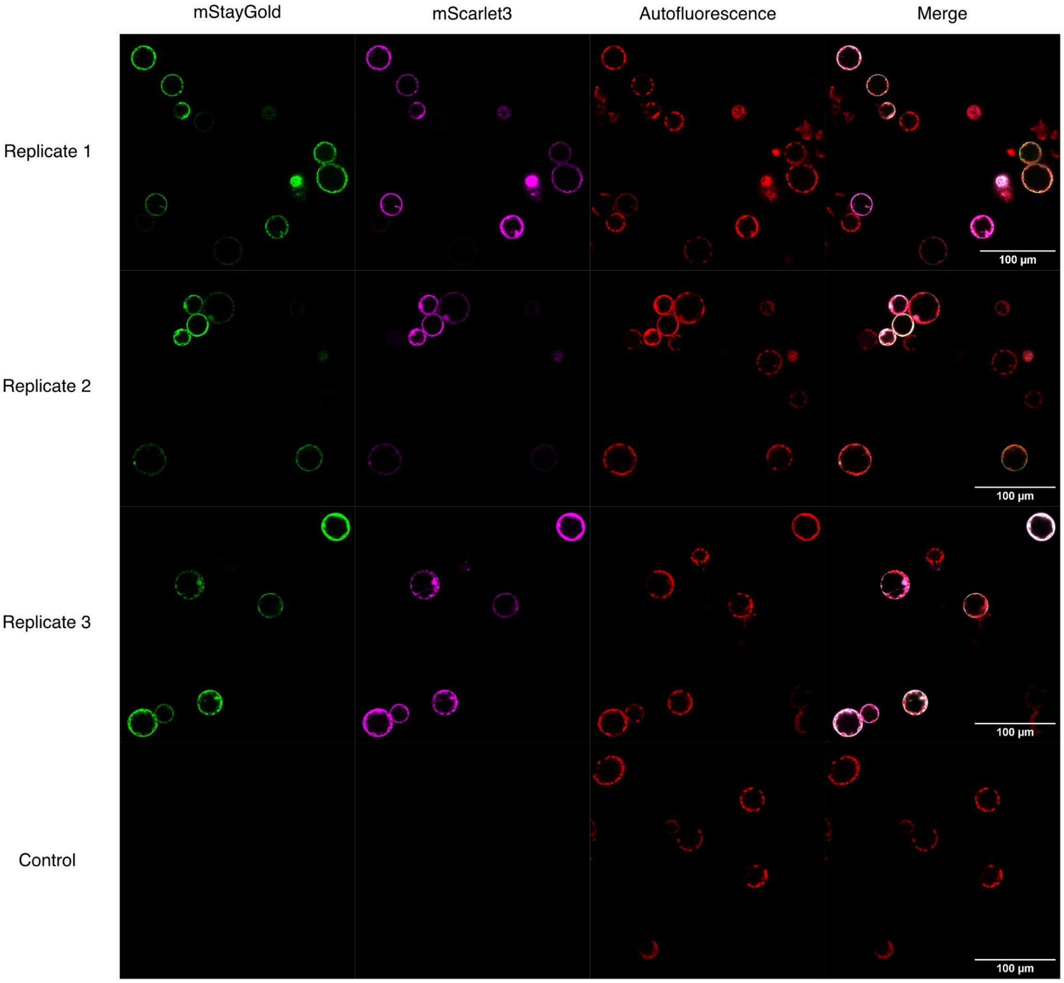

**Figure S2:** Representative confocal images underlying the transfection-efficiency count in Figure 3i. *T. kok-saghyz* mesophyll protoplasts were transfected with pTKS_L2_004 imaged after 16 h incubation. Columns show the mStayGold channel, the mScarlet3 channel, chlorophyll autofluorescence and the merge channel of all three. The first three rows are three of the nine fields counted; the bottom row shows untransfected protoplasts from the same isolation, which gave no signal in either reporter channel. The regions of interest are provided in Data S3. Excitation and emission settings are given in Methods S4. Scale bars, 100 µm.

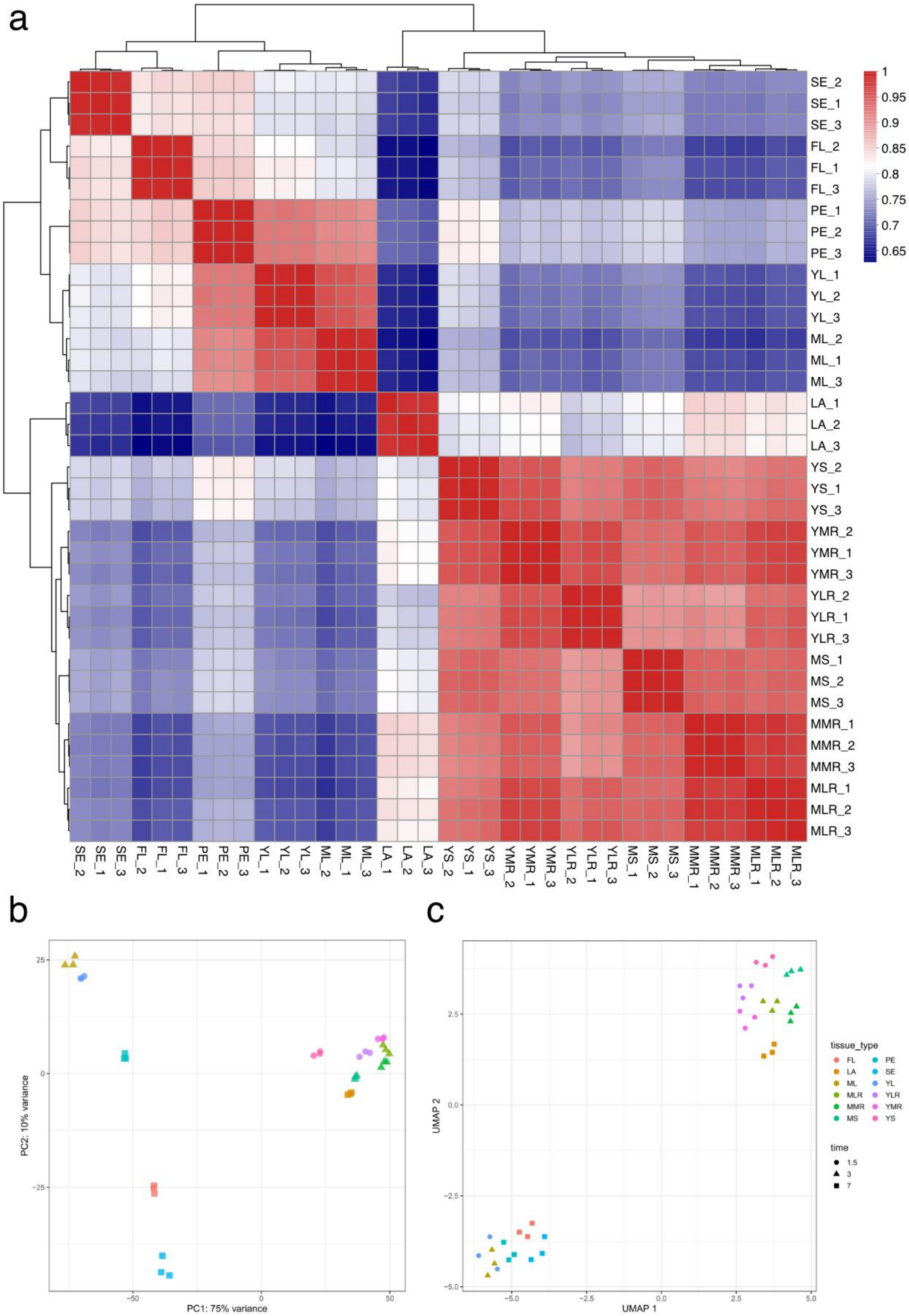

**Figure S3:** Quality control of the RNA-seq samples after transcript quantification. **(a)** Hierarchical clustering of samples. **(b)** Principal component analysis. **(c)** Uniform manifold approximation and projection. Tissue abbreviations as in Figure 4.

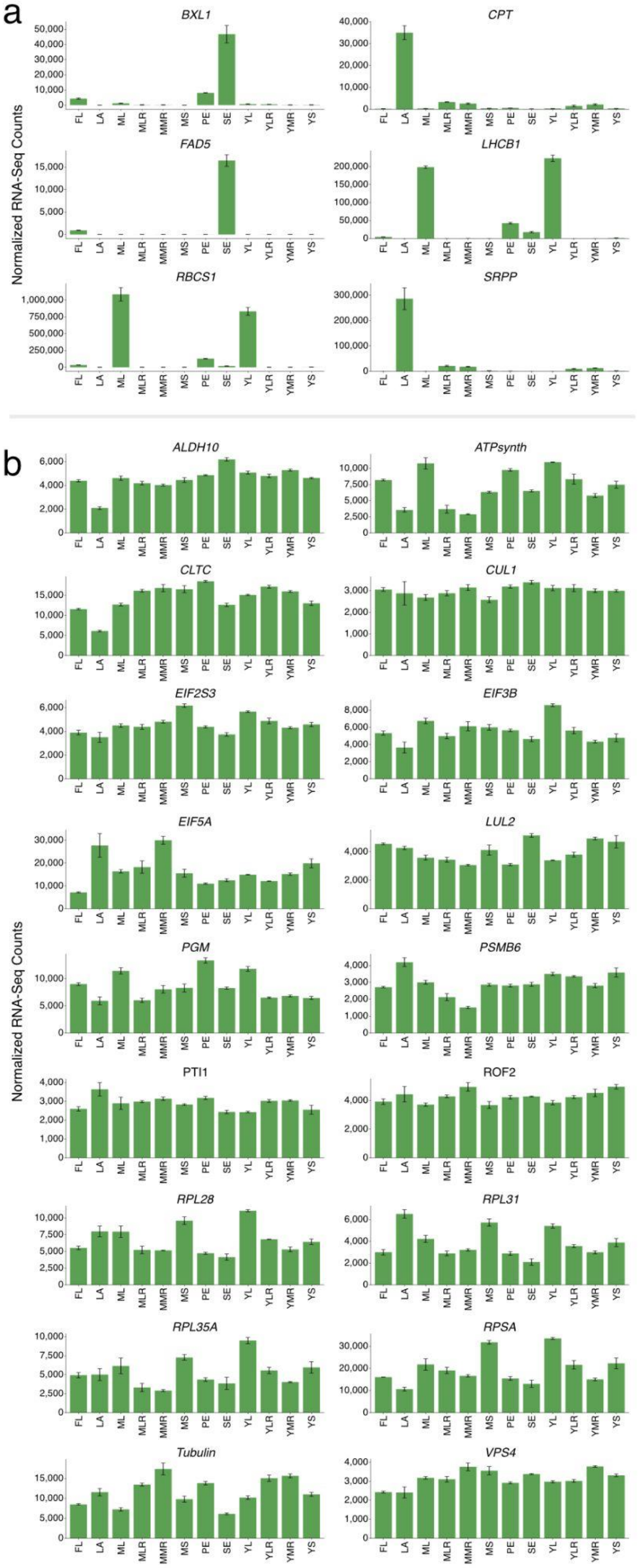

**Figure S4:** Tissue expression profiles of reference and candidate genes, shown as normalised RNA-seq counts across twelve tissues, from Lin *et al.*, 2018. **(a)** Genes whose homologues have well-characterised tissue-specific expression profiles (*BXL1*, *CPT*, *FAD5*, *LHCB1*, *RBCS1*, *SRPP*), included as a non-tested reference. **(b)** Candidate genes, which by contrast are expressed constitutively across all tissues. Bars are the mean of three biological replicates and error bars the standard deviation; counts were normalised by the DESeq2 median-of-ratios method. Tissue abbreviations as in Figure 4.

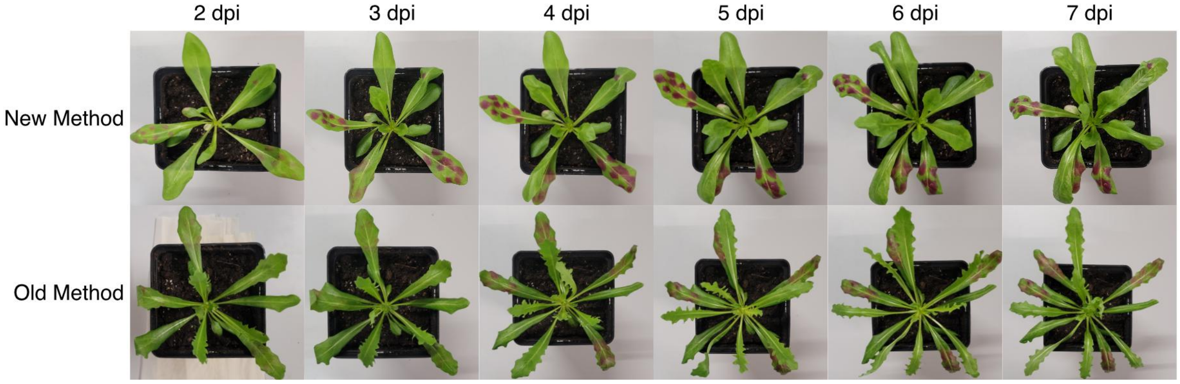


**Figure S5:** Time course of betalain accumulation after infiltration by the two methods. Representative *T. kok-saghyz* plants photographed from above 2–7 dpi after infiltration with *A. tumefaciens* AGL-1 carrying p19-RUBY by the optimised procedure (New Method; Zhang *et al.*, 2020; top row) or the previously established procedure (Old Method; Mangano *et al.*, 2014; bottom row). Betalain accumulation is visible as red-violet pigmentation of the infiltrated areas, appearing earlier and reaching a higher final level with the new method. One representative plant of twelve total is shown per method.

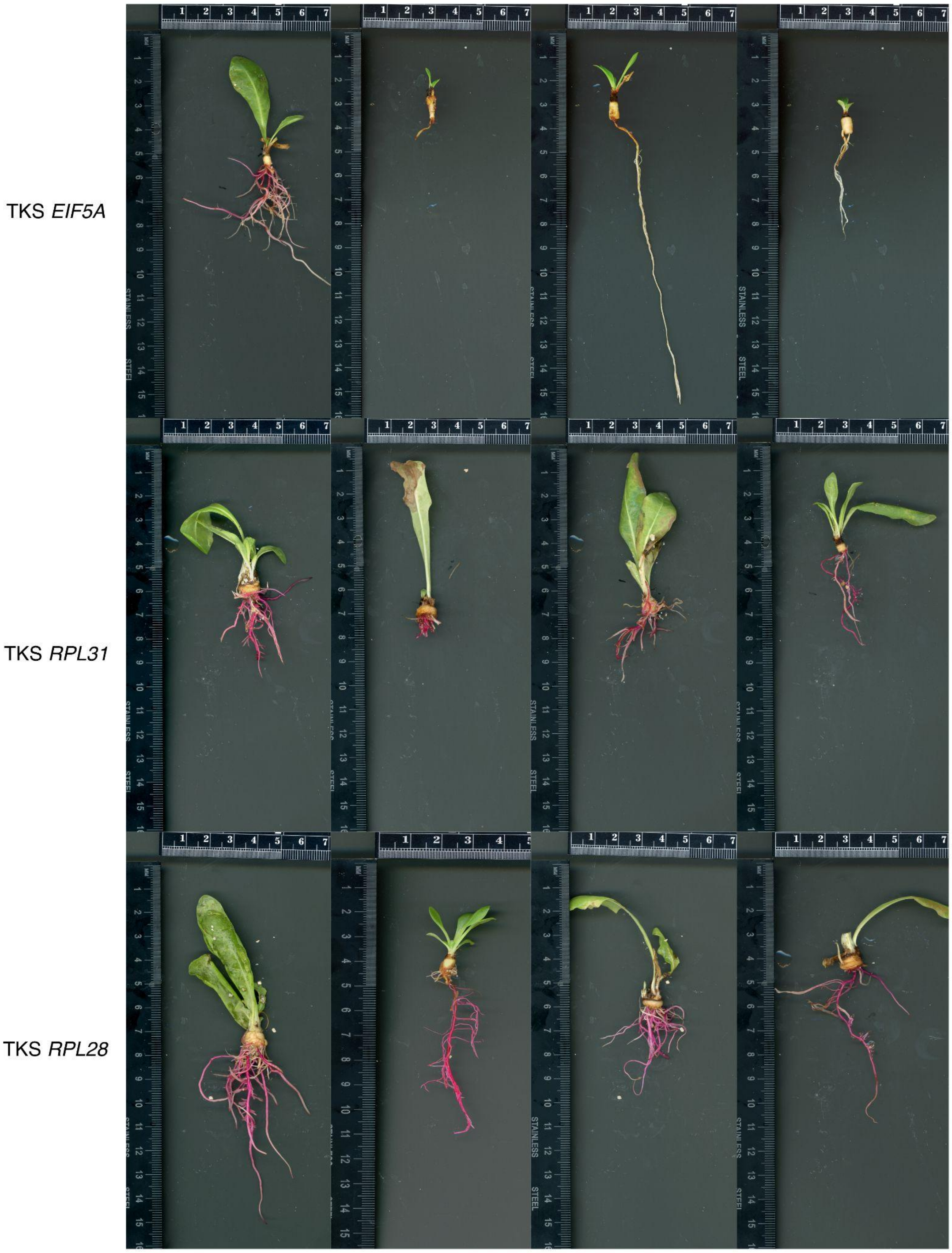


**Figure S6:** All hairy-root replicates for the endogenous promoter–5′UTR parts summarised in Figure 6c. Composite *T. kok-saghyz* plants expressing RUBY under the control of the TKS *EIF5A*, TKS *RPL31* or TKS *RPL28* promoter–5′UTR, generated by *Rhizobium rhizogenes* K599-mediated transformation and photographed 14 days after inoculation. Four plants are shown per construct, from two independent transformations performed on separate days with two plants each. Betalain accumulation is visible as red-pink pigmentation of the transformed roots. All four replicates were pigmented for TKS *RPL31* and TKS *RPL28*, whereas only one of four showed visible pigmentation for TKS *EIF5A.* Ruler in cm.

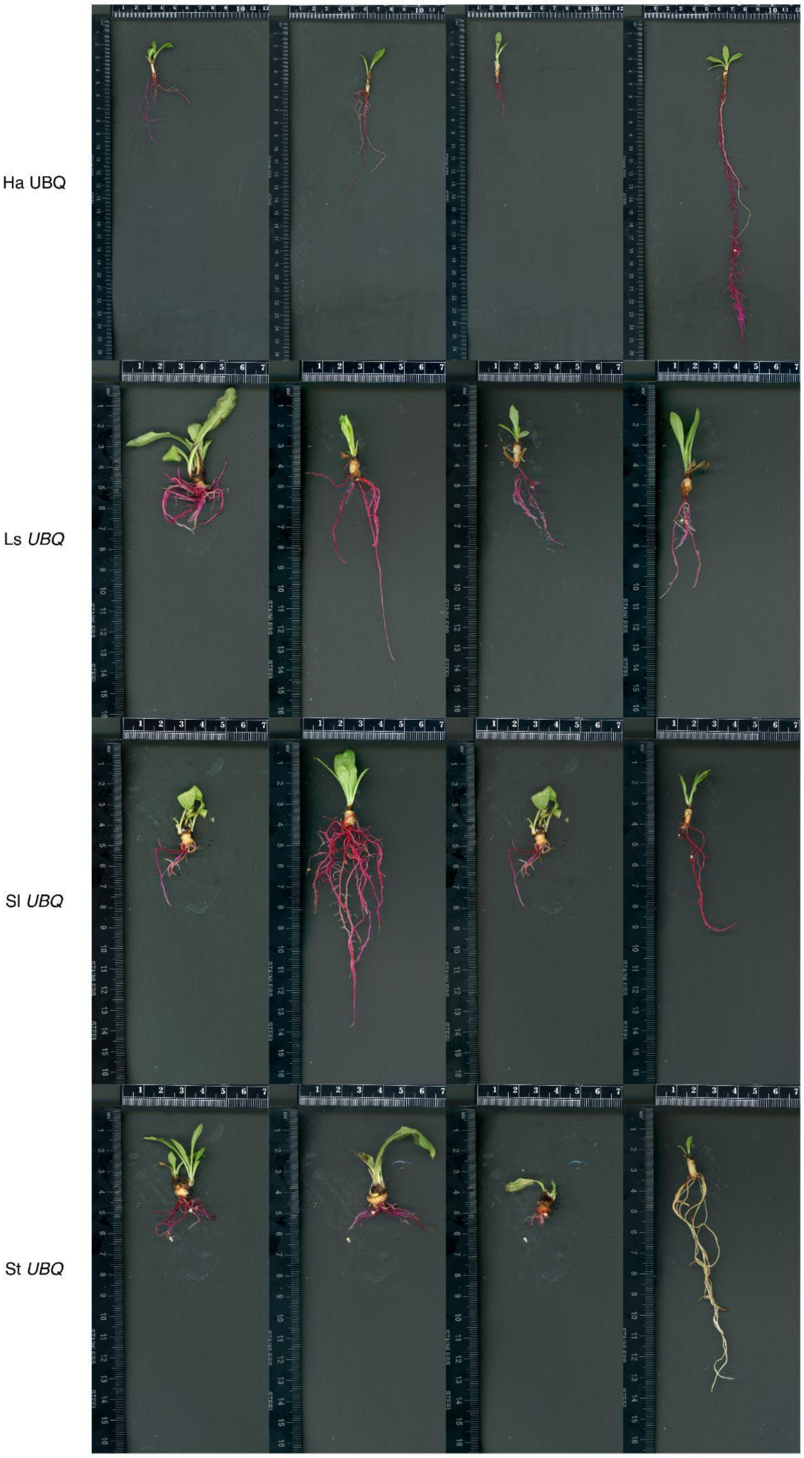


**Figure S7:** All hairy-root replicates for the *UBQ* promoter–5′UTR parts summarised in Figure 7d. Composite *T. kok-saghyz* plants expressing RUBY under the control of the Ha, Ls, Sl or St *UBQ* promoter–5′UTR, generated by *R. rhizogenes* K599-mediated transformation and photographed 14 days after inoculation. Four plants are shown per construct, from two independent transformations performed on separate days with two plants each. All replicates were pigmented except one of the four carrying the St UBQ promoter–5′UTR. Ruler in cm.

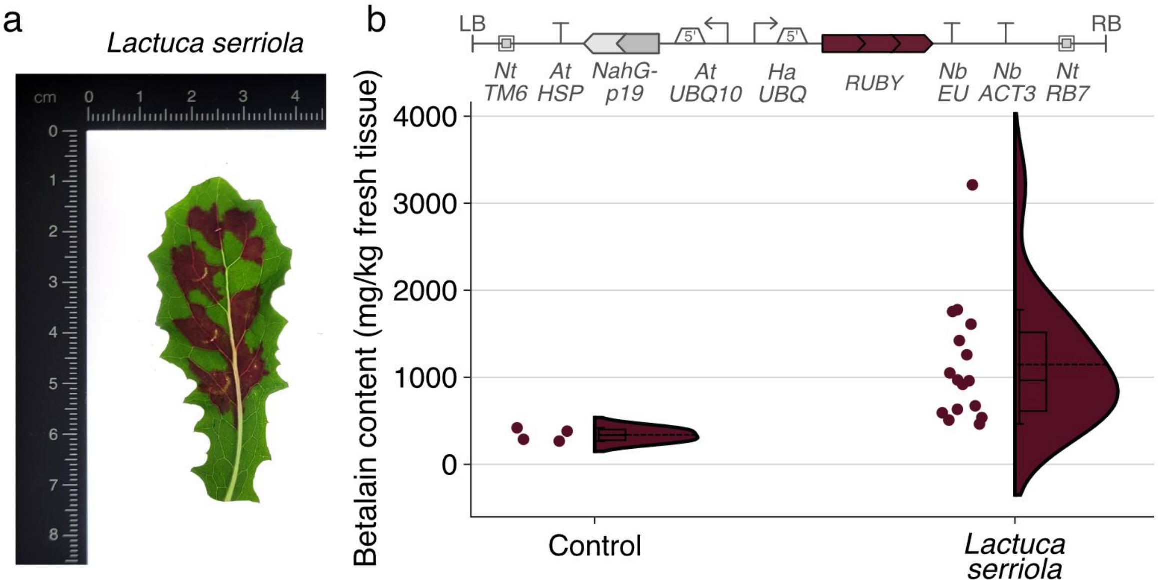


**Figure S8:** Transfer of the infiltration protocol to *Lactuca serriola*. **(a)** Representative *L. serriola* leaf 7 dpi after infiltration with *A. tumefaciens* AGL-1 carrying pTKS_L2_001, showing betalain accumulation in the infiltrated areas. (b) Betalain content of infiltrated *L. serriola* leaf tissue compared with control tissue infiltrated with NahG-p19 only (n = 4 plants, 1 control). Statistical significance was assessed by an unpaired two-tailed Welch's t-test (p-value = 0.00038). Raincloud plots: centre line, median; dashed line, mean; box limits, 25th/75th percentile; whiskers, 1.5× interquartile range. Ruler in cm in (a).

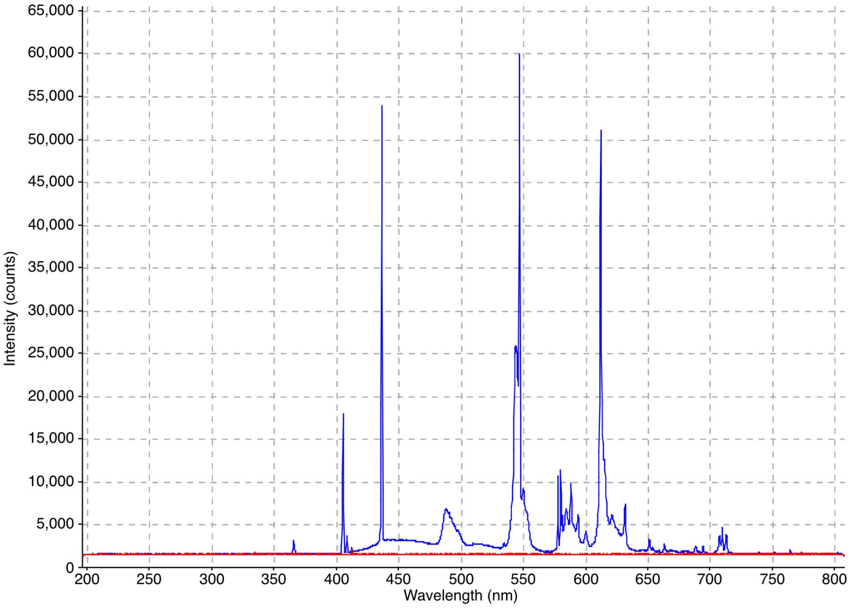


**Figure S9:** Spectral composition of the growth chamber lighting, given as photon intensity between 200 and 800 nm of the OSRAM DULUX L 55W/840 tubes used in the Percival Scientific AR75L chambers, recorded at canopy height with an OCEAN-HDX-UV-VIS spectrophotometer. Blue trace, lamp emission; red trace, dark/background reference. The y axis is uncalibrated and shows relative spectral composition only.

**Table S1**: Assignment of the closest homolog to each *T. kok-saghyz* candidate gene. Encoded proteins were compared by sequence (BLASTp) and by structure (Foldseek, searched against the AlphaFold Protein Structure Database). Prob., Foldseek match probability; Seq. Id., sequence identity (%); TM-score, structural alignment score. The gene names used throughout this work follow these assignments. Upper block, reference set of variably expressed genes; lower block, the 18 candidate stably expressed genes.

| Transcript ID | Protein ID | Gene Name | Gene Description | Target Fold | Target Organism | Prob. | Seq. Id. | E-Value | TM-Score |
|---|---|---|---|---|---|---|---|---|---|
| TkA01G118850 | GWHPBCHF004279 | BXL1 | Beta-D-xylosidase 1 | AF-Q9FGY1-F1-model_v6 | *Arabidopsis thaliana* | 1.00 | 67.5 | 0.00e+0 | 0.9418 |
| TkA02G466190 | GWHPBCHF016040 | CPT | Rubber cis-polyprenyltransferase | AF-Q8W3U4-F1-model_v6 | *Hevea brasiliensis* | 1.00 | 53.3 | 5.32e-35 | 0.94105 |
| TkA08G413530 | GWHPBCHF056249 | FAD5 | Palmitoyl-monogalactosyldiacylglycerol delta-7 desaturase | AF-Q949X0-F1-model_v6 | *Arabidopsis thaliana* | 1.00 | 52.5 | 5.82e-25 | 0.92228 |
| TkA03G557210 | GWHPBCHF025779 | LHCB1 | Chlorophyll a-b binding protein 1 | AF-P04778-F1-model_v6 | *Arabidopsis thaliana* | 1.00 | 91.7 | 1.78e-30 | 0.98686 |
| TkA02G476710 | GWHPBCHF016292 | RBCS1 | Ribulose bisphosphate carboxylase small subunit 1B | AF-P10796-F1-model_v6 | *Arabidopsis thaliana* | 1.00 | 72.4 | 9.66e-27 | 0.75189 |
| TkA04G477020 | GWHPBCHF033097 | SRPP | Small rubber particle protein | AF-A0A9R1WVM1-F1-model_v6 | *Lactuca sativa* | 1.00 | 55.5 | 1.17e-11 | 0.50064 |
| TkA03G450310 | GWHPBCHF023807 | ALDH10 | Aminoaldehyde dehydrogenase ALDH10A8 | AF-Q9S795-F1-model_v6 | *Arabidopsis thaliana* | 1.00 | 78.8 | 7.89e-101 | 0.997 |
| TkA05G069290 | GWHPBCHF034886 | ATPsyn | ATP synthase | AF-Q96250- | *Arabidopsis* | 1.00 | 79.8 | 2.55e-44 | 0.88759 |

| | | | | | | | | | |
|---|---|---|---|---|---|---|---|---|---|
| | | | subunit gamma | F1-model_v6 | *thaliana* | | | | |
| TkA04G169950 | GWHPBCHF030042 | CLTC | Clathrin heavy chain 1 | AF-Q0WNJ6-F1-model_v6 | *Arabidopsis thaliana* | 1.00 | 92.4 | 0.00e+0 | 0.34642 |
| TkA07G241230 | GWHPBCHF046886 | CUL1 | Cullin-1 | AF-Q94AH6-F1-model_v6 | *Arabidopsis thaliana* | 1.00 | 83.2 | 4.31e-53 | 0.96394 |
| TkA08G257550 | GWHPBCHF055163 | EIF2S3 | Eukaryotic translation initiation factor 2 subunit 3 | AF-O64490-F1-model_v6 | *Arabidopsis thaliana* | 1.00 | 88.8 | 1.21e-93 | 0.99173 |
| TkA07G018630 | GWHPBCHF044354 | EIF3B | Eukaryotic translation initiation factor 3 subunit B | AF-Q9C5Z1-F1-model_v6 | *Arabidopsis thaliana* | 1.00 | 75.1 | 0.00e+0 | 0.89022 |
| TkA03G346980 | GWHPBCHF022270 | EIF5A | Eukaryotic translation initiation factor 5A | AF-C6ZHS3-F1-model_v6 | *Glycine max* | 1.00 | 90.5 | 1.37e-25 | 0.95999 |
| TkA02G546200 | GWHPBCHF017793 | LUL2 | E3 ubiquitin-protein ligase LUL2 | AF-Q9LFH6-F1-model_v6 | *Arabidopsis thaliana* | 1.00 | 58.9 | 7.10e-38 | 0.82297 |
| TkA03G585180 | GWHPBCHF026326 | PGM | Phosphoglucomutase | AF-Q9SGC1-F1-model_v6 | *Arabidopsis thaliana* | 1.00 | 79.7 | 5.74e-32 | 0.98425 |
| TkA07G266290 | GWHPBCHF047126 | PSMB6 | Proteasome subunit beta type-6 | AF-Q8LD27-F1-model_v6 | *Arabidopsis thaliana* | 1.00 | 87.5 | 5.47e-42 | 0.90415 |
| TkA01G185860 | GWHPBCHF005016 | PTI1 | PTI1-like tyrosine-protein kinase 2 | AF-O49339-F1-model_v6 | *Arabidopsis thaliana* | 1.00 | 77.1 | 2.11e-51 | 0.84736 |
| TkA04G026380 | GWHPBCHF027507 | ROF2 | Peptidyl-prolyl cis-trans isomerase | AF-Q9FJL3-F1-model_v6 | *Arabidopsis thaliana* | 1.00 | 72.3 | 4.41e-85 | 0.812 |

| | | | | | | | | | |
|---|---|---|---|---|---|---|---|---|---|
| | | | FKBP65 | | | | | | |
| TkA01G480700 | GWHPBCHF007563 | RPL28 | Large ribosomal subunit protein eL28y | AF-Q9M0E2-F1-model_v6 | *Arabidopsis thaliana* | 1.00 | 74.1 | 3.93e-20 | 0.96352 |
| TkA07G104050 | GWHPBCHF045778 | RPL31 | Large ribosomal subunit protein eL31z | AF-Q9SLL7-F1-model_v6 | *Arabidopsis thaliana* | 1.00 | 83.1 | 7.45e-22 | 0.96739 |
| TkA02G572320 | GWHPBCHF018321 | RPL35A | Large ribosomal subunit protein eL33y | AF-Q9C912-F1-model_v6 | *Arabidopsis thaliana* | 1.00 | 90.1 | 7.39e-20 | 0.9802 |
| TkA08G163170 | GWHPBCHF053489 | RPSA | Small ribosomal subunit protein uS2z | AF-Q08682-F1-model_v6 | *Arabidopsis thaliana* | 1.00 | 70.4 | 4.99e-34 | 0.84793 |
| TkA01G180680 | GWHPBCHF004975 | TUB | Tubulin alpha-5 chain | AF-B9DHQ0-F1-model_v6 | *Arabidopsis thaliana* | 1.00 | 96.6 | 3.16e-85 | 0.9821 |
| TkA08G215380 | GWHPBCHF054496 | VPS4 | Vacuolar sorting protein 4b | AF-Q9ZNT0-F1-model_v6 | *Arabidopsis thaliana* | 1.00 | 89 | 2.46e-71 | 0.7826 |

**Table S2:** List of level 0 MoClo parts used in this study. Regions of interest were coloured in the following way; blue: lvl1 overhang, green: Type II2 restriction enzyme recognition site, purple: lvl2 overhang, orange: 5'UTR, yellow: intron, magenta: exon; neon green: P2A; red: 3'UTR; pink: Matrix attachment region (MAR). Full plasmid sequences are found in Data S1.

| MoClo part | Part Type | Description/Source | Sequence |
| --- | --- | --- | --- |
| pME_G_0_1_006<br>5C1SR | 5'Connector | Used in lvl1 cloning; allows for lvl2 assembly | AACACGTCTCGAACAGGAG |
| pME_G_0_1_007<br>5C2LF | 5'Connector | Includes insulator (hairpin) sequence; Used in lvl1 cloning; allows for lvl2 assembly | AACACGTCTCGTACTGGACCAAAACGAAA<br>AAAGGCCGCTTTCGCGGCCTCTTTTCTGG<br>AATTTGGTACCGAGTCGACACCCTACCGT<br>ATCGCTGTGGCAGGCACAGGATCTAACC<br>GGTCCTGGACCGGCGTAAGTTGCTGTAC<br>AGCCAAATCTTCCGTACTAATTCTACAGGA<br>TTTGTCAACTGCAAACGAATTTCTAGTCG<br>GAACGGATCACGTGCACCGGGGTATGCC<br>GTGGTTGAATATCGGCACATGAGGGGCTC<br>GTGGGACACTTCCAGAACTGTCTGGCGT<br>GCGAAGTCTCTGCTAAATGCAAAACAGTC<br>AGGACTCGTTACAGCTCGTGTATGGGAGC<br>TCCGGGTAGGCCGATCGTCAATTGCGGC<br>TCGGTACCAAATTTTCGAAAAAAGACGCT<br>GAAAAGCGTCTTTTTTCGTTTTGGTCCGG<br>AG |
| pTKS_L0_001<br>*Arabidopsis thaliana UBQ10* | Promoter - 5'UTR | Active minimal fragment version (Grefen *et al.*, 2010) | GGAGTGGTTGTCGACGAGTCAGTAATAAA<br>CGGCGTCAAAGTGGTTGCAGCCGGCACA<br>CACGAGTCGTGTTTATCAACTCAAAGCAC<br>AAATACTTTTCCTCAACCTAAAAATAAGGC<br>AATTAGCCAAAAACAACTTTGCGTGTAAAC<br>AACGCTCAATACACGTGTCATTTTATTATTA<br>GCTATTGCTTCACCGCCTTAGCTTTCTCGT<br>GACCTAGTCGTCCTCGTCTTTTCTTCTTCT<br>TCTTCTATAAAACAATACCCAAAGAGCTCT<br>TCTTCTTCACAATTCAGATTTCAATTTCTCA<br>AAATCTTAAAAACTTTCTCTCAATTCTCTCT<br>ACCGTGATCAAGGTAAATTTCTGTGTTCCT<br>TATTCTCTCAAAATCTTCGATTTTGTTTTCG<br>TTCGATCCCAATTTCGTATATGTTCTTTGG<br>TTTAGATTCTGTTAATCTTAGATCGTAGAC<br>GATTTTCTGGGTTTGATCGTTAGATATCAT<br>CTTAATTCTCGATTAGGGTTTCATAGATATC<br>ATCCGATTTGTTCAAATAATTTGAGTTTTGT<br>CGAATAATTACTCTTCGATTTGTGATTTCTA<br>TCTAGATCTGGTGTTAGTTTCTAGTTTGTG<br>CGATCGAATTTGTCGATTAATCTGAGTTTT |

| | | | |
|---|---|---|---|
| | | | TCTGATTAACAGAATG |
| pTKS_L0_002<br>*Cauliflower Mosaic Virus 35S* | Promoter - 5'UTR | Full length *35S* promoter (Odell *et al.*, 1985) | GGAGTGAGACTTTTCAACAAAGGATAATTT<br>CGGGAAACCTCCTCGGATTCCATTGCCCA<br>GCTATCTGTCACTTCATCGAAAGGACAGT<br>AGAAAAGGAAGGTGGCTCCTACAAATGCC<br>ATCATTGCGATAAAGGAAAGGCTATCATTC<br>AAGATCTCTCTGCCGACAGTGGTCCCAAA<br>GATGGACCCCCACCCACGAGGAGCATCG<br>TGGAAAAAGAAGAGGTTCCAACCACGTCT<br>ACAAAGCAAGTGGATTGATGTGACATCTC<br>CACTGACGTAAGGGATGACGCACAATCCC<br>ACTATCCTTCGCAAGACCCTTCCTCTATAT<br>AAGGAAGTTCATTTCATTTGGAGAGGACA<br>CGCAATG |
| pTKS_L0_003<br>*Helianthus annuus UBQ* | Promoter-5'UTR | Ubiquitin promoter - 5'UTR of sunflower (Kumar *et al.*, 2022) | GGAGGAACGTTAAAGGGTCACTCAGAGG<br>TATAATTAAACATGTTGACACGGTTAACCC<br>CTGTAGCTTGTAATCTCTCACTTTCTTTCG<br>TGTTTCGCTTCTGTACGATCTATGATTTATT<br>TGTTTGAAGGTTCAAGCATTATTTAGGGTT<br>AGTATACAGTATATTTACCCTTGTTGACATT<br>TATAACCCTCGAATTTATATACTTTCAAGGT<br>TTGTCAAAATTAGTCCTTTATTTAATATTAAT<br>GCCACGTGTAAACAAATGACACGTGTTAA<br>CACATCATTGGACGCAAAAATTCGAGGTG<br>TTACAGTAACAGATCTGAACCCTTGCTTGA<br>TGCTAAGTTGTTTTCTTGTAGGTTTTATTAT<br>TTCAATTATCGCTTTATTGCTTCGTTCTAAA<br>CCTGATATGTAAGCTATGAGATTATTCTTGT<br>TTGTCATATACTTACATCCGTTTGTTATTGT<br>GATTTATTAACTGCGTTTAAGATATGCGCAT<br>AAAAAGTTCAGTCAACAATTAAAACCATAC<br>TACAGCCGCCTGCATTATTACTTTTAAGAT<br>ATGTGTGTTATTGCTTTTGCGACCGAAAAT<br>TATTATCCTGTTGGTTTAATCGGGTCAGAG<br>ATAGTCATATCGGTCGGGATCGATAAACG<br>GGTCGGCATCAACTTGGGTCGATCGGATC<br>CGGGTGTGCATGTTTGTGGTTGTAGATGT<br>TGCAGGTGGAAAGAGAGAGAAGTGTGTT<br>GAGGTGGGGTATGGCAGGATTATTTATATA<br>TTTATGAAATGACTAAAATGCCCTTGACAG<br>ACTTAACACATATGGATGAAGTTAAGTCAG<br>TTGGACCAAAATGGCAACGATGAAATATTT<br>TTAGATCCAGATGTTAAAAATAAAACCTTT<br>GAACTAAACTGTTAAAATGACCCAAACCAT<br>AGGGACTAAAATGACATTTAACTCTTAAAA<br>AAAAATTAGAAACAAGATAAGGGTCACGC<br>AATATTTTATTCCAAAATAAAAAGAAGACGC<br>CAAACCTAAAAATCAGCGACTCCATTAAAA |

| | | | |
| --- | --- | --- | --- |
| | | | ATCAAAACCCATCAACGGCTCTTATCTTAA<br>CTTTGGTGTTTGGTCACCAATACTTTATAC<br>ACGTGGCACATTCTCCACCGATTGTTATCT<br>AACCGCACCGTCACGTTAACCTTTCTTTG<br>CGTGCACCCTATGCTTTATTGTTCTATAAAT<br>TCACCCCCAATTTATCCCCTTCATTCATCA<br>ACCAATTCTCTTATCTTCTTCAATTTCTCAG<br>ATCTCTTCAATCCCTTCAAGGTATGTTCCT<br>TTCGATTTGTGTGTTTTGTTTTTGTTAATAG<br>ATCTGCTATGTATTGTTTGATCTGTTAAGTT<br>TTAGATCGATTTGTTTAGATTTAGATACGCT<br>ATATCGTTTGATCGGTTAGGATTTTGATCG<br>ATTTATTTAGGTCTGTTATATCGTGTGATCT<br>GTAAGCTTTTTGATTGATTTAGACCTAAAAT<br>TTGATCGTAGGTGACTTTTACTATGTATATA<br>TTACGTCTGATTGTTAGGTTTTCTTTTAGAT<br>CTGTGATATTGTTTGATCTGTAAGTTTTTAG<br>ATTGATCTAGATTGAAATTTTTAACGGTAG<br>GTGGTTTAATATGCACAATTTAACGTCTGA<br>TTGCTAGATTTTCGTTATAGATCTGTTATAT<br>TGTCTGATCTGTTAGGTTTTCGATCGGTAG<br>GTGGCTAAATATGTTTGTATCTGATTAGATC<br>TGATGATTAGACAAAGGATGATGTGTTTTG<br>ATCTTGAATTCCTTTCGATTTCGCGTTATTT<br>ATAGGTTTTTGTTTCAGATCGGTGATATATA<br>CAGTTTTACGTCTGATCATTAGTTTATTGTT<br>TTGGATCTGTTAGTTTATTGATCGATTAAAA<br>CCTACAGTTGATAGTAGGTGTCTTAATATG<br>TTTATAATTCTTAGTCTGAACCGATTTGATA<br>AGTACACAACGATTTTGAACGGTTAATCGT<br>CTAGTTCTTGCAGTTTTGTGGATAATGATT<br>CTGTTTTTTGTATGATATTTGATCTGATGAT<br>TACATAACGTTTTGTGGTTTTATATTATGAA<br>TTTTTAACAGAGATTCGTTAAGATTTTTCA<br>GTCCTGTTTGTTATGATTTTGTTTTTGGTT<br>GAAATTCTGTTTTATTGAGGCGTGTTTACT<br>TGTATTTAAAAAGTTATTTTGGTATTGTTAC<br>TGATCTTCTGTTCTTATGCTTTTCAACAGA<br>ATG |
| pTKS_L0_004<br>*Lactuca sativa UBQ* | Promoter - 5'UTR | Ubiquitin promoter - 5'UTR of lettuce (Kawazu *et al.*, 2019) | GGAGGAAACAAGTGTCCGAAATCCTACTT<br>CGGTTTTTCATAGACCTCTCTAAAGTGATA<br>TATTCCCGACAAAATGGTTATTTTACAAAA<br>AAAATAATCATTTTTTTTCAAATTATTCATTT<br>ATATGGGTTAGAATACTCAATTTCCCTGTG<br>TTATTTAATTTAAAATCATTTCCAATATACAA<br>ACATACTTTATTATCTGATTATTTATAATAAA<br>TTTTCATAAAGTTTCACCTAATCTTTTATTC<br>CTTATATTATAAAATTTATCCATCCAAATCAA<br>ACTTATTTTGTATAATTTAAAAGTATTTTCAA |

| | | | |
|---|---|---|---|
| | | | TATAATCATTTGGTTTGTGGTGACGTAGTA<br>AAACATATGAAATATATGATGTATAACTTATT<br>GATCAATGTTCAAATTTTGACACTACTCGG<br>TCCTGTGGCCATAAATGTTTGTCGGCATT<br>GACTCCAAAACATGAAGTATCCTCTTTAAT<br>AAATTAAAGTTTTTTTTTGTCACTTGTCACA<br>CTCTCATGCATTATACAAAATGTCATTTTGT<br>CATAATTTTGAGATATTTATTTTTCATTTGTC<br>ATTTACTTCACTTTTTATTTTTGAATATATCC<br>TTAATTTAGTTTTTATAAATTAACCATATCAT<br>AATAACTATATTAATTTTAAATTTTGAATTTC<br>AAACTTCAATCGAAACTTTAAATAAATTTAC<br>AATTGAAACGTTTGTATTTAACATTTTGTTA<br>TAATTAGACATTTGATACACGAGTCAGATA<br>ACTAAACACATAATTTTAATTTATTTTTTTCA<br>TTTTTTTTTTATAATTCTTACTTATTCCAAAT<br>TTCAAATTCAAATAAATTTGCTGTTTAATCA<br>TTCGTATTTAACATTTTATTGTAATCAACCC<br>GTATAATATACAAGTATCACAACTACTAACC<br>TCATATTTGCAGCGAAAGATTATTCGGCGT<br>GCAAAAGCAGGGCAAAAAAACCCTTGTTA<br>GAAAGTTTCTTTTCCAAAATAAAAAATTAAA<br>AAATAAAAGTATTTTCAATATCAATAACATA<br>CTCTATTCTCTAATTATTTATTACTAACTTTT<br>CAAAGAGATTAACCTAATCTTGTATTCCTTA<br>AATTATAAAATTTACAAATTATATGGATCCAA<br>AACCAAATATCCCATCGACTCAAGATTTAA<br>GTTAAAAGTTTCTTGGACGAAACACAAAG<br>AAAAGATATTATCCTAACCCAAAAGAAGAC<br>GGCAGCCTTAGAAATCACCGCCACTGATT<br>AAATATCGGAATCCAACGACTCTAATTTCA<br>GACCCTTCATCAACTTTTTATTGACACGTG<br>TCATATTTTCGTCCGTTTGTATCTAACAAC<br>CCGTAGCGTTAGCCTTCCTTTTCGTGAAG<br>AAACCTTTTCTTATCCTATAAATCCACCCC<br>CAAATCCATCGTCTTCCTTCATCCTGCAAT<br>CATCTTTATCTTCAAAGCTCTGACTTCTTC<br>AATTCTCCCAAGGTATTATCTTTTTTATTCT<br>TTTATGTTTGTTTAGTTTTTGAACAGTTTAT<br>TTTCAATCGATTAAAGGTTATTATTGTTTTT<br>GATCTGTTTGTGGCTTTTGATTTAAGATATA<br>ACCTGATGTTGTAATTAACACGATTGATAG<br>TGTCTTAATATGTTTTAATTATGGTTTCTAG<br>ATCTAATCATCGAATTTATTAACGATCTGTT<br>ATAGTTTCGTGTTTTCGATCGTTTTTCAAC<br>AAGTCAATTCCAAAATCGATGTTATTGTATA<br>AAAGCTTCGAACGACGATTTTTTGTAAATT<br>AATTCACGATCTAAGTTTTCAATTTCAGAG<br>AATAAAGTTGTTGATTTGTTTTTGAATTGTA<br>ATCTGATCTCTGTTTCAAGTACGATATGAA |

| | | | |
|---|---|---|---|
| | | | TTTGTTTGTTGATGAATTGATGATAAAACT<br>GTTTTCGTTTTCTAATAATTGTTTCGTTCTT<br>TTTTTAACAGAATG |
| pTKS_L0_005<br>*Solanum lycopersicum UBQ* | Promoter - 5'UTR | Ubiquitin promoter - 5'UTR of tomato (Kumar *et al.*, 2022) | GGAGGTCAACTACCCCAATTTAAATTTTAT<br>TTGATTAAGATATTTTTATGGACCTACTTTA<br>TAATTAAAAATATTTTCTATTTGAAAAGGAA<br>GGACAAAAATCATACAATTTTGGTCCAACT<br>ACTCCTCTCTTTTTTTTTTTGGCTTTATAAA<br>AAAGGAAAGTGATTAGTAATAAATAATTAAA<br>TAATGAAAAAAGGAGGAAATAAAATTTTCG<br>AATTAAAATGTAAAAGAGAAAAAGGAGAG<br>GGAGTAATCATTGTTTAACTTTATCTAAAGT<br>ACCCCAATTCGATTTTACATGTATATCAAAT<br>TATACAAATATTTTATTAAAATATAGATATTG<br>AATAATTTTATTATTCTTGAACATGTAAATAA<br>AAATTATCTATTATTTCAATTTTTATATAAACT<br>ATTATTTGAAATCTCAATTATGATTTTTTAAT<br>ATCACTTTCTATCCATGATAATTTCAGCTTA<br>AAAAGTTTTGTCAATAATTACATTAATTTTG<br>TTGATGAGGATGACAAGATTTCGGTCATC<br>AATTACATATACACAAATTGAAATAGTAAGC<br>AACTTGATTTTTTTTCTCATAATGATAATGA<br>CAAAGACACGAAAAGACAATTCAATATTCA<br>CATTGATTTATTTTTATATGATAATAATTACA<br>ATAATAATATTCTTATAAAGAAAGAGATCAA<br>TTTTGACTGATCCAAAAATTTATTTATTTTTA<br>CTATACCAACGTCACTAATTATATCTAATAAT<br>GTAAAACAATTCAATCTTACTTAAATATTAAT<br>TTGAAATAAACTATTTTTATAACGAAATTAC<br>TAAATTTATCCAATAACAAAAAGGTCTTAAG<br>AAGACATAAATTCTTTTTTTGTAATGCTCAA<br>ATAAATTTGAGTAAAAAAGAATGAAATTGA<br>GTGATTTTTTTTTAATCATAAGAAAATAAAT<br>AATTAATTTCAATATAATAAAACAGTAATATA<br>ATTTCATAAATGGAATTCAATACTTACCTCT<br>TAGATATAAAAAATAAATATAAAAATAAAGTG<br>TTTCTAATAAACCCGCAATTTAAATAAAATA<br>TTTAATATTTTCAATCAAATTTAAATAATTATA<br>TTAAAATATCGTAGAAAAAGAGCAATATATA<br>ATACAAGAAAGAAGATTTAAGTACAATTATC<br>AACTATTATTATACTCTAATTTTGTTATATTTA<br>ATTTCTTACGGTTAAGGTCATGTTCACGAT<br>AAACTCAAAATACGCTGTATGAGGACATAT<br>TTTAAATTTTAACCAATAATAAAACTAAGTT<br>ATTTTTAGTATATTTTTTTGTTTAACGTGAC<br>TTAATTTTTCTTTTCTAGAGGAGCGTGTAA<br>GTGTCAACCTCATTCTCCTAATTTTCCCAA<br>CCACATAAAAAAAAAATAAAGGTAGCTTTT<br>GCGTGTTGATTTGGTACACTACACGTCATT |

| | | | |
|---|---|---|---|
| | | | ATTACACGTGTTTTCGTATGATTGGTTAATC<br>CATGAGGCGGTTTCCTCTAGAGTCGGCCA<br>TACCATCTATAAAATAAAGCTTTCTGCAGC<br>TCATTTTTTCATCTTCTATCTGATTTCTATTA<br>TAATTTCTCTGAATTGCCTTCAAATTTCTCT<br>TTCAAGGTTAGAATTTTTCTCTATTTTTTGG<br>TTTTTGTTTGTTTAGATTCTGAGTTTAGTTA<br>ATCAGGTGCTGTTAAAGCCCTAAATTTTGA<br>GTTTTTTTCGGTTGTTTTGATGGAAAATAC<br>CTAACAATTGAGTTTTTTCATGTTGTTTTGT<br>CGGAGAATGCCTACAATTGGAGTTCCTTT<br>CGTTGTTTTGATGAGAAAGCCCCTAATTTG<br>AGTGTTTTTCCGTCGATTTGATTTTAAAGG<br>TTTATATTCGAGTTTTTTTCGTCGGTTTAAT<br>GAGAAGGCCTAAAATAGGAGTTTTTCTGG<br>TTGATTTGACTAAAAAAGCCATGGAATTTT<br>GTGTTTTTGATGTCGCTTTGGTTCTCAAG<br>GCCTAAGATCTGAGTTTCTCCGGTTGTTTT<br>GATGAAAAAGCCCTAAAATTGGAGTTTTTA<br>TCTTGTGTTTTAGGTTGTTTTAATCCTTATA<br>ATTTGAGTTTTTTCGTTGTTCTGATTGTTG<br>TTTTTATGAATTTTGCAGAATG |
| pTKS_L0_006<br>*Solanum tuberosum UBQ* | Promoter - 5'UTR | Ubiquitin promoter - 5'UTR of potato (Chamness *et al.*, 2023) | GGAGGATGACAAGATTTTGGTCATCAATTA<br>CATATACCCAAATTGAATAGTAAGCAACTTA<br>ATGTTTTTCATAATGATAATGACAGACACAA<br>AAAAAACCCATTTATTATTCACATTGATTGA<br>TTTTTATATGCAATATAGTAATAATAATAATAT<br>TTCTTATAAAGCAAGAGGTCAATTTTTTTTT<br>ATTATACCAACGTCACTAAATTATATTTGAT<br>AATGTAAAACAATTCAATTTTACTTAAATAT<br>CATGAAATAAACTATTTTTATAACCAAATTA<br>CTAAATTTTTCCAATAAAAAAAAGTCATTAA<br>GAACACATAAAATAAATTTGAGTAAAAAGA<br>GTGAAGTCGACTGACTTTTTTTTTTTTTAT<br>CATAAGAAAATAAATTATTAACTTTAACCTA<br>ATAAAACACTAATATAATTTCATGGAATCTA<br>ATACTTACCTCTTAGAAATAAGAAAAAGTG<br>TTTCTAATAGACCCTCAATTTACATTAAATA<br>TTTTCAATCAAATTTAAATAACAAATATCAAT<br>ATGAGGTCAATAACAATATCAAAATAATATG<br>AAAAAAGAGCAATACATAATATAAGAAAGA<br>AGATTTAAGTGCGATTATCAAGGTAGTATT<br>ATATCCTAATTTGCTAATATTTAAACTCTTAT<br>ATTTAAGGTCATGTTCATGATAAACTTGAA<br>ATGCGCTATATTAGAGCATATATTAAAATAA<br>AAAAATACCTAAAATAAAATTAAGTTATTTTT<br>AGTATATATTTTTTTACATGACCTACATTTTT<br>CTGGGTTTTTCTAAAGGAGCGTGTAAGTG<br>TCGACCTCATTCTCCTAATTTTCCCCACCA |

| | | | |
|---|---|---|---|
| | | | CATAAAAATTAAAAAGGAAAGGTAGCTTTT<br>GCGTGTTGTTTTGGTACACTACACCTCATT<br>ATTACACGTGTCCTCATATAATTGGTTAAC<br>CCTATGAGGCGGTTTCGTCTAGAGTCGGC<br>CATGCCATCTATAAAATGAAGCTTTCTGCA<br>CCTCATTTTTTTCATCTTCTATCTGATTTCT<br>ATTATAATTTCTCTCAATTGCCTTCAAATTT<br>CTCTTTAAGGTTAGAAATCTTCTCTATTTTT<br>GGTTTTTGTCTGTTTAGATTCTCGAATTAG<br>CTAATCAGGTGCTGTTATAGCCCTTAATTT<br>TGAGTTTTTTTTCGGTTGTTTTGATGGAAA<br>AGGCCTAAAATTTGAGTTTTTTTACGTTGG<br>TTTGATGGAAAAGGCCTACAATTGGAGTT<br>TTCCCCGTTGTTTTGATGAAAAAGCCCCT<br>AGTTTGAGATTTTTTTTCTGTCGATTCGAT<br>TCTAAAGGTTTAAAATTAGAGTTTTTACATT<br>TGTTTGATGAAAAAGGCCTTAAATTTGAGT<br>TTTTCCGGTTGATTTGATGAAAAAGCCCTA<br>GAATTTGTGTTTTTTCGTCGGTTTGATTCT<br>GAAGGCCTAAAATTTGAGTTTCTCCGGCT<br>GTTTTGATGAAAAAGCCCTAAATTTGAGTT<br>TCTCCGGCTGTTTTGATGAAAAAGCCCTA<br>AATTTGAGTTTTTTCCCCGTGTTTTAGATT<br>GTTTGGTTTTAATTCTCGAATCAGCTAATC<br>AGGGAGTGTGAAAAGCCCTAAAATTTGAG<br>TTTTTTTCGTTGTTCTGATTGTTGTTTTTAT<br>GAATTTGCAGAATG |
| pTKS_L0_007<br>*Arabidopsis thaliana UBQ11* | Promoter - 5'UTR | *UBQ11* promoter - 5'UTR (Kocaoglan et al., 2024) | GGAGCAACCTCACTTGTGAACCTTACACA<br>AAGGGTTGTACGCAGACTATCATTAGCCA<br>AATTCCAAGCTTCTTGCCTCAATTCCGGA<br>GGTGTTTCTAGTGTTCAACATGACAAACA<br>AAACCCATCTCTTTCAGTATATGTCTCTCA<br>GTTGTGCTTAATTCAAATTTCAACTCAGAG<br>AACTTCTTGGCATACTTATCCAGATTATCTA<br>ATGATCTCATCTAATGGTAATTCAACTTTCA<br>GTATATGTCTCGCAGCAAACTATCTTTACA<br>TCAAATTTTTAACAACTCAATGCACAAAATA<br>CTTTTCCTCAACCTAAAAATAAGGCAATTA<br>GCCAAAAACAACTTTGCGTGTGAACAACG<br>CGTACACGTCCCTACACATACGTGTCAATT<br>TATAATTGGCTATTGCTTCCACGCCTTAGC<br>TTTCTCGTGACCGACCGAGTCGTCCTCGT<br>CTTTTTTGCTTCTATAAATCAAATACCCAAA<br>GAGCTCTTCTTCTTCACAATTCAGATTCCA<br>ATG |
| pTKS_L0_008<br>*Taraxacum kok-saghyz ALDH10* | Promoter - 5'UTR | This study | GGAGCGCTTGATTTTAGGCCTTGTGTATC<br>TGTGGATTATGGTGATCTTAGTATTGATCAT<br>CATATGCAAAGGCTTAAAGACAATTTTGAC |

| | | | |
|---|---|---|---|
| | | | AATCAACCAAATCATGTAAAATACAAATATA<br>TGAAAAGGATGGAGTAGATAACTGATCCAT<br>CAAAAAATTTGATCAATGAACATTCAGTTA<br>AGAAAAATACTTGTGGACGTCCAAAAGCG<br>AAGTGTGTTCAACATCAAAGTCAAGCTCC<br>TCCCAGATACAGTTGTTCAGATTTGCAGC<br>AGGAACCACCTAGGTCTAGTTCATCATTC<br>GTTGACTTGAATCATGAACCAGCTAGGCA<br>TAATTCATTCTTAATGGGCTCGTACGAGGA<br>ACCAATAAGCCAATGTTCATATCACATTGA<br>CTTGAACGACAAACCACCGGTGGAACATA<br>ATTCACTATTGAATGAAATTCCATCAATATT<br>TCATCCATACATCACGTGTATAAAAAATGTA<br>AATGGTGAAGGAAATTGTGGTTTTCGATC<br>GGTAGCCGTTTGTCTCGGGTATGATGAAG<br>AGGAGTGGCTTTTCATTCGTCATCAATTAC<br>ATGACGAGTTATTGACGTCATATGAAGACT<br>ATGCTAGAGTTTTTGTTGGATGCGAAGAA<br>GTACTTAGGTTATTGTCTTTCTTTATGACG<br>GATAGGCCAGCACCACCAGAACATTGGAT<br>GCTTATGCCTAAGACAGGTATTTTGATAGC<br>CAACAGGTTCGGTGTGATCGTCCAATTTT<br>TGACTACCGAAGGCTCTACAACTTTTTTCC<br>CTCTACAGAGAGGTCCTAAAGAGTTTCAA<br>AATCACCGTGTCCTTACATTCGCACTTGTA<br>TACACCAATCACTATGTGATGGTACAATTA<br>GAAGGTGAGTACCTGATGCCTCTCATTTC<br>GATATTATGGATACGCCATAAGGAGCCATC<br>AGCAGCTGAATGGGAAACTATGTATAAGT<br>CGCGTCTAGAATTCTATAAGCAGCTCAAAC<br>CTACTAAAAGATATTTTATGACTATAGATGA<br>TTAGTTGTTTTTTTGTCGGATTTTTGCTATG<br>TAATATTTAAAATTAAAAAATGATGAAATTTT<br>TTTCGGAATTTATTTTTCTTATAAATAATTTT<br>TTTAATGCATCAAGTTAATAAGTTTTAATGT<br>TAGAAATTATTAACTATAAATAAGAAATAAA<br>CAAAGATTATTTATATAATAATAATAATATAAC<br>AATTAATTTGTAAAGTTAGTCAAATGATTAA<br>AAGAAGAATTATAATAATCAAATCATTTAATT<br>TAAAGGTGTTAATATAATGATTAGTTAATTA<br>ATCAAATGATTAAAATAGATATAGGGTGAA<br>GTGAGAATAAATAGGGTGGAGTGTTTATAG<br>CAGCACCATTTTAAAAATAACTAAAAGGAA<br>AAGATAAAGCTCTCAACGTATAATATTTGAA<br>TCGATATAAGTAGAATTTTTGAAGTTAAAAT<br>AATAAAAATACACTGGGAATGTGATCATATA<br>TTTATGAGATAGACTTATAGAATCAAATCAA<br>ACAAATTCCCAGATAAGATTCACCGGATTC<br>AAAAATCTACACATATCGATTATCATTAATAT<br>AAACATATCCAAGCTAACTCGAGAGTTGG |

| | | | |
|---|---|---|---|
| | | | AACGCACCACACCTAAATTATTGGCCATCC<br>ACCGACCACCGTCGCTGTCGTACCGCCT<br>CCGATCACCGTGGACGAGTGGCCTCCTA<br>ACTTAAACTACCATTGACGATTACTACCGT<br>AAGCTAGTTTAAAGCTTTTAGCACCCGTAT<br>TTCGGTGTTCGAAGTTACTCGCTGCATAC<br>GCACAAATTTCGAAGTCACTCCACTGTTA<br>GTCATAAATG |
| pTKS_L0_009<br>*Taraxacum kok-saghyz CLTC* | Promoter - 5'UTR | This study | GGAGTAATTAACTGCAACACCCCGATTCT<br>CGATTCTATATTTGTCGCATTAAATCAATAT<br>TTTTCAGCTTTCACTTTATTATATCTATTATA<br>AGCGAGATAATTATATAAACGGGTTTAAAAT<br>GGGATTCAACTATTATAGTTATTTATTAGTT<br>GAAGGGGGTAAATGTCACTTTTAGAACTTA<br>TTTCGAGAGATTTCAAGTTGAGAGGGTGT<br>TATTTGTCAATTCTCCAAATTATGTTTGTTT<br>CTTTGAATTCGTTTAGTTTCTCAACAAACA<br>TAAATGAATGAACACGAAGGAAATTTGTTA<br>AACAAACAAACAAATAAAAATTCATTTTTAT<br>GTGTTCATATTCGGTTGTTTATTTGGTTAA<br>CTTAAACAAACACAAATAAACAAAATATTAA<br>TCATGTTTGTTTGGTTTGTTTACATTCCTC<br>GTTGTCAGCTATATTCCTGAGTCCAATTTG<br>ACTAAAGAAGTGGTTAGACGATAGAGAAA<br>TTGATATTCTTGAGTTTAGAATTGGAAATAA<br>AAGAAATAAAGATTAGGGATAATCTTCTCT<br>CCTAATTTCTTTCCAATTTGGAAAGAAAAT<br>AATTAGCTATCAATGTCTTGCGCCTTGTTC<br>TTAATTTTAAATAAAATGAAAGAGAAGGGA<br>ATGGAAATAGCACATTGGAGGGAAAATAA<br>CGGTAAATAATTATGTTCTTGAGTTAGAGG<br>GGTGTGAAAGAGAGTGAATTAATGCTTGA<br>GTTTGAAAGGTGGTAGAATAGAATCGACA<br>CCCCATCCCCTCATTCGTTAAAGATTGAGT<br>AGGCATTAAACATTACTCAAACTTGAGACA<br>AGAATGAAACACTACCATGATAAAACATTA<br>AACATAAATCAAATATCACAATTAATCAAGT<br>ATCAAATACAAAAGTACAAAACTCAAATTTA<br>ACCATCACAACAGAAGAAAGATCTTGCCT<br>GAAGCTCAAGAAACTTGATGAAGGTGAAT<br>GTGAATAATCAAAGACAAAATTATTTAATCC<br>CCTACCGCTCATAATCCACCAAATACTAGC<br>CACATGAAATTGTGATCCTTTATGATTCCC<br>TTTCCTTTTAATTTCACATTTTTCCATCCCT<br>AAAAAACTAAATAATACATTTCCTTTTAATTT<br>CTCATACCTTTCCTTCCATTATTCATTGTTA<br>AATGAATTAAATTCATTGTTAAATGAATTAA<br>AGAAATGGTGTAAGAAGTTGATTGAATGTT<br>TTTTCTTCTTTTCAACTCCGAAACACATAA |

| | | | |
|---|---|---|---|
| | | | GATGTTAGTATCTTTTTCATTTCTTTTCCAA<br>CTTTAGAACACAAAAGTACAAAATTTCCCC<br>TTCCCTTCCTTTTTTCTCTTTCATGAACTAA<br>AACTTAGGAGGAACACAAAATTTGCATCTA<br>CTTTTTCCTATCTTACTAATTTCAACCATAG<br>AAAGAAGTTTTGGGGTCTTTGTGTAAATGT<br>AGCATAGTACAAGGTTGTTTGTTTAATTTT<br>CTGTGAAGAAAAAGAGAAGAAAAAACCGA<br>AATGCATTTCCATTTCTCCATCGAAGGCAT<br>CTTCACTGTCGCGGTGTATTTCTGCAAGT<br>GCTTGCCTTCAAGAATTCCCACTATACATA<br>CTCCCAACTCTGCTCCCTACCCCCTCTTT<br>CCTTCTCTCTCTAGATCTTTCACTCCGGG<br>AGATCATCTAGAGTTCTTGTTATACGGTGG<br>GCCGAAAATTCTAATCCGTTGGCTAGTCA<br>ATCAAATCAAATCTCTAATAGATCATAACCG<br>CATCTGATCCGTCGTCGTTTTGATCTATTC<br>CGCCGTCACAATG |
| pTKS_L0_010<br>*Taraxacum*<br>*kok-saghyz CUL1* | Promoter -<br>5'UTR | This study | GGAGTTTTGTAGTCACCACTCACCACTGT<br>TTAAGACTTGTTTATTATTTCATATTGTTAAT<br>GTAGGTATTTATATACATTGTATAGTATAGG<br>GTCCTATGTGTAAATATTGCGTAACATTGTT<br>ATTTAAGCTTATGGACTACAATGCAAACCC<br>TAAGGGGTTCACTTTCCACAAACATGGTAT<br>CAAGCTACAATGTATGACTGAAACACTAAA<br>CCGTCGATTTTTTTCTTCCTCTTGGTCCAC<br>GACTTAGGCATCTGTGCACAAAAGGAATT<br>GATCTCCTCCATACACTCGCCTCCTACTGT<br>TGCCGTGTCTTACATCACTTCCAGCCGCT<br>ACCTTTTCAATCAACGATCCCTCCACACTC<br>CGCTGTCTCCATCTCGCAATACTACACGT<br>GGTTTAGTACGGTATTCTGACTACAATCTT<br>CTACTCGCGGTTAGTTTGTTGCTTCTTATT<br>ACGCGTTTTGTTTCATTTGTTTATTTGATTT<br>TCTGGATTCATGACTACTCCCACATCATCA<br>AACTCTATATCCGCCCCTAGTGCCCAACA<br>AGTTAGTTTATGCCGTTGCCAATGTCTCAA<br>TTTAGTTTTAAATTTACATCGGATGACTCTA<br>AATACAAGTTATGGTGTTGTATATTTCAGAA<br>TATTTGTAAGGGTGCTAAGGTCTTATACGA<br>TATGAATGACAAGTCGAAACCTACCGGGG<br>ATAATGATGAGAATTGGGAGTCTATTGACT<br>CGTGTGTGTGAAATCATCAATTCAGTCATA<br>TTTAATTTGATTTTTTAAAATTAATTAATATTT<br>AAAAATTTATGTTAATTTTATTTTTTGTTTTA<br>ATAGCGTAGTAGCTCGTGTTATAACAGTGA<br>GTTATTATAATATCGAAGTCCGATGACTTC<br>CTAATTTAAAGTTCTGTGGAAAGACATCAC<br>GAAAGTAAATTCTGTGGAAGATATGAACGA |

| | | | |
|---|---|---|---|
| | | | AAAGGGAAGAAGGGAATAAATTTACAGCC<br>AAAACTAGAGAGAGAAAGAGAAGACCCAA<br>AATACCCAATATCTAGCCCCCATCTCTCTT<br>TCTCTCACTCCTACTCTGCTCCTCGATTCC<br>GAGGGATCCTCATTCCTCAGGTCAGCCAA<br>TTGCTTTTCAAATCTCAATCTGTATGTGTTT<br>GATTTGGGAATTATATGCGCCAGCATCACG<br>CAACATCTTATTTAATTGGTTGTGATCAGA<br>CTTCCCAGATCGCATTTTCTTAAAACCCCC<br>TTTTAAAATTACCTACGACATCGATTGCGA<br>CCACTTCTGTATTTAAATCTTTGTCGTGTT<br>GTTGATGAGATATTTGAAGTCACAATTTTT<br>GGGGATTTTGAGCTGGAGTTGTGGTTAGG<br>TTATGTTTGTGCTTGGATTTGTTTTTTCTAG<br>TTTTTTAGGGTTTATGCGAGGTTCTCCACC<br>ATGGATTGGGGTTCATTATTCTCTATTAGG<br>TTATTAGTTGACCGTTTGTAGGAATGGTAA<br>TGTAGGCTGTTTAATTTGGTAATGCAATTT<br>TGAGTAATTCTTTGTGTACAGTGGTCTTTT<br>GATAACTTGTGTACAGTGGTCTTTGACAA<br>GCTTGTTTAGCCAATTCTCTTATATAATAGA<br>GGTTTTTTCTATCGATTTTGGTCCAAAACA<br>TTCATATTAATGTTAAAACCAAGAACTCTTT<br>AGATAATCTTATGTGTACAAGAATTTCAATG<br>TTGGTTTAATAAACTTAACATGCTCTCAATT<br>TGGATCATTTGTTTCCTGCACACATAATTT<br>AACAAAGTCATTTTATTAGCTTTGCTCTTC<br>AGTCTTCACTAACAGTATTGATTGACTTGA<br>TTCCTGTTTCAGAGCTGTAATCTGGTCCG<br>ACATTGTAATCAAAATG |
| pTKS_L0_011<br>*Taraxacum kok-saghyz EIF2S3* | Promoter - 5'UTR | This study | GGAGATCGGAGTATACGGTACCTCTTAGT<br>CTCTTACTAATTTTAAGTGTATAATATAAAAA<br>TAATTAAATTGAAAAATTGTATTTCCGGATA<br>TCGGATATCCGAAATATCCGAAACTTTTAA<br>AAACTACTATACGAATCCGAATCCGAAAAA<br>TCGGATATCCGGTATTTCGGATATCCGAAA<br>TTTCGGATATCCGATTTTTCGGATTATTCG<br>GATACGGATTTTCGGATCGGAATTTCGGAT<br>TCGGATTTTCGGATTTTCGGATCGGAATTT<br>CGCTTCCTCCATTTCCTTATTTGTTAAAAAT<br>TTCAGCGTCACGAACCCGTTCATCTTTCT<br>CTTTGTCTTTAAACTCTCATCCCTTTGAAC<br>CCACTCCTTTCTAAACCCGCACCGATACTA<br>TTCACAATAACAAAACAATTGTTCATGTTT<br>GTTGGAACAATTTTTATCTGATTTCTTATGA<br>AAATATTATATTTTAATAAATTTCTACCAATT<br>TATATGAAAAACTGTTGTCATGAAAGCTGG<br>TCGTATAGAATAAAGGAGCTTACAGATATT<br>TAAAGCACTCCACATAATTCGTAAGCATTC |

| | | | |
|---|---|---|---|
| | | | TGCAAAAGGCCACACCACCCCTTTCCGG<br>AAATGTTTATTAGAAATTCCTCCTAACCAC<br>CCTCCGCGGTTTTTGTTCTTCAGAAGATA<br>CTTTTGCGGAACCGTCCTGTGCGAGCTCT<br>TTGGTTACTTTCTACGGAAGGTTGGATACT<br>TTGTAGAGGCAACCTGCAGGATTTTTGGT<br>TATTTCCGTAAATTATTATTTTTTTGTTATTT<br>AATGGAAATAGGTTTTGAAAGTAGTATATTT<br>ATTCTTTTTTTTCGTTATTCAATTTTGTCTA<br>GTATACTACCTCCGTCCCAAAATAATTGTC<br>CAATTTTGACTTTTTCAAGTCTTACTTTGTT<br>AACTTTGACCGTAAGTAATTTGATTTGTGT<br>TATATAATTCTTGATGAAATTTACATTAATGA<br>AAAATACATTTAAAACACAATCTATTGATAT<br>ATTTTGTATCAAATATAATATAACACAAACA<br>AAAATATTTATGGTCAAAGTTAAAAAAGTAA<br>GACTTTAAAAAATCAAAACACGATAATTATT<br>GGGTTAATGACTTAGAAGGGTAATATACTT<br>TTATTTTTGTTCACGTTTAGTCACTGAACT<br>TATTTTCGTGCTTGATTTACCATTAAACTTT<br>ATAAAACCATTTACATTTTACCCCTCAAAC<br>CGCTCACAGGGGTAAAATTTAAACGGTTT<br>CATAAAGTTTAATGGTAAATCAAACACAAA<br>AATAAGTTCAGTGACTAAATATGAACAAAA<br>ATAAAAGTATGTTACCCTTCCAAGTCATTAA<br>CCCATAATTATTTTGGTTAAAGAAAGTATGT<br>TGCTATTTCATTTCAATAATGAACAAATAAA<br>ACGGGGTTGCCAAGTCAGAATGTCATGTG<br>CGACGTCAATACCGCTTTTCTACTTTGCTA<br>TAGAACCCTGAAACCCTAGCTACGTTTCT<br>GCTCAATATTATCGCCTTAGCCACCCCACC<br>ACCACTACCAGTCGTTTAACGATCGGAGA<br>ATCTGTACAACGGCTCGGCAGTTCTGTGT<br>TTCTTCACTCAAAAGGTTAGTTCCTGCTTC<br>AACAATTTTCGATTTCTGTAAAAGCAGATT<br>CACGATTCATTAAGTTTCCATCAAAATTGC<br>AATTGAGGTGTTTTTCCTGTGTGTGGCCG<br>CTAAGGAAAGCATCTGATTGTTCCTATTTC<br>TTGCAGGCTGGGTGTTCACTTAGGGTTTC<br>TACAATTTTGTGAGGTTGAATAGTGCAAAG<br>CTCTTGAAGAACTGTGAAAATG |
| pTKS_L0_012<br>*Taraxacum kok-saghyz EIF5A* | Promoter - 5'UTR | This study | GGAGGATGCAACTACTTTTAGATATTTAAT<br>CAGTCTGGCTGTTTCTGAAAATATAGAAAT<br>GCGTCTTATGGATGTTGTTACAGCTTACTT<br>GTATGGATCACCTGACAGTGACATTCATAT<br>GAAAATCCCAGAAGGATTTAAAATGCCTG<br>AAGCATTATGTGCAAAACCCAAAGAAATGT<br>ATTCTATAAAATTACAAAGATCTTTATATGG<br>GTTAAAGCAATCGGGACGCATGTGGTACA |

| | | | |
|---|---|---|---|
| | | | ACCGTTTAAGCAATTATTTGACAAGTAAAG<br>GTTACAAAAATAATGCTATTTGTCCATGCG<br>TATTTATTAAGAAAACAACATCCGGATATGT<br>GATCATAGCTGTCTATGTTGATGATCTAAA<br>CATAATTGGAACAAATAAAGAAATTCTTGA<br>AGTAATTGACCTGTTGAAAAAAGAATTTGA<br>AATGAAAGACCTTGGAAAAACCAAGTATT<br>GTCTTGGTTTGCAGATTGAGCATATGCCTA<br>ATGGAATACTTGTACATCAATCAAATTATAC<br>TGAAAGAGTCTTGAAACGTTTCAATATGAA<br>CAATGCCAATTCTTTAAGCACTCTAATTGT<br>TGTTAGATCATTAAATATTGACAAAGATCCA<br>TATCGCCATTGCGAAGAAAATGAGGAGGT<br>TCTTGGTCCAGAAGTACCATACCTTAATAC<br>AATTGGGGCCCTTATGTATCTTACTAATTG<br>TACTAGACCTGACATTTCTTTCGCTGTAAA<br>CTTGTTGGCAATGTTCAGTTCATCACCGA<br>CAAAAAGACATTGGAACGGGATCAAACAC<br>ATATTTCGATACCTTCGAGGAACTACTGAT<br>TTAGGATTATTTTATCCTAATGATTCAAAAC<br>AAGACTTAATTGGTTATGCAGATGCAGGTT<br>ATTTGTCTGATCCTCATAAAGCAAGATCTC<br>AAACTGGATATGTTTTCATGAATGGAGGTA<br>CTGCGATTTCTTGGCGTTCTAAAAAGCAA<br>ACACTCGTTGCCACATCTTCAAATCACGC<br>TGAAGTGATAGCATTAAATGAAGCTAGTAG<br>AGAGTGTAAATGGTTGAGATCAATGATACA<br>ACTAATATGGACTTCATGTGGGCTGGATAA<br>AGATAAAGCTCCAACTTTAATCTATGAAGA<br>CAACGCAGCATGTGTCAGTCAAATGAAAG<br>AAGGATACGTCAAAAGCGACAGGACAAAA<br>CATATACCTCCAAAGTTCTTTGAATACATTC<br>GAGAACTTATAGAGACTCATCAGGTCGAG<br>ATAAAATATGTTCAATCCAGTAACAATGCA<br>GCAAATCTTTTCACAAAGGCACTTCCTACT<br>GCAATATTCAGGAAACATGTGTATGACATT<br>GGAATGAGACATGTCCACAACTTCTAATG<br>CAACAGATGTCCAAATGAGGGGGAGTCAA<br>CTATACACTGCACTCTTTTTCCCTTCGCTA<br>GAGTTTTTTCCCACTGAGTTTTCTTTAGCA<br>ATGTTTTTAATGAGGCAGTACTCCATAGTT<br>GAACTCTGATCTAAAATGATGTCATCCAAG<br>GGGGAGTGTTGTAAATAAGTGGATGCCAC<br>CATTTTTCAATCCATTGTCACATATGTCAAT<br>TAAATCATAATTATATCCACTGATATCTCTAA<br>TATAAATAGAGATGATCGATGTACAAAGATT<br>ACACAAAATTCTCAATTCAGTAAAATCACT<br>CTCTCTCATCTATCAGTTTTCAAGTTTTATA<br>AGTTACTAGTTAATATTGTTCTAATTACTTC<br>GTATTTATAACGTATAACTAATAATCTTAAAA |

| | | | |
| --- | --- | --- | --- |
| | | | GTTTGGAGTTTGGATAAAAGGAAAAGTCA<br>AATTGCGATTCGCACATTCTCGGCGTTCT<br>TTCAACGCTAATATCTATCGAGATCGACGG<br>CTCACCCATCCCTCGTCCCTACACAAACT<br>AAACCCTACATATAACAACAACCTCCGCCC<br>TTATTCACCCCCACTGCTACTCTCATCTCT<br>CGCTTCAATTGCATCTGCTCTTCGATTCGA<br>CTCTTTCTTTTTATCCAATTCAATCCGCAG<br>AAATG |
| pTKS_L0_013<br>*Taraxacum kok-saghyz LUL2* | Promoter - 5'UTR | This study | GGAGGGTGCATAATGTTGTTTTGGAGGTG<br>CTCTTTGGAAGTTTGTTATGAGTTATTTGG<br>ACTATCGTAACGCGGTGGTGTTCGGGGA<br>CAGTTCATATAGAAAAGATATGTTATTTGAT<br>AATTTTATATGGTTTTCGTTTAATTGGTATAT<br>GTCTAGAAACCGTAAAGTCGCTAGAAACT<br>GGACTGCGTGGGTGTTATATCCGCTCATG<br>AACTGATTGGTTGTGTTTGGCTGTTTGCTA<br>GCTTTTGGCTAGCTTGTGTGTTATAGAAAA<br>GCTGTTAAAAAAAAATCAAGTTGTGTTCGA<br>CACTACGACTGCTCATAAAAATATATTTTG<br>GAATATGTCCACATGCTCATAATAAAACTAT<br>TGCTTCATTGCTTGACAATTGGATGTTCCG<br>GCAGCAGAAAGTAAACGTTCCAATATCCA<br>CTTTGTTGCTATATATCAAATTATCTCATAG<br>TATGCTTGGGGATGAACAACAGTCTCATG<br>TAATTTCTGTTGGACATTGAAGGTTATGGG<br>GGAATACAATCAACCTTCCAAATTCCAATG<br>TACCTTATATATGTTGCTGCTATGGAATCGA<br>AGGGTATGGACGAGTTCAAAGAAGACAAC<br>CAATGTTCGTTTTATGAGCACATGGACAAT<br>AATATGTGTTTTTGTAACATTATCTAGGTTT<br>ATGCGAATATAAAGTTATGATATGTCGGTTT<br>TTCTATGTTAAAACAAAGGAAAGAGATGGT<br>AAACTATAAGTATTATTTATTATGAAACATAA<br>ATAGTATAGAGTTTTCTCAAAAATATATTAT<br>GGTGTTTCTTTAATTAAATTTTAGTAAATATT<br>CAGAAATTTTCTTATATTTTGGTGTCATATC<br>CGATTAAACCCTAATAGATTTTATGGAATTA<br>AGCCTAAAGTATTGCTCAGTTTATTTAAAA<br>AATACTTTATCATTTTTCAGTTGACATAGTT<br>TTCTATAACTACTAATACAAATATAGATGCAT<br>TTGATTGTTGACATCATAAGGTAATAGACA<br>TGAATTATTGAAAAATAGGGTGTCCTAAAA<br>TAATATGTGTAGACTGTTTATTTTTTTAAATT<br>CGTGTAATGAAATTATTTACAACAATAAAAT<br>AAATGTCAATAATCAATTGCCGATTGTATC<br>CTATTGTATGATCATATGTTAATAGTGAAAC<br>AATATTAACTCAAAAAAAATATATTCCGAAT<br>AAATTAACCAGTAATATATGAATTTTATTACA |

| | | | |
|---|---|---|---|
| | | | AATCTACCTATTCTAATAAAAGAACACATTC<br>AATGACACGTGTCATCACCACAATCATTTT<br>CAATTTCATTTTTCCGCCTATTTCATATAAA<br>TTGAAATTTCCTAATTTTTGAAAATATTTTT<br>CATAGGGTAACTATTAATTACTATTATCTTAT<br>TTCAAATTTCAATATATATTCTAAAATCGTTC<br>ATGTTATGTTATAGATATTTATTATTATCAAA<br>AATAAAATTATATTATTTATAAGTATTTAAATT<br>TTTTAACCCGTATATCATACGGGATTATATC<br>CTAGTAAAGAATATATAAAAACTTGATTCAA<br>TATACAAACAAAAACTGTTATAAATGACTAA<br>ATGTGTATATAGTATTTTATTGATAAATGACT<br>AAATGTGTATATAGTATTTTATTGAGAAAAC<br>TGGATAGATACAGTGAAAGACATGGTAATG<br>AGAATAATGGTATAGTTCTTGTTCCGTTTC<br>AGAGTGGAGCTTCTTTACGTGACCACCCC<br>CACCCACCTCTCGCCCCCCTTATCCCTCA<br>CACATTCACCACCTATGATTTCTTCAACAA<br>AAGGTACCACTTTCCATGATTTATATCCCC<br>AATTCCTCTTCCTATGGGGTTTCTTCATAA<br>CTTTATTTTAGGTTGTTCGATCTTGATTCAC<br>TTCTGTTGATTTAGTTTCAAAAACAGAGCC<br>CACACGTAACCTGATTTCTCAGTAGTTCCT<br>TTTTTTCTGCCCTACGATCGTTTACTCGAC<br>GTTCGTGTTTAGATTTTCGTTCAAACCCTC<br>AATTTCCCCGTGATCAAGAGATTCTAAATT<br>TGGTCTGATAATG |
| pTKS_L0_014<br>*Taraxacum kok-saghyz PGM* | Promoter - 5'UTR | This study | GGAGCAACCAACAAGAAAGATGGGAAATT<br>ATCAATATTCAATTTTCAAGGTTGTCAAAAT<br>CATATTAAGGGTAAATTGTTATAGCTTTGTT<br>ATGTAATTAACTTTATATTTATACATGTTATAT<br>GATTGATTTGTTTTTATAAAACATTTAGACC<br>TTCTTTAAAAAATCACCATAACTGACAAAC<br>TACTCTATCATTCATTATATTTGTTTGTAATG<br>CCTTTTATATTGATTTGTTAGAGTTCTAATT<br>TTTCAGATGAAATGGATTGGATTAAATGAT<br>AATGTTGGATAAATAGTTTTTGAGAAAAAT<br>CAAAATCAATTATATGAATTTGTGTAAAAAA<br>CTATGGTGTGTCATGTGTGCATGTTATGAT<br>CCGCACCAAAAACATGTGTTAAATATGATA<br>CGTCTGCTTTTAATATAATAATTACTAAAGC<br>AAATCGTTGTTATTGTTTGTGTGATTTGGC<br>ATAAATTCGTAATTTTAGTCTTAAATTTTCA<br>ATTTTGACACTAATAGTCACTAAATTTATTA<br>ATTAACTTGTTGAAATTATTTGAAAAGTACA<br>AATTTAGTGGCTATTCATATTTAATAACTATT<br>ATTTTGTGTTTGATATTTTATTAATCTTGTTG<br>AAATAATTCAAAAGTACAAATATGACAAAG<br>AATAGTGGGGTTGGTCAGTTTCTTACGAA |

| | | | |
|---|---|---|---|
| | | | CAACTGAAAATCCTAGAAATCACTTTTGAG<br>TTCTAGTGTTTATTAGACTACATTCAAGTTT<br>TTGTTTCATCTGTATTCATCAAATCTTCATG<br>AATATCCAAAAACCGTTCCAGATGCGTTGA<br>ACATATTTGCATCATTTCGACTTCAATAGTA<br>TAAAATAAAGATAGAAAAATAGAGAAAACA<br>ACAAGTTGATCAAACTCACCTGAAATATTA<br>TGTTTGGTTGGAAGAAATCAGGTAGAAAA<br>CTCATATTAGTATTTTTTTTTTTTTTGGAAAT<br>TTTCATTAAGTTCAATGGTTATATGAAGCAC<br>AAAATAAATTTAGTGAATAGATGTGTACAAA<br>AACTAAATAGCGTTTTTGTTATGCTATATCT<br>CTTTTAAATAAATATTAGGTTACACCATCAT<br>ATACAACTGCTGACACCACCGCCAAATAC<br>AACTACAACCACCACAACTACCATATACTA<br>CCTCCGTCCCATATTTATTGTCCATTTTGTT<br>CATTTCAAAGTCAATTTTGTCCAACTTTGA<br>CCGTAAATATTTTTGTGTGCGGCAAATAAT<br>ATTTTTTGAAAAATTATACCAATGAAAACAC<br>ATTTGCAACACGAATTCATTGGTATAATTTT<br>TCAAAAAAATTATTTGCCGCACACAAAAAT<br>ATTTACGGTCAAAGTTGGACAAAATTGACT<br>TTGTACTGTAGCATTGTGGACAATAAATAT<br>GGGACGGAGGGAGTACAATTCACTGTCA<br>CCATCATATACCACTACCACCACCATACCA<br>AACCACCACCGCAAACATCTATCTTCGGC<br>TAGAATTACATCAAAATTAACACATGATGAA<br>ACCAAAAATAAACAAAAACCAAGATGGGT<br>TAATCGTGTTGCCGCCGATACGGCGATAC<br>CACCAAGGACACCCCCGAACTCACCAAC<br>CACTACAACACCATTCACTAATCATCACCA<br>CCACAATCAGTAAAGTGAAATCAAACTTAA<br>ATGAAACCTTAACCCAAAATAAAATAAAATC<br>AAAATCAATAAGGAAATTTGTCATCTCCGA<br>TGACAACCACAGGGACCAAAAGTGTAAAT<br>TGCTATAATTAAAATCATATTATTTGATACAC<br>CAAATTACTTATTTAATTATTTGTAATAAAAC<br>TAACTTAAATTAGCGGTTAGATATTGAATGT<br>GGGCCAAGAGTCGAAATCGGTGTCTCTC<br>AGATCTAGTCGACACATCACCCTCTGATTC<br>GCTCTCTACTCTCGAGTGTGCGGTTCCCG<br>AATAATCGAATATCCTCACCAAGTTTTCCC<br>GTATATCTCTCGACAACCATCACTCTCTCT<br>CCGCCAACCTTACTCTTTCTGTAAGCATC<br>CTCCTCTCTCATCTACTATATGTGTACTTC<br>GATCGACTTCTAATTCCTTAACATCACAGG<br>AAAAACTCAAGTAATG |
| pTKS_L0_015<br>*Taraxacum* | Promoter -<br>5'UTR | This study | GGAGTTGTGATCTGTTGCTGAGTCCTCTT<br>GGTTCTATGAACTTCAAAGTGTTGTTCTTG |

| | | | |
|---|---|---|---|
| *kok-saghyz PTI1* | | | AGTTTGAAAAGTCAACTAATTCGAGATCGT<br>GATTATTTATTATCAAAGATAAAAAAAAATC<br>TTTTAACTCATTCTTGTTGGTGGTCCATGC<br>TTCTAGCCATGGTTTATTGCTTACACAATG<br>GTACGATTCTAGATCACTCAACATTTCAAG<br>TTCTCGGAATGTCTTATCTTCAGCCACGT<br>GCAAGGTTCAAGAGTTAGGTGTTGCTTTA<br>TTACACTTGTCCATTTCATAGTCAAAGCTT<br>AATGGTGAGTTTTCATCAATTTGTGTGCTT<br>ACTTTTAGTAGGCAGCGTTTTGATATTAAC<br>TTTATTTGTTTATTTGTTAGTTTTCAGTCTT<br>ATATATTTTGTTTTTGCCCGGCTAGATCTCT<br>AATTCGACCCGATTAAAAACTCGAGCTCG<br>AAATTTGACCGAGTCTTAGTTTCAAATTCG<br>GCCTTGAGTTTCATACAATAATCATTACTTT<br>CGAACTCGACTCAAGTATGAATACAACAAA<br>ACACATTAATTTGCAATAGAAAACAAGATTA<br>AGCCCACGACCTCGACTTGACTGCGGTT<br>CAGTTCCATTATGTAATTTATAACAAAACAA<br>AAGGTAAACATAACTAAGGTTAGTTAACTC<br>GCGAGCCTCACGAGTTGAGTAATATAATAA<br>TCAAGTTTATGTCGATATTTTTTTAGAACG<br>GAAACTATATAAAAGAGTTAGCAAAAACTA<br>GCAAAACAACCAATTACAAAAGAGTATTTT<br>GCAACCATGAGTTTCAGTTTGAATGAAATT<br>TATGGTTCCTACTACTTAACCACGTAAATG<br>AAAAAGTAATAATATAATCAAGAGTACTATC<br>TTTTCTATATGTTGAGTCTCCAAACACCAA<br>AACATTCATATACATTCACAACACCTAAATC<br>AAAATGACACAAATCGTTTCTATTATATCTA<br>TTCTCAAATATGCGACATGTTGTCCATCTA<br>TAGCCAATATTAAACTTGAGTAAAGTCATTT<br>CAAACTAAATCAATTTCGAATCGGCTCAAA<br>TATGTCATATGTTGAATCGATTCATTTACCC<br>TCTACGGCAGGCTTGTTTTTTTTTTTTTTTT<br>TTAATAAATTACGTTCTAAAATTATGAAATAT<br>AAATTTAACCCTGGATATCAACAACAGAAG<br>TCGGATGTCCTTATTTGGTGAGGCATATAG<br>TTGTCATCTATATCGCCGTTACAAAACTAA<br>AAGTCACTGATTTGAGGTTAAAGTTACGA<br>ATTCAACACCGCCTTTTGCTGTTGATGTTA<br>ATTTAAACCCCCATTATTTCTCTCTCTAACG<br>ACCCGTTTTCTTTCTCTCTCCTCCTCTTTG<br>TCATCGCTTCTTGCTTATCTGTCTCTCCAC<br>AACTTCTCGATCATCTGAAAAACAACACAA<br>TAAAAACAAAGCCCTAAATCAAGAAACCC<br>AAAGTGACAACACAAAAGGTATACAAACG<br>ACAGGTAAGCCTTCTCAATTGCGGTTTAAT<br>TTAATTTATTATAGACGACGATGGTTGCTTT<br>TTGAGTCTTCGAGGAAGGGTTTGCTGTGA |

| | | | |
|---|---|---|---|
| | | | CTCAATTGTACCGTTCAGTTAGATGCGAAA<br>GCAACCCTTCATCATCTTCTTAATAGTCTT<br>TGATTATCGGATCGTCTTTGGTCAGGGGT<br>TACGCTTCAGATTGGATTTTTCAAATTGAT<br>CTTTAATTCGGTTTCCTTATTGAATCTTTCT<br>GCGATTTCCCCCATTTGGGTTTCATTTTCC<br>CCTAATTTTAGTTCAATTACCGGTGGCTAC<br>ATCACATTCTTGTATACTACAACTCAATTTC<br>TTCTTCGCGTAAGATTTGTTTGTATAAATTC<br>CACACGGCAATG |
| pTKS_L0_016<br>*Taraxacum kok-saghyz ROF2* | Promoter - 5'UTR | This study | GGAGCGGTAAAGGATCAGATGGAGGTGA<br>CACCAATAACAGTGAGCTATGATTGAATTA<br>ATATTCTAGATTTGATAGTTCAGTTTTGTAG<br>CTTTAAAAACCGTATCCTTTGTATAAGTATC<br>TGGGACTGTTTTAAGTTTTTAACTTCTTATA<br>TAAATGAACTTTTCTAATACCGCAAACTATT<br>TGTGGTGAAATTGGTTGAATACTATTTAAAT<br>ATGCATAAAAAACAAGCTCATTTTATAGAA<br>CCTAACCTACCTTCAATTTTTTTTGCGATG<br>GTATTTGGTTAAGGATCTATATATACATTCA<br>TTTATATAGACACTCACAATACATACAATCT<br>TTGAATGTCTGTGCCAGGTTGACCTAAAA<br>TAACAAATCCTCACAATGAATGACACTTAC<br>GATTTAATATCAGTGTACCTAGATAACATAT<br>GTCTCAATGGTGTGATAATAAGTTTAACAA<br>CGTAACTTATTATCTAATATATATAGACACC<br>CACCAATTTCAAATTCTAAATATTCTTGAGT<br>GAATCTTAAACTCTAACACTGTTCAAATCC<br>TACCCAATTCCATCTCATCCAACACTAAAT<br>CCATCCACCTAATATACTGACCTCAATGTT<br>TGTTTTTCAAAAATTCTATCCAAATTATAATT<br>TTGATTATGATTTTTTCTCCATTTTTTAGTTT<br>TCACAACTTCTTTATACACGCTTTTTTTTAC<br>TTAATATACCTTTGTAATCATGTTTACATATT<br>ATTGTACAATATTTTTGTATAAACTCATTTTT<br>TCATAATTAATTCTAATTCTTTTATAATTTTAT<br>GTTATATTCTCATTTTACATGTATTTTTTTAA<br>GATTACCAAAAACATGTTTTATAACTCGTTT<br>ACATATCTAGCTTCATGCATGTAGATTTGTA<br>AAAGAACGTAAAAATATTAAAATAGACTTAA<br>TTTTAAAGTTATTGTTATTTTTTGGTTATTAA<br>TATCTAAATTTTGTTTACTTTTTTGTTTAATC<br>TATAAGATGTTCAAAAATGCGTACGAGTAA<br>CTTTGAAGATTTCGAATATTTGTTCAGTTAA<br>AACATTTAACTTCATTTTTAACCATTTTCTT<br>GTCCATCAACTCATCATGGCTTTATTAGCT<br>ATTAACAACGAAACCGTTAAATCTGACGTG<br>CGTTTACTTAGAAATTTTTGTTAATATCCGA<br>CTATTAACAACTTTAAAGATTTTGACTATTT |

| | | | |
|---|---|---|---|
| | | | TTACAGACCCAATTAGAGCCCAATCACGT<br>GTTTTGAAAAACATGACCATCAAAGCACT<br>GTAATTTCAGTTTATCCTTTTTAGAACATTA<br>TTCGTACAAAACTCTACTTGCTTTTATAAAT<br>AACAAAACTTACATTACTGTTTTTTATTATG<br>ATAAATTTTTAAGATTTCTGTCGCATCACAT<br>GTACATACACATTCTAGTCGAATTCAATTG<br>AAAAGTAAATGACTAACAAATTGTTAGATT<br>GTTATTGACGACACTAAACTTATCAATTGA<br>CGACACTAACCTTGTCCTTTTGAAAAGAA<br>AATATATAAGATAAAATATTCCCAGAATTTC<br>TAAAAGATCCTATTGGATAAAAATCCGAGC<br>CGGTAAATGCATAGTCAGTCTCTGACCGT<br>CGGATCACCAGGGCGGAAATCAAGCAGC<br>ATAGATAACCCGCACCACAGCGGATCACG<br>TGCTCTTACAACTCACAAGATCTCGAGAC<br>TTACGTCAACTTGATTTCTCTCGAAATATC<br>CTGACCCTCCGTCACTTCCCCTTTCGAAC<br>TCTCTGGAATCCCTAACTTTCTCCCTACTT<br>CTACTTACCATCTTCATATAAAATCCATTCG<br>AACTTAATCCTACTTGCTGATCTTAACACG<br>CCTATTTACCACTTCAATTTGCCCGTTTCT<br>GAGAAAAATAACCCATCTTTAATCTTGTTC<br>GAGAGAAAATG |
| pTKS_L0_017<br>*Taraxacum kok-saghyz RPL28* | Promoter - 5'UTR | This study | GGAGGAATAGAGTCCACGGGAATGAGCAT<br>ACGCAAGTAATTACTTTTTTTTTTTCAGGA<br>ATTGGAACTGCCGGTTTTCTGATTTTTTGT<br>ACTGAAACTGGAATCTACACTAATTCTCTA<br>ATTTTTGGAACTGGAACTGGAACTGCTTG<br>GAATTGTCGGAACTGGAACTGCATATTTTT<br>GTATTTTGAGTCTCATTTTTTAATTAATAAA<br>AATAATAATAAAAGAAGTTTAAAAGCAACCT<br>CATGACAAAAAAATCAAATCCAAACATACT<br>AAACAAAAAATAGTCTAATATTCAAAGAAA<br>ATTTTAAATGCAACATGAAATTCAAACATAC<br>TTAAAACAAATGTAGCAACTAAAGTGCGAA<br>GTGCGAAGTGTTCGGCTGTGCTGTAGGT<br>CAAACTTTACCCTAACACGCTTCATTCATT<br>AATTTACTATATTTTACTTTTAATTTTTAATAT<br>ATTAATATATAAAAAATAATTAATTATATAAAA<br>AGGCAGTTAGCAGTTCCGTAAATTATGAG<br>AATTCGAACCAGAATTGCCGAAGACAGTT<br>TCCGAATATTGAGAATTGGAACCGGACTT<br>GCCTGAGGCAGTTCCAGTTCCGGAACCG<br>CCAGTTCCGTAGCAGTTCCAGTTCCCAGT<br>TCAGGTACTTGCAGTTTCTGTTCATCCCTA<br>TTCCACACGGCCCATGTGGGCTTTCATGG<br>GTTAAACCACACGAATCGTGTAGAATTTTA<br>AGGATTAAACCACACAGGCCATAATGAAC |

| | | | |
|---|---|---|---|
| | | | CCCCTTGACTTGGGAATCATAGTTTTATAT<br>TTTAAGAGTTTGCCGTATTCCTTTGGACCT<br>CTTTGGTGTTCATACTTCATATTAAGACTAA<br>TAAGGAACATTCTAAGCTTTAGAGGTATCA<br>GTGACCTTTTAGGGGTATTTGGGTTAATTT<br>ACTCGTTGATCATAAGTGTTAAGAGCATAG<br>TACATGTAAAAATTTGACTATAAGTTACGGT<br>GAATTTACCTAGGGTACACATTTTTGATATC<br>AAATATTTGACAGTTAATATATAAAATCAAG<br>ATTCATATCACCAGAAAAAAAACCGAGTAA<br>TATAGCAACATATTGACAATATTTACCAATAT<br>CATATTATCTTAAATATAAAATATGGTTTGAA<br>GCTATTGCTCACAACAAAATGATTTTTGAT<br>GCCCTATCTGAGTTTGTATTATATTATATTTA<br>AATCTCTAAAAAAACTGGTTCGTGAAACC<br>CAAAAGGCTGAAGTTTGACAGTTAATATAT<br>AAAATCAAGATTCATATCACCAGAAAAAAA<br>ACCGAGTAATATAGCAACATATTGACAATAT<br>TTACCAATATCATATTATCTTAAATATAAAAT<br>ATGGTTTGAAGCTATTGCTCACAACAAAAT<br>GATTTTTGATGCCCTATCTGAGTTTGTATTA<br>TGTTATATTTAAATCTCTAAAAAAACTGGTT<br>CTTGAAACCCAAAAGGCCGAAGTTTTTCA<br>CATAGGCTTAACCCGAACGAAAAACCCAA<br>CCCAAGAAAAAGATTTCCAAACCGGTCCA<br>AGGCTCAAATTTAGATTGAGGGCTATAAGT<br>GTAAACAAATAAAAAGCGTAAGGGGTGCG<br>TTTAAACATTTAGCATCCCGATTATCGGTC<br>TAGGGTTTCAACTCCAGCTTTGCATATAAA<br>AGCGAACGTGGCCCATTTTTCCGCCTTCA<br>AGAACCCTCACAGCGAAAAACGCCGCCG<br>TAGCAAACCCTAGACGGTTAGCGCCCTTA<br>ATCTTCATATTCATGGAACATCTCTGTATAA<br>ATTTCATCTTTAACGTTGTTTTAATTTATTTG<br>ACACAGGATTAAGCGGGAGAAATG |
| pTKS_L0_018<br>*Taraxacum kok-saghyz RPL31* | Promoter - 5'UTR | This study | GGAGCCAATTCCAACAACAAAGCCAAAAA<br>TTTCATATTTTTGTGGAAAAATTATATCAATA<br>TAACTTTTCAGCTCCAACAATAAATTAACA<br>ATATAAACTGAACACAGATTTTAATACTATA<br>AAGTAATATAGTAAAATATGGATTATTGATTT<br>ATAAAAAGCAAGATATGCATAAAAATAATTA<br>TTTTATATGGCCAAAAGTGGTTTGGTGTTG<br>CTAAAATTTCATCATCCACTAAAATGGCGG<br>TCAATATAAATGGATTTTACTCGTAGTAACT<br>CCAATAATAGCTTATTTAAAAGCTTTTAATT<br>TATTATGTGAAAAAACTTTTAAATTTTTTTAT<br>CATTAGAGTGATTTTTTTTTTGGTAAAAGTT<br>AGTCAAAACACTTATTCTATACTAAAATCAT<br>CCCCAATGCATAAGTCTTTGTAAAGACTTA |

| | | | |
|---|---|---|---|
| | | | TTGTTTTTGCCATCTAAACTTTTCATTAAAA<br>AAAGAGGAAAAATCTTTAAATTTTTTTTTAC<br>TCCAATACATCTAAATTTATGAAAAGCTTTT<br>TTATCTTTTGCAAAAGATTTAGTAAATAATA<br>AGCTTTTGGTTGAAAAAATTTTTGCTTGAA<br>GCTCATAACTAATTATATGACTTGTTCAAAA<br>TGTAAAAAAAAGTTTCAAATAACCTAGTATT<br>GGAGATACTTTAACCTTTTAATGTTTTAAGA<br>GCAACTCCGATCGATTAGTATAGAAAAAAA<br>ACTTTTCAAAATGGTTAACCACTGAACATA<br>AAAATTAGTGGAACGGTGATTTGGCAAAA<br>ATAATAAGATTTTGTAAAGTTTAACCATTAG<br>AAATGCTCTCATTTTACACGATTATATCGTG<br>AAGTTGGACATGATCCTTGCATTGTATTTA<br>ACGCTTCATTTTCAATTGCATATTTTTTCCT<br>TTTTTTCCATTTCCATCTTGATTTTGCTAAG<br>TTTAAAACCAATAAAACTCTATATTAGGAGT<br>TTTATATCTCAAATCTCTTTATATGTATGTTC<br>ATAATAATATTACATTCATATTACCAATTCTC<br>ATAAATGGTTCCTAACTATTTTATTATAACAA<br>TAGTTACAAAATTTTTTTATAACTAATTGTC<br>CACGGAATACAATTTTTTCTCTTCCGAAAA<br>ATATATGTTATTTTTGCCAAATGTAAGTTAG<br>TGAAACAAACGATAAATATAAGTAAGACCA<br>AATCGACGACCTGATGCAAATCAATGCCT<br>TTAATAGTCGACAACCCTCATCTTATGGGT<br>AGGTGACTTCTGGACTAGATCATATTCTTG<br>GATTTTATTGAAATCAATATCGCAAAAAATG<br>GTTGCGTAAGCAAGTAAAAAATATAAACGG<br>ACACACGTAACTTGTCAAAATCAATCTATAT<br>GGGGGTTAGACTAGGAAATATATCTTCCAA<br>GCCATGCGACTAACAATCAGGTGATTGCC<br>TCAGTAATTTAAACAACAAAAACGAAGTTG<br>TCTTTACAGATTTACAGTTTTTCAGTTATTC<br>TATTCCGTATATTTTGAATTTATGTTATCAAT<br>TTATCTAAAATATTTAACTATTTTGTTAGATA<br>TATGGAACAATAAAAAAATCATGAGGATCA<br>CCACATCTAGTCATCTAGACATTTCCTCTT<br>CAAGGTTGTCGATTTGAGCTGGTTCACCA<br>ACAATCTTTATATACCCATATTATTTCACATC<br>AAATTGTTTGTGTGCATTTTATTTAAATTGG<br>ACCATATCGGGCAAAGGCCCACAACAATC<br>AAAATAACCGGTAACCCGAGTAGCATTCTA<br>TTAGGGTTTTTATAGCTTCGGCCTGTCATT<br>TTTCTTTTAGCGCCTCCGTCTTCCTCCTCT<br>GCTACTGATTCGGAAACCCTAGGTCTATCT<br>CTCTTTCTTTCGAACACACACAGTCACATT<br>CACGGATATATGTTTAAACTTAAGCCGAAC<br>GATTTTCCATTCTACATTTTATTTTGTCTTT<br>TGTCTTTAGAATCGATTTGACGATTGCTAA |

| | | | |
| --- | --- | --- | --- |
| | | | CTATAAGGCTATATTTCTCTGCTTGTTGTG<br>CAGGTAAGGTGTAAGCGAGAGAGGCAAA<br>AAAATG |
| pTKS_L0_019<br>*Taraxacum kok-saghyz TUB* | Promoter - 5'UTR | This study | GGAGCGAGCCTGAATCAGATAACAAGGC<br>CTACCAGTAAACTCAAAACACTGACTGAA<br>GTTGGATCAAGATTTTTAAATTTTGAAAAC<br>GCTAAATCCGAATCTAAGAATGCTTTTGCT<br>TATAAATTGGGGTTCTTTTTTATCTGTTTGA<br>TGTGGTTTGTTATGTTGTATATGCAATATGA<br>AAAGTCAGATCAAGATATTCTTACAGCTCA<br>TATTTTAAAATTTGAAAACCCAAACCCTTAA<br>TCTGAATTTGGGTTTCTTTCTTTTCCTTTT<br>CCTTTTTCTTTTTCGATATTGACTTTGATTT<br>TTGTTTTTGTGTGTGAAGTTAAGGGACAG<br>AAGATGACAACTCGAAAGTTTGGAGTAGA<br>TGTTAGTAATAACAGAAGAGCTTTGGGTGT<br>GATTAATCAGAAATGAGGAGCTCAAATTTA<br>CCCATGTGCTGTCAACAAAAGAGCTTTAT<br>CACAGTATGATCTCATTAATTTAAAAAAGAT<br>TATATTCTAATCATATTACACATTCTGTAGAT<br>ACAATTTTGCTGATTTTTACTCTAATTTGAT<br>CTTTAGAGCAAACGGAAACAATGAAAAGA<br>TGGAAAAAATGGAGATATAGTAATAGATCA<br>ATACCATCGTTACAAGGTTTTGTTTGTGTA<br>CAAGGTATATTTCTTTGTTCACTTTCACTTA<br>TCACATTTACATTGACCAAACACAAGAATA<br>CGTTGACCTTATTGCCACAATGGGATCCAT<br>TCCAAATGAATTAATCTTTGTTTACAGATG<br>GGGCAGGAACTCAAGTCAGCAAAGAAGG<br>AATCATGTATTACAACAATCTTATAAACTAC<br>CTTCTCTAAAAAGGTACACATTGAAATTAT<br>CAATTTCCAATTTCTTTCAAGGATCAATTCT<br>CAAAAGTAACCTTCAATAGGAATTGAGCCA<br>TATGTAACATTATACCATTGTGATCTCCCAT<br>TGCATCTTCATGATTCAACTGGAGGGTGC<br>TTAAGTGACTCATTTGTGCTAGGTTTCATT<br>TCATTTTTGCTCCTTACACTAAATATACTAG<br>GGTAGATATTTTTTATGTTTTTAACTTTATTT<br>CATATTATTATTGCTAAAATTATTTGTTAATG<br>TGAGTTTATGATTTTTAGGTACTTGGATCT<br>GATATTTTTTGGAGGCTATCCTAAATCTATG<br>CAAGAAAGAGTTGGAAACTTGCTTCCTAT<br>GTTTAAAAAAAAAATAGAGATTTGTTAAAG<br>GACTCTTTAGATTTTGTTGGGTTGAATCAC<br>TATATATCAAGAATTTGTTTGTGGGGCGGA<br>TGGTGGTGTATATTGCAGGGTAGCCAGAA<br>AAAAAAATCATACAATTTTGATCGGTGTTC<br>GCCCTTATTATGCTATAAGTGGAGACTGAA<br>AGGCAAACAAGAAATAGAGCCTGAAGTTG |

| | | | |
| --- | --- | --- | --- |
| | | | ATCCAGTAATGAACCACAATTAGATACAAC<br>ATAAATGAAATTAAGTCGCTTTGTGTGTTG<br>ATTTTTGAAGAAACAGCAAATGTAATGATT<br>TATTGCAATTCTTTACCTTATTCTAACAAAT<br>TGATTTTTAGCTATAGATTGGCGTATCTATT<br>TATTCATCAATTTTGTTGTATTGTATCTTACT<br>AGAATTTTTTGATTTACAATTCTTAATGTTT<br>CATCATTTAATTTGTTTTTAGTTAATCCGTG<br>TAATACACGGGACTCACAACTAAAGTCCC<br>AACTAGTAACAATATATACTAAAACAATAAT<br>TTATAAGATGGACAAAAAACTTTATAATAAA<br>AAAATATCAAAATCACCAAATTTTAACAGC<br>ATTAATCAAACTGGCATAAAATTAAAACATA<br>AATTAAGAAAAAGGCATCAATTCTATAATTA<br>TAGAGACAGCTAGTGTATATCAATACATAC<br>ACAAGTATCATCACTCCCTCTTATAAGTCT<br>TGAATTAGGTCAGTAGTTCTACATAGCAGA<br>AAAGTAGAAGAAATTTTCTAAAAGAAACAA<br>AGAAAAAGCTTTCTTCGCACTTCAATCCTC<br>ATTTCAGATACAAAAATG |
| pTKS_L0_020<br>*Taraxacum kok-saghyz VPS4* | Promoter - 5'UTR | This study | GGAGTTCTGAATTCACCACCAGACAACTA<br>ATATAATTTACTTCCCTCCTGTTACTCAAAT<br>TTTGTTAATATTAAAATTATATTTGCTTTATTA<br>CTACCATTCACGAAATTATCATACACATTTG<br>CCAAATTAAAAGATTTGTGATAACCAATCT<br>CTTTGTAACATATTCATGATAATTGTTAGTG<br>TGGGTTCATTTTTTAAGAAAATTACTCTTTA<br>ATGAGGACCAAGTTGTCAAGATATTTTCTA<br>ATGTAATATTTTTGTTCTTACAGGAAATATG<br>CTGAGGGTTTACTCGAACATTTTAGACATA<br>ACATCCACAAATGAAAAAAAGAAAGCATTT<br>AATTTCAAATGCTAGACAAATCAGAAGAGA<br>TCCCCAATTTACTACTGGTTTGTATAAATGA<br>TGTTTTGATTGATCGATTCCATAGACAAGA<br>AAAAATTTACTATAGTGTTGATGAAGTCATA<br>GATGATAGGAATGGCTTATATCCGGTGGAA<br>TTCTTGAACTTCCTGACGTAGCCCCTCATT<br>ACCTTCGGCTTAAAGTCGGATGCCCGATA<br>ATATTGTTACGGAATATTGACCCATCTAATG<br>GATTGTGTAATGGTACACAATTGATATGCC<br>GGAGTTTTCAGCCTCATGTTATTGAAGCG<br>GAAATAGTTGTTGGTCAACATGCTGGAAAT<br>AGGGTGTTTTTGCCAAAGATTCCGCTATC<br>ACCGTCTGATGATGACATGTTTCCATTTAA<br>GGTAAGGAGGAAACAATTCTCCGTTAGAT<br>TATGTTTTGCCATGACTATAAAAAAAGCTC<br>AGGGACAAACAATTCATAATGTTAGTGTTT<br>ATCTTCCAGAACTGTATTCTCGCATGGTCA<br>ACTTTATGTTGCATTGTCTAGGAGGATCTC |

| | | | |
|---|---|---|---|
| | | | ACGTGGAAATACAAAGGTCTTAGTGAAGT<br>CTCGCGAAAAATCCAACGTCGATGAAGTC<br>TATACATCAAATGTGGTCTATAAAAAGTGTT<br>ATCAGATTAACAACGTACAATCATTCTGGT<br>ATTATTAGAAATTCCATATGTTTAGTATATTC<br>TAATATTTGTTTAATGATTTCTCCTTATATTG<br>CATTTGTATGTTGGCAAACATTCGTATAGC<br>TTCCACCATTGTATCATGTGTTATTTTGATC<br>ATTATCCTAAACTATATTATATCACATCACCA<br>CTAACCATCTCAATAGAATATGCAATGTTTT<br>CAAAATAAACCTATTTGCTGAAACGAAACT<br>TATCATCGTCCTTAAACTAAATTGCTTCAAT<br>ATAATTCAATAATATCACACGATTGACATCG<br>AACCGTACTACTTTATACTCGCCCCTACCC<br>ATTCGTGCCCCGCCGCATTGCGTGGGTAA<br>CCGGCTAGTTAAAAAAAAGTACATACGACT<br>AAAAAGCTATTCTGAATCAGTAGGGGGCC<br>ATGATTTCACAGCCCATTTTTCAGCCTTAT<br>TCACAGCCCATTTTTCAGCCTTATTCACAG<br>CCCATTTCGTTGGCCAACATTTCATCAAGT<br>ATATCTTATGCACTATACATTATACACGGTT<br>GATTTTACTTTTTAGATTTTGCAGTGACGA<br>CTATCATTTCTCAACGACTGCACTATGATT<br>AAAATAATTGATGCCTTATGTAAAATGTTCC<br>GGAAAATGGTTACAATTATTTTTTTTCTTCA<br>TATAATATGATATTAGATTTTAACTTTTTTTAT<br>TGTTATAAAAAATATATTTTCATTGGAGCTT<br>TTATCAAGCAAATGAATAGTATTTTCGGAT<br>GAAAAAACGATTAGTGTGGCCAAGACCGT<br>TATTTGAGCACACAAAATAAAAATAAAGCA<br>ACCCTCTGAGGCTCTAACTCGCGTGTAAT<br>TTTGAATTGGGAAGCATTTTACTCCATTCC<br>TTCGTCACCTGATCATAGTCGTCTTCTCCC<br>TTTTTCCTCCAATCAAACCCCCAAATTAGT<br>CGATTTCAGTTCCCCCGATCCACCTTAATT<br>TCTAGGGTTTCACTCCCTTTTCCCTTCTCA<br>TAGTCCCACAATCGTTCGATCACAAAAAC<br>CCTTGATTTAACATATGCAATG |
| pTKS_L0_021<br>*NahG-p19* | Coding Sequence | Fusion of NahG-p19. Both proteins are fused by a GSG linker attached to a P2A peptide. Used to reduce post-transcriptional gene silencing (PTGS) (Ji and Ding, 2001; Silhavy *et al.*, 2002; Wang *et al.*, | AATGAAAAACAATAAACTTGGCTTGCGCAT<br>CGGTATCGTCGGCGGCGGAATTTCCGGC<br>GTTGCCTTAGCACTGGAACTCTGCCGCTA<br>CTCCCATATCCAGGTACAGCTGTTCGAGG<br>CTGCGCCGGCTTTCGGTGAGGTCGGTGC<br>CGGCGTGTCCTTTGGCCCCAACGCGGTG<br>CGCGCCATTGTCGGCCTGGGCTTGGGCG<br>AGGCCTACCTGCAGGTTGCCGACCGTAC<br>TTCGGAGCCCTGGGAGGACGTGTGGTTC<br>GAATGGCGGCGCGGCAGCGATGCCAGCT<br>ATCTGGGAGCCACCATCGCTCCGGGCGT |

| | | | |
|---|---|---|---|
| | | 2026) | GGGCCAGTCCTCGGTACACCGGGCGGAT<br>TTCATCGACGCCCTAGTAACTCACCTCCC<br>AGAAGGTATCGCCCAATTCGGGAAGCGC<br>GCCACCCAGGTCGAGCAGCAGGGTGGC<br>GAAGTGCAAGTGCTGTTCACCGACGGCA<br>CAGAGTACCGCTGCGACCTTCTGATCGGT<br>GCCGACGGAATCAAGTCAGCGCTCCGTA<br>GCCATGTGCTGGAAGGTCAGGGGCTGGC<br>CCCACAAGTGCCGCGATTCAGCGGCACC<br>TGTGCCTATCGGGGGATGGTCGACAGCC<br>TGCATCTGCGAGAAGCCTATCGGGCCCAT<br>GGCATCGACGAGCACTTGGTGGACGTGC<br>CGCAGATGTACCTAGGGCTCGACGGCCAT<br>ATCCTCACCTTTCCAGTGAGGAATGGCGG<br>CATCATCAACGTGGTGGCTTTCATCTCCG<br>ACCGTAGCGAGCCGAAGCCGACCTGGCC<br>TGCGGATGCCCCTTGGGTGCGTGAGGCG<br>AGCCAGCGCGAGATGCTCGATGCCTTCG<br>CGGGTTGGGGGGATGCCGCGCGCGCCC<br>TGCTGGAGTGCATCCCGGCACCAACTCT<br>CTGGGCACTGCATGACCTGGCGGAGCTG<br>CCGGGCTACGTGCACGGTCGGGTCGTCC<br>TGATCGGCGACGCAGCTCACGCCATGCT<br>GCCGCACCAAGGTGCCGGTGCTGGCCAA<br>GGGCTTGAGGACGCCTACTTCCTCGCCC<br>GCCTGTTGGGCGATACGCAGGCCGATGC<br>CGGCAACCTCGCCGAGCTGCTTGAAGCC<br>TACGACGACCTGCGCCGCCCTCGTGCCT<br>GTCGCGTGCAGCAAACCTCCTGGGAAAC<br>CGGCGAGTTATACGAGTTGCGCGACCCC<br>GTCGTCGGTGCGAACGAGCAGCTGCTGG<br>GGGAAAACCTGGCGACCCGCTTCGACTG<br>GCTGTGGAACCACGACCTCGACACTGAC<br>CTGGCCGAGGCCCGTGCGCGGCTGGGT<br>TGGGAGCATGGTGGCGGGGGTGCGCTAC<br>GTCAAGGGGGTAGCGGAGCTACCAATTTT<br>AGCCTCCTTAAGCAGGCTGGTGATGTAGA<br>AGAGAACCCCGGGCCTATGGAACGAGCT<br>ATACAAGGAAACGACGCTAGGGAACAAGC<br>TAACAGTGAACGTTGGGATGGAGGATCAG<br>GAGGTACCACTTCTCCCTTCAAACTTCCT<br>GACGAAAGTCCGAGTTGGACTGAGTGGC<br>GGCTACATAACGATGAGACTAATTCGAATC<br>AAGATAATCCCCTTGGTTTCAAGGAAAGC<br>TGGGGTTTCGGGAAAGTTGTATTTAAGAG<br>ATATCTCAGATACGACAGGACGGAAGCTT<br>CACTGCACAGAGTCCTTGGATCTTGGACG<br>GGAGATTCGGTTAACTATGCAGCATCTCG<br>ATTTTTCGGTTTCGACCAGATCGGATGTAC<br>CTATAGTATTCGGTTTCGAGGAGTTAGTAT |

| | | | |
|---|---|---|---|
| | | | CACCGTTTCTGGAGGCTCTCGAACTCTTC<br>AGCATCTCTGTGAGATGGCAATTCGGTCT<br>AAGCAAGAACTGCTACAGCTTGCCCCAAT<br>CGAAGTGGAAAGTAATGTATCAAGAGGAT<br>GCCCTGAAGGTACTGAAACCTTCGAAAAA<br>GAAAGCGAGGCTT |
| pTKS_L0_022<br>*p19* | Coding Sequence | p19 silencing suppressor; sequesters small interfering RNA (siRNA) species that are involved in post-transcriptional gene silencing (Silhavy *et al.*, 2002) | AATGGAACGAGCTATACAAGGAAACGACG<br>CTAGGGAACAAGCTAACAGTGAACGTTGG<br>GATGGAGGATCAGGAGGTACCACTTCTCC<br>CTTCAAACTTCCTGACGAAAGTCCGAGTT<br>GGACTGAGTGGCGGCTACATAACGATGAG<br>ACTAATTCGAATCAAGATAATCCCCTTGGT<br>TTCAAGGAAAGCTGGGGTTTCGGGAAAG<br>TTGTATTTAAGAGATATCTCAGATACGACA<br>GGACGGAAGCTTCACTGCACAGAGTCCT<br>TGGATCTTGGACGGGAGATTCGGTTAACT<br>ATGCAGCATCTCGATTTTTCGGTTTCGAC<br>CAGATCGGATGTACCTATAGTATTCGGTTT<br>CGAGGAGTTAGTATCACCGTTTCTGGAGG<br>CTCTCGAACTCTTCAGCATCTCTGTGAGA<br>TGGCAATTCGGTCTAAGCAAGAACTGCTA<br>CAGCTTGCCCCAATCGAAGTGGAAAGTAA<br>TGTATCAAGAGGATGCCCTGAAGGTACTG<br>AAACCTTCGAAAAAGAAAGCGAGGCTT |
| pTKS_L0_023<br>*RUBY* | Coding Sequence | RUBY marker (CYP76AD1 - DOPA - Glycosyltransferase; fused by GSG-P2A linker);<br>Produces betalain out of tyrosine (Chamness *et al.*, 2023) | AATGATGGATCATGCGACCCTCGCCATGA<br>TCCTCGCGATCTGGTTCATCAGCTTCCAC<br>TTCATCAAGCTGCTGTTCTCCCAGCAGAC<br>CACCAAGCTGCTTCCGCCAGGACCAAAG<br>CCGCTTCCGATCATCGGCAACATCCTTGA<br>GGTGGGCAAGAAGCCGCATCGGTCCTTC<br>GCCAACCTCGCCAAGATTCACGGCCCAC<br>TCATTTCCCTCAGACTCGGCTCTGTGACC<br>ACCATCGTTGTGTCCTCTGCCGACGTGGC<br>CAAAGAGATGTTCCTCAAGAAGGATCACC<br>CGCTCTCCAACCGCACGATCCCGAATAGT<br>GTTACAGCCGGCGACCACCACAAGCTCA<br>CCATGTCTTGGCTCCCGGTGTCTCCGAAG<br>TGGCGCAACTTCCGCAAGATTACCGCCGT<br>GCATCTGCTCTCCCCACAGAGACTCGATG<br>CCTGCCAGACATTCAGGCACGCCAAGGT<br>GCAGCAGCTCTACGAGTACGTTCAAGAGT<br>GCGCCCAGAAAGGCCAGGCCGTGGATAT<br>TGGCAAGGCCGCCTTTACGACCAGCCTC<br>AACCTCCTCAGCAAGCTGTTCTTCAGCGT<br>CGAGCTGGCGCACCACAAGTCCCATACC<br>AGCCAAGAGTTCAAAGAGCTGATCTGGAA<br>CATCATGGAAGATATAGGCAAGCCGAACT<br>ACGCCGACTACTTCCCGATTCTCGGCTGC |

| | | | |
|---|---|---|---|
| | | | GTTGACCCATCTGGCATTAGAAGAAGGCT<br>CGCCTGCTCCTTCGACAAGCTGATCGCC<br>GTGTTCCAGGGCATCATCTGCGAGAGACT<br>CGCCCCAGATTCCTCCACCACAACTACCA<br>CCACCACCGACGACGTGCTCGATGTGCT<br>CCTCCAGCTGTTCAAGCAGAACGAGCTG<br>ACGATGGGCGAGATCAACCACCTCCTCGT<br>GGACATCTTCGACGCCGGCACCGATACC<br>ACATCCTCCACATTCGAGTGGGTGATGAC<br>CGAGCTGATCCGCAATCCAGAGATGATGG<br>AAAAGGCCCAAGAGGAAATCAAGCAGGT<br>CCTCGGCAAGGACAAGCAGATCCAAGAG<br>TCCGACATCATCAACCTGCCGTACCTCCA<br>GGCGATCATCAAAGAGACACTCCGCCTCC<br>ATCCGCCGACCGTGTTCTTGCTCCCAAGA<br>AAGGCCGACACCGATGTCGAGCTGTACG<br>GCTACATCGTGCCGAAGGATGCCCAGATC<br>CTCGTGAACCTCTGGGCCATTGGCAGGG<br>ACCCAAACGCCTGGCAGAACGCCGATATT<br>TTCAGCCCAGAGCGCTTCATCGGCTGCG<br>AGATCGATGTTAAGGGCCGCGATTTCGGC<br>CTCCTTCCATTTGGCGCTGGCCGCAGAAT<br>TTGCCCAGGCATGAATCTCGCCATCAGGA<br>TGCTCACCCTCATGCTCGCCACACTCCTC<br>CAGTTCTTCAACTGGAAGCTCGAAGGCG<br>ACATCTCCCCGAAGGACCTCGACATGGAC<br>GAGAAGTTCGGCATTGCGCTCCAAAAGAC<br>CAAGCCGCTCAAGCTCATCCCGATTCCGC<br>GCTACGGTAGCGGAGCTACCAATTTTAGC<br>CTCCTTAAGCAGGCTGGTGATGTAGAAGA<br>GAACCCCGGGCCTATGAAGATGATGAAC<br>GGCGAGGACGCCAACGACCAGATGATCA<br>AAGAGTCCTTCTTCATCACCCACGGCAAC<br>CCGATCCTCACCGTCGAGGATACACATCC<br>GCTCAGGCCGTTCTTCGAGACATGGCGC<br>GAGAAGATTTTCTCCAAGAAGCCGAAGGC<br>CATCCTCATCATCTCCGGCCACTGGGAGA<br>CAGTGAAGCCAACCGTGAACGCCGTGCA<br>CATCAACGACACCATCCACGACTTCGACG<br>ACTACCCAGCCGCCATGTACCAGTTCAAG<br>TACCCAGCTCCAGGCGAGCCAGAGCTTG<br>CGAGAAAGGTGGAAGAGATCCTCAAGAA<br>GTCCGGGTTCGAGACAGCCGAGACAGAC<br>CAAAAGAGGGGCCTTGATCACGGCGCCT<br>GGGTTCCACTCATGCTCATGTATCCAGAG<br>GCGGACATCCCGGTGTGCCAGCTCTCAG<br>TTCAGCCACATCTCGACGGCACCTACCAC<br>TACAATCTCGGCAGAGCCCTCGCGCCGC<br>TCAAGAATGATGGCGTGCTCATTATTGGCT<br>CCGGCAGCGCCACACATCCACTCGATGA |

| | | | |
|---|---|---|---|
| | | | GACACCGCACTACTTCGATGGTGTTGCCC<br>CTTGGGCCGCTGCCTTCGATTCTTGGCTT<br>AGGAAGGCCCTCATCAACGGCCGCTTCG<br>AGGAAGTGAACATCTACGAGAGCAAGGC<br>CCCGAACTGGAAGCTCGCCCATCCATTTC<br>CAGAGCACTTCTACCCGCTCCACGTTGTG<br>CTCGGCGCTGCTGGTGAAAAGTGGAAGG<br>CCGAGCTGATCCACTCCTCCTGGGATCAT<br>GGCACACTTTGCCACGGCTCCTACAAGTT<br>CACCTCCGCCGGATCCGGAGCAACCAAC<br>TTTAGCCTGCTCAAGCAAGCAGGAGATGT<br>TGAGGAAAATCCTGGCCCCATGACCGCC<br>ATCAAGATGAACACCAACGGCGAGGGCG<br>AGACACAGCACATCCTCATGATCCCGTTC<br>ATGGCGCAGGGCCACCTCAGGCCATTTC<br>TCGAACTCGCCATGTTCCTCTACAAGCGC<br>TCCCACGTGATCATCACCCTGCTCACAAC<br>TCCGCTCAATGCCGGCTTCCTCAGGCAC<br>CTCCTTCACCACCATTCCTACTCCTCCAG<br>CGGCATCAGGATCGTCGAGCTGCCATTCA<br>ACTCCACCAACCACGGACTCCCACCGGG<br>CATCGAGAACACCGATAAGCTCACACTCC<br>CGCTCGTGGTGTCCCTCTTCCATTCCACC<br>ATCAGCCTCGATCCGCACCTCCGCGATTA<br>CATCTCCAGGCATTTCAGCCCAGCCAGGC<br>CACCACTCTGCGTGATCCATGATGTGTTC<br>CTCGGCTGGGTTGACCAGGTGGCCAAGG<br>ATGTGGGCTCTACAGGCGTGGTGTTCACA<br>ACAGGCGGCGCTTATGGCACATCCGCCTA<br>CGTGTCCATCTGGAACGATCTCCCGCACC<br>AGAACTACTCCGACGACCAAGAGTTCCCG<br>CTGCCAGGCTTCCCAGAGAACCATAAGTT<br>CCGCAGGTCCCAGCTCCATCGGTTCCTC<br>AGATATGCCGACGGCTCCGACGATTGGTC<br>CAAGTATTTCCAGCCGCAGCTCCGCCAGT<br>CCATGAAGTCTTTTGGCTGGCTCTGCAAC<br>TCCGTGGAAGAGATCGAGACACTCGGCT<br>TCTCCATCCTCCGCAACTACACCAAGCTG<br>CCGATCTGGGGCATCGGCCCACTTATTGC<br>TTCCCCAGTGCAGCACTCCTCCTCCGACA<br>ACAATTCAACAGGCGCCGAGTTCGTGCA<br>GTGGCTCAGCCTCAAAGAGCCGGACTCC<br>GTCCTCTACATCTCCTTCGGCTCCCAGAA<br>CACGATCAGCCCGACGCAGATGATGGAA<br>CTCGCTGCTGGCCTTGAGTCCTCCGAGA<br>AGCCATTCCTCTGGGTGATCAGAGCCCC<br>GTTCGGCTTCGACATCAACGAAGAGATGC<br>GCCCAGAGTGGCTGCCAGAGGGCTTTGA<br>GGAACGCATGAAGGTGAAGAAACAGGGC<br>AAGCTCGTGTACAAGCTCGGCCCGCAGC |

| | | | |
|---|---|---|---|
| | | | TTGAGATCCTCAACCATGAATCCATCGGC<br>GGCTTTCTCACCCACTGCGGATGGAACA<br>GCATCCTTGAGTCTCTTCGCGAGGGCGTT<br>CCGATGCTTGGATGGCCACTTGCTGCCG<br>AGCAGGCCTACAACCTCAAGTACCTCGAA<br>GATGAGATGGGCGTCGCGGTTGAGCTTG<br>CTAGAGGCCTCGAAGGCGAGATCTCCAA<br>AGAGAAGGTCAAGCGCATCGTCGAGATG<br>ATCCTTGAGCGCAACGAGGGCTCCAAAG<br>GCTGGGAGATGAAGAATCGCGCCGTGGA<br>AATGGGCAAAAAGCTCAAGGACGCCGTG<br>AACGAGGAAAAAGAGCTGAAGGGCTCCT<br>CCGTGAAGGCGATCGACGATTTCCTCGAC<br>GCCGTCATGCAGGCCAAACTTGAGCCAA<br>GCCTCCAGTGATAGTGAGCTT |
| pTKS_L0_024<br>*mScarlet3* | Coding Sequence | The coding sequence of *mScarlet3 (Gadella et al., 2023)* was codon-optimised for Zea mays with the IDT codon optimisation tool to raise GC content, which has been associated with higher expression in plants. Intron 2 of the *A. thaliana* α-tubulin gene was inserted. | AATGGACTCGACAGAAGCTGTCATAAAAG<br>AGTTCATGCGGTTCAAAGTGCATATGGAG<br>GGGAGCATGAACGGACACGAGTTCGAAA<br>TTGAAGGCGAAGGCGAAGGCAGGCCCTA<br>CGAGGGAACGCAGACCGCCAAACTGAGG<br>GTCACAAAGGGTGGACCCCTGCCTTTCT<br>CGTGGGACATTCTCTCCCCGCAATTTATG<br>TACGGTTCGAGGGCCTTTACTAAGCACCC<br>GGCAGACATCCCAGATTACTGGAAACAGT<br>CATTCCCAGAGGTAAGTTACTCCTTCCCTT<br>GTTTCTTCATCATCAACCATATCTTGTTGA<br>ATTTACTGTTCATTCACTGATTTACTTTTGA<br>AATCTTATTTCAGGGGTTCAAATGGGAGC<br>GGGTGATGAACTTCGAGGATGGCGGAGC<br>CGTCAGCGTCGCGCAGGATACAAGCCTG<br>GAGGATGGTACGTTGATCTACAAGGTGAA<br>GCTCAGAGGGACAAACTTCCCTCCTGAC<br>GGCCCCGTCATGCAGAAGAAAACTATGG<br>GATGGGAGGCGAGCACTGAAAGGCTTTA<br>CCCAGAAGATGTGGTCCTGAAGGGCGAC<br>ATAAAAATGGCCCTCAGGCTCAAAGACGG<br>CGGTAGGTACCTCGCCGACTTTAAGACAA<br>CCTACAGGGCGAAGAAACCGGTCCAAAT<br>GCCTGGGGCCTTTAACATCGACCGGAAA<br>CTGGACATAACCAGCCATAATGAGGACTAT<br>ACTGTCGTCGAACAGTACGAACGGAGCG<br>TTGCCAGACATTCGACGGGCGGCTCAGG<br>TGGCTCTGCTT |
| pTKS_L0_025<br>*mStayGold* | Coding Sequence | The coding sequences of *mStayGold (Ando et al., 2024)* was codon-optimised for | AATGGTGAGCACCGGGGAGGAACTCTTC<br>ACCGGCGTTGTTCCGTTCAAGTTCCAGCT<br>TAAGGGTACCATTAATGGGAAGTCCTTCA<br>CCGTGGAAGGGGAGGGTGAGGGGAACA<br>GCCATGAGGGGAGCCATAAGGGGAAATAT |

| | | | |
|---|---|---|---|
| | | Zea mays with the IDT codon optimisation tool to raise GC content, which has been associated with higher expression in plants. Intron 3 of the *A. thaliana* RPL23A2 gene was inserted. | GTTTGCACTTCCGGCAAACTGCCAATGTC<br>TTGGGCAGCTCTTGGCACCTCCTTCGGC<br>TACGGTATGAAGTATTACACGAAGTACCCA<br>TCCGGCCTTAAGAACTGGTTCCATGAGGT<br>TATGCCGGAGGTAAACACTAAAACTTCACT<br>GAGATATGGGTTTATGTAAACATGGAGTGA<br>TGAGTGTATGTTTGTATGCAGGGCTTCAC<br>GTACGACAGGCACATTCAGTATAAGGGTG<br>ACGGCAGCATCCACGCCAAGCACCAGCA<br>CTTCATGAAGAACGGAACGTACCATAATAT<br>CGTTGAGTTTACTGGGCAAGACTTCAAGG<br>AAAATTCCCCGGTTCTCACCGGCGACATG<br>GACGTTAGCCTCCCCAACGAGGTGCAGC<br>ACATTCCCATTGACGACGGAGTCGAGTGT<br>ACCGTGACCTTGCAGTATCCGCTCCTCTC<br>GGACGAGAGCAAGTGCGTCGAAGCCTAC<br>CAGAATACAATCATTAAGCCTCTTCATAAC<br>CAGCCCGCTCCGGACGTTCCATTTCATTG<br>GATTCGGAAGCAGTACACCCAGTCCAAG<br>GACGACACCGAGGAGAGGGACCATATCAT<br>CCAAAGCGAAACGCTTGAGGCGCATTTAG<br>CTT |
| pTKS_L0_026<br>*NanoLuc* | Coding Sequence | The coding sequence of NanoLuc luciferase (Kocaoglan et al., 2024) was codon-optimised for *A. thaliana* with the IDT tool. Intron 2 of the *A. thaliana* α-tubulin gene was inserted. | AATGGTGTTCACACTCGAAGATTTCGTTG<br>GGGACTGGCGACAGACAGCCGGCTACAA<br>CCTGGACCAAGTCCTTGAACAGGTAAGTT<br>ACTCCTTCCCTTGTTTCTTCATCATCAACC<br>ATATCTTGTTGAATTTACTGTTCATTCACTG<br>ATTTACTTTTGAAATCTTATTTCAGGGAGG<br>TGTGTCCAGTTTGTTTCAGAATCTCGGGG<br>TGTCCGTAACTCCGATCCAAAGGATTGTC<br>CTGAGCGGTGAAAATGGGCTGAAGATCG<br>ACATCCATGTCATCATCCCGTATGAAGGTC<br>TGAGCGGCGACCAAATGGGCCAGATCGA<br>AAAAATTTTTAAGGTGGTGTACCCTGTGG<br>ATGATCATCACTTTAAGGTGATCCTGCACT<br>ATGGCACACTGGTAATCGACGGGGTTACG<br>CCGAACATGATCGACTATTTCGGACGGCC<br>GTATGAAGGCATCGCCGTGTTCGACGGC<br>AAAAAGATCACTGTAACAGGGACCCTGTG<br>GAACGGCAACAAAATTATCGACGAGCGCC<br>TGATCAACCCCGACGGCTCCCTGCTGTTC<br>CGAGTAACCATCAACGGAGTGACCGGCT<br>GGCGGCTGTGCGAACGCATTCTGGCGGC<br>TT |
| pTKS_L0_027<br>*Firefly* | Coding Sequence | The coding sequence of Firefly luciferase (Kocaoglan *et al.*, 2024) was | AATGGAAGATGCCAAAAACATAAAGAAAG<br>GCCCGGCGCCATTCTATCCGCTGGAAGAT<br>GGAACCGCTGGAGAGCAACTGCATAAGG<br>CTATGAAGAGATACGCCCTGGTTCCTGGA |

| | | | |
|---|---|---|---|
| | | codon-optimised for *A. thaliana* with the IDT tool. Intron 3 of the *A. thaliana* RPL23A2 gene was inserted. | ACAATTGCTTTTACAGATGCACATATCGAG<br>GTGGACATCACTTACGCTGAGTACTTCGA<br>AATGTCCGTTCGGTTGGCAGAAGCTATGA<br>AACGATATGGGCTGAATACAAATCACAGAA<br>TCGTCGTATGCAGTGAAAACTCTCTTCAAT<br>TCTTTATGCCGGTGTTGGGCGCGTTATTTA<br>TCGGAGTTGCAGTTGCGCCCGCGAACGA<br>CATTTATAATGAACGTGAATTGCTCAACAG<br>TATGGGCATTTCGCAGCCTACCGTGGTGT<br>TCGTTTCCAAAAAGGGGTTGCAAAAAATT<br>TTGAACGTGCAAAAAAAGCTCCCAATCAT<br>CCAAAAAATTATTATCATGGATTCTAAAACG<br>GATTACCAGGTAAACACTAAAACTTCACTG<br>AGATATGGGTTTATGTAAACATGGAGTGAT<br>GAGTGTATGTTTGTATGCAGGGATTTCAGT<br>CGATGTACACGTTCGTCACATCTCATCTAC<br>CTCCCGGTTTTAATGAATACGATTTTGTGC<br>CAGAGTCCTTCGATAGGGACAAGACAATT<br>GCACTGATCATGAACTCCTCTGGATCTACT<br>GGTCTGCCTAAAGGTGTCGCTCTGCCTCA<br>TAGAACTGCCTGCGTGAGATTCTCGCATG<br>CCAGAGATCCTATTTTTGGCAATCAAATCA<br>TTCCGGATACTGCGATTTTAAGTGTTGTTC<br>CATTCCATCACGGTTTTGGAATGTTTACTA<br>CACTCGGATATTTGATATGTGGATTTCGAG<br>TCGTCTTAATGTATAGATTTGAAGAAGAGT<br>TGTTTCTGAGGAGCCTTCAGGATTACAAG<br>ATTCAAAGTGCGCTGCTGGTGCCAACCCT<br>ATTCTCCTTCTTCGCCAAAAGCACTCTGAT<br>TGACAAATACGATTTATCTAATTTACACGAA<br>ATTGCTTCTGGTGGCGCTCCCCTCTCTAA<br>GGAAGTCGGGGAAGCGGTTGCCAAGAG<br>GTTCCATCTGCCAGGTATCAGGCAAGGAT<br>ATGGGCTCACTGAGACTACATCAGCTATT<br>CTGATTACACCCGAGGGGGATGATAAACC<br>GGGCGCGGTCGGTAAAGTTGTTCCATTTT<br>TTGAAGCGAAGGTTGTGGATCTGGATACC<br>GGGAAAACGCTGGGCGTTAATCAAAGAG<br>GCGAACTGTGTGTGAGAGGTCCTATGATT<br>ATGTCCGGTTATGTAAACAATCCGGAAGC<br>GACCAACGCCTTGATTGACAAGGATGGAT<br>GGCTACATTCTGGAGACATAGCTTACTGG<br>GACGAGGACGAACACTTCTTCATCGTTGA<br>CCGCCTGAAGTCTCTGATTAAGTACAAAG<br>GCTATCAGGTGGCTCCCGCTGAATTGGAA<br>TCCATCTTGCTCCAACACCCCAACATCTT<br>CGACGCTGGTGTCGCAGGTTTGCCCGAC<br>GATGACGCCGGTGAACTTCCCGCCGCCG<br>TTGTTGTTTTGGAGCACGGAAAGACGATG<br>ACGGAAAAAGAGATCGTGGATTACGTCGC |

| | | | |
|---|---|---|---|
| | | | CAGTCAAGTAACAACCGCGAAAAAGTTGC<br>GCGGAGGAGTTGTGTTTGTGGACGAAGT<br>ACCGAAAGGTCTTACCGGAAAACTCGACG<br>CAAGAAAAATCAGAGAGATCCTCATAAAG<br>GCCAAGAAGGGCGGAAAGATCGCCGTGG<br>CTT |
| pTKS_L0_028<br>*bar* | Coding Sequence | bialaphos resistance marker, allows for selection against glufosinate ammonium salt (Hilson *et al.*, 2004). | AATGAGCCCAGAACGACGCCCGGCCGAC<br>ATCCGCCGTGCCACCGAGGCGGACATGC<br>CGGCGGTCTGCACCATCGTCAACCACTAC<br>ATCGAGACAAGCACGGTCAACTTCCGTAC<br>CGAGCCGCAGGAACCGCAGGAGTGGAC<br>GGACGACCTCGTCCGTCTGCGGGAGCGC<br>TATCCCTGGCTCGTCGCCGAGGTGGACG<br>GCGAGGTCGCCGGCATCGCCTACGCGGG<br>TCCCTGGAAGGCACGCAACGCCTACGAC<br>TGGACGGCCGAGTCGACCGTGTACGTGT<br>CCCCCCGCCACCAGCGGACGGGACTGG<br>GCTCCACGCTCTACACCCACCTCCTGAAG<br>TCCCTGGAGGCACAGGGCTTCAAGAGCG<br>TGGTCGCTGTCATCGGGCTGCCCAACGA<br>CCCGAGCGTGCGCATGCACGAGGCGCTC<br>GGATATGCCCCCCGCGGCATGCTGCGGG<br>CGGCCGGCTTCAAGCACGGGAACTGGCA<br>TGACGTGGGTTTCTGGCAGCTGGACTTC<br>AGCCTGCCGGTGCCGCCCCGTCCGGTCC<br>TGCCCGTCACCGAAATCGCTT |
| pTKS_L0_029<br>*Nicotiana benthamiana Extensin + Nicotiana benthamiana Actin + Nicotiana tabacum RB7* | Terminator | Extensin + Actin terminators fused to RB7 matrix attachment region (Diamos and Mason, 2018) | GCTTAAAGCAGAATGCTGAGCTAAAAGAA<br>AGGCTTTTTCCATTTTCGAGAGACAATGA<br>GAAAAGAAGAAGAAGAAGAAGAAGAAGA<br>AGAAGAAGAAGAAGAAAAGAGTAAATAATA<br>AAGCCCCACAGGAGGCGAAGTTCTTGTA<br>GCTCCATGTTATCTAAGTTATTGATATTGTT<br>TGCCCTATATTTTATTTCTGTCATTGTGTAT<br>GTTTTGTTCAGTTTCGATCTCCTTGCAAAA<br>TGCAGAGATTATGAGATGAATAAACTAAGT<br>TATATTATTATACGTGTTAATATTCTCCTCCT<br>CTCTCTAGCTAGCCTTTTGTTTTCTCTTTT<br>TCTTATTTGATTTTCTTTAAATCAATCCATTT<br>TAGGAGAGGGCCAGGGAGTGATCCAGCA<br>AAACATGAAGATTAGAAGAAACTTCCCTCT<br>TTTTTTTTCCTGAAAACAATTTAACGTCGA<br>GATTTATCTCTTTTTGTAATGGAATCATTTC<br>TACAGTTATGACGACAATACAGCATTCCCA<br>GAAAGAGAAACAGAAGAAATATACAAACTT<br>TCATTTTGAGAGCAGCACCTCGTCTATTG<br>ATTGCAGATAATATGCTTCTCATTTGTATTT<br>CCTTTTGATTATTTTTGTTTCTATCCCTTTG<br>TTTGAGTCAATCTCAAATATTCGGTCATTG |

| | | | |
|---|---|---|---|
| | | | TTGGTATGAAAAATCAAGCAGTTCATGTTA<br>AGAGTCAATTTAAAATTAATATTTTTATATAG<br>AGTTGTATGTGAAATGATGTTGTGATTTGG<br>TATATATGGATAAAGAGCTTGTCAGTTCATT<br>TTGGTCTGATTTTTTTGGTATCCAAATAAG<br>AAACACAAAAGGGATATGTCCCTCTACTAT<br>CAAATATTAGTTATAAGTATTCATGTTATACT<br>ATTCGATATTTTCTACCCCAATCGTTACCTA<br>TTTAAAAGTATTTACCCCTCCATCTATCAAA<br>CCCCTGGACCCAGCTTTCCTATTACATGT<br>GGCTTCATCTTAAGCCCCCAAACCTTTTTC<br>TTATTTTTGATTTTTAAAGGCTCATCTTAAA<br>ATTTATTACTCAAATTAATACCTCTTAATAAC<br>CCACCTCAAGGACCCAGTAATTAAATATCC<br>AATTAGCTCCAGTAATTGGGGTTCATATTA<br>GCTCCAGTCTTAAATTTTAAAGGCGATGAT<br>CGTATTCCTCCACTTGGTTCATTTATACTC<br>AAAGAATACTCAATGTCTTTAGTGTTTAGA<br>TAACTTTTTGTAAATCATATAGATTGTTTTAA<br>CAAAAAACAATTCAATAGTAGATTTTCACAT<br>GAAAGTTACATAAAAATTCTTTAAAATTACT<br>TTCTCAAAAAATTGTTCCAAACATATTATCC<br>CACAATTAAACTCAATCTGTTTTTCGAAAC<br>CTAAATCAAAACCAATCCAACTACCTTATAT<br>AATATATAATCAATACATTGTAAAGAACTGC<br>ATGTTCTTTTAAATTTTGGGGGCAAAGTTA<br>TTCCGTACGTTCACACATGTACTAATAGGA<br>GGTAATAAATGATATGTGAAACAATCGAGG<br>TGTAAACAAGCTAGCATGAATTCTCGATTA<br>AAAATCCCAATTATATTTGGTCTAATTTAGT<br>TTGGTATTGAGTAAAACAAATTCGAACCAA<br>ACCAAAATATAAATATATAGTTTTTATATATAT<br>GCCTTTAAGACTTTTTATAGAATTTTCTTTA<br>AAAAATATCTAGAAATATTTGCGACTCTTCT<br>GGCATGTAATATTTCGTTAAATATGAAGTG<br>CTCCATTTTTATTAACTTTAAATAATTGGTT<br>GTACGATCACTTTCTTATCAAGTGTTACTA<br>AAATGCGTCAATCTCTTTGTTCTTCCATATT<br>CATATGTCAAAATCTATCAAAATTCTTATATA<br>TCTTTTTCGAATTTGAAGTGAAATTTCGAT<br>AATTTAAAATTAAATAGAACATATCATTATTT<br>AGGTATCATATTGATTTTTATACTTAATTACT<br>AAATTTGGTTAACTTTGAAAGTGTACATCA<br>ACGAAAAATTAGTCAAACGACTAAAATAAA<br>TAAATATCATGTGTTATTAAGAAAATTCTCC<br>TATAAGAATATTTTAATAGATCATATGTTTGT<br>AAAAAAAATTAATTTTTACTAACACATATATT<br>TACTTATCAAAAATTTGACAAAGTAAGATTA<br>AAATAATATTCATCTAACAAAAAAAAAACCA<br>GAAAATGCTGAAAACCCGGCAAAACCGAA |

| | | | |
|---|---|---|---|
| | | | CCAATCCAAACCGATATAGTTGGTTTGGTT<br>TGATTTTGATATAAACCGAACCAACTCGGT<br>CCATTTGCACCCCTAATCATAATAGCTTTAA<br>TATTTCAAGATATTATTAAGTTAACGTTGTC<br>AATATCCTGGAAATTTTGCAAAATGAATCA<br>AGCCTATATGGCTGTAATATGAATTTAAAAG<br>CAGCTCGATGTGGTGGTAATATGTAATTTA<br>CTTGATTCTAAAAAAATATCCCAAGTATTAA<br>TAATTTCTGCTAGGAAGAAGGTTAGCTACG<br>ATTTACAGCAAAGCCAGAATACAAAGAAC<br>CATAAAGTGATTGAAGCTCGAAATATACGA<br>AGGAACAAATATTTTTAAAAAAATACGCAAT<br>GACTTGGAACAAAAGAAAGTGATATATTTT<br>TTGTTCTTAAACAAGCATCCCCTCTAAAGA<br>ATGGCAGTTTTCCTTTGCATGTAACTATTAT<br>GCTCCCTTCGTTACAAAAATTTTGGACTAC<br>TATTGGGAACTTCTTCTGAAAATAGTCGCT |
| pTKS_L0_030<br>*Arabidopsis thaliana HSP18.2* | Terminator | HSP18.2 terminator (Kocaoglan et al., 2024) | GCTTAAATATGAAGATGAAGATGAAATATTT<br>GGTGTGTCAAATAAAAAGCTTGTGTGCTT<br>AAGTTTGTGTTTTTTTCTTGGCTTGTTGTG<br>TTATGAATTTGTGGCTTTTTCTAATATTAAA<br>TGAATGTAAGATCTCATTATAATGAATAAAC<br>AAATGTTTCTATAATCCATTGTGAATGTTTT<br>GTTGGATCTCTTCTGCAGCATATAACTACT<br>GTATGTGCTATGGCGCT |
| pTKS_L0_031<br>*Arabidopsis thaliana HSP18.2 + Nicotiana tabacum TM6* | Terminator | HSP18.2 terminator (Kocaoglan et al., 2024) fused to TM6 matrix attachment region (Diamos and Mason, 2018) | GCTTAAATATGAAGATGAAGATGAAATATTT<br>GGTGTGTCAAATAAAAAGCTTGTGTGCTT<br>AAGTTTGTGTTTTTTTCTTGGCTTGTTGTG<br>TTATGAATTTGTGGCTTTTTCTAATATTAAA<br>TGAATGTAAGATCTCATTATAATGAATAAAC<br>AAATGTTTCTATAATCCATTGTGAATGTTTT<br>GTTGGATCTCTTCTGCAGCATATAACTACT<br>GTATGTGCTATGGTTTGACATCCTAGGTTC<br>AATCAAATTTTACTCGCATATTGTAGACTTT<br>ATCCTTTTGTAATTGTTGCAAATTTCTTATA<br>AAATTGATTATCTATATTTTAATCAAACATAT<br>ATATACACTTCCAAATAATAAAATATAATGAC<br>AACAAAACAATCAAGCACAAAAAATGCCTA<br>TAACAAATAAAAATTACAACATACTTTTACC<br>CTGATTCAAATCTTCAAACACTATGCCAGA<br>CACCATAATCCTTCTGGATATAGGATAAAA<br>ATTTAAAGTGATTTTTTACCAATTACTATTT<br>CATAAATTGTTCAAATACAAAATATGATATTT<br>TAATTATTCCCAACTTTTTGAGCCTCCTATA<br>ACTAATCAATATAAAAAAATAATTTATCGATT<br>AAGACTAAAGCAAAAAATATTACCGATTTG<br>AGTTACAATAAAAAGTTTTATATCACGTTAT<br>GGTATTGTGAATTACTCTAACTTCCTAGTT |

| | | | |
| --- | --- | --- | --- |
| | | | CTTGGGTTCTAGCTTTTCTTGGCTCTCTGAATCTTCAAAACCTATATTTGATAAAGCCATAACATACACTAATGCTCCCATGCAAAGTGCTTCTAAAACTCCTTAACTTGGTCTACGGTAAAATTTCTTCTAAAACAAAAGCGACTATCAACTTCTAATCGTTGAACAAATAATTCATCTCCAATAAAGGATTTTAACAATAAATATGAAATAAGAAGTCTATTTCTAGTTAAATAACCAACAATATCCCAAACATTTATGAAATCAATATATGACTGCATTACAATTTGATCCCAAAATGCAAAAATAAAATTGCATCTCTATTATAGAGTAAAAATAATGCATCATCAATTACTAACCGATTTTACTAACACGAGAATCTAATTCTCTTCCACAAAGTAAAACTCAATGTCACCGTCAATTATTTAAGAATTTGAATTATATTCCAACAACTGAGTAAGAAACTATATAATTGTGGGGGGAGGGGGGGCCAACCCTAAAAGTTTACTTCTCATAAAAGGCTATTAGAAAGGAAAGGATACATAAAAAGAAGAGCAAAGAGAGATCGGAGAAGAGAGAAAAAGTATATGAATTTATTAGAAGTACTTTTACTTATTAGAGGTAAGAGAGTTCTAGACTGATTTGGATACCATATTAGAGTTATTACCGATATAAAAATCCTTGGTTATGTTAATTAAATTTCTAAATATTAGGACGCT |
| pTKS_L0_032<br>*Arabidopsis thaliana FAD2* | Terminator | FAD2 terminator (Kocaoglan *et al.*, 2024) | GCTTAAGGATGATGGTGAAGAAATTGTCGACCTTTCTCTTGTCTGTTTGTCTTTTGTTAAAGAAGCTATGCTTCGTTTTAATAATCTTATTGTCCATTTTGTTGTGTTATGACATTTTGGCTGCTCATTATGTTATGTGGGAAGTTAGTGTTCAAATGTTTTGTGTCGGTATTGTTCTTCTCATCGCTGTTTTGTTGGGATCGTAGAAATGTGACCTTCGGACAGTAAAACTCTTGCGCT |
| pTKS_L0_033<br>*Taraxacum kok-saghyz ALDH10* | Terminator | This study | GCTTAAGACAGAAAGCCAGAGTCCGGTGACATGTTTTTTTAATGTTATGAGGTTAACTATAAAAACTTAGTACACTTGGAGTTTAATTATATCTCAAGTAATGACAGCAATAAAGTATGGGTTATTATTATTAATATATGGTGTGTTGGTAGTATTATATAACTATGTTGATTTTAGCCTTTTACCTTATATAATCAAAACATTACATTTATAGGTCTTTGCACTTTGTGGGTAATCATTTATAGTTCTTATATTTACAGAATTACAGTCCATTAGATTACGTTTTTGCTAAACATTATACTCTAGACAAGAGTTTAAACACTACATGTGGAATCAATAAATTATCTTGCACTTTAATACATCCAACTACCACGCT |
| pTKS_L0_034 | Terminator | This study | GCTTAATTTGTTTTTTTTGTTGACTTTTTGT |

| | | | |
| --- | --- | --- | --- |
| *Taraxacum kok-saghyz ATPsyn* | | | TGCAAAAGCCTGGACGGTGACGAAATAAA<br>AATTTTAAAAAATAATTTGGGATTTCTCATC<br>AGTAGGGGCAAATTTGTCCTTTTGGAGTT<br>GAGTTTATCTTGGTTTTTCTTATTGTTGTAA<br>TGAATGGCTTTATTGTTATATACTGGATTAT<br>GCTGGGAGTGGCGTGGTGTGGTTTATATA<br>TGAGTTTTAGTAACTTAATGCATTAAAACT<br>GCTTAATACAATAAGTCCACGTATTTTCCAT<br>TACCTGCAACTTAATACATATTTGATCCATT<br>TTATTACCCCTTTCGTTTTTCAAATGTCTTG<br>ATTTTTTCCAACGCCACTAAACGATTTAAG<br>AATCCATTAGTATTCAAAGTACTTGAAGTG<br>ATTAGGCTTTAAATGAATCAAAAGTCTTTAA<br>ATAATTAGAGATTATCGCT |
| pTKS_L0_035<br>*Taraxacum kok-saghyz CUL1* | Terminator | This study | GCTTAAGGAATACTAAACAATAATCCAAAC<br>GTGAGCCCTGGAATTGACCTAACCGTCAC<br>CGTGTTGACCACCGGCTTCTGGCCCAGC<br>TACAAATCCTTCGACCTAAACCTCCCCGC<br>AGAAATGGTCAAATGTGTCGAAGTTTTCC<br>GGGAATTTTACCAAACAAAAACAAAGCATA<br>GGAAACTCACATGGATATATTCACTAGGCA<br>CCTGTAACATAAACGGAAAATTCGATCCGA<br>AAACCATGGAACTCATAGTCACAACCTAC<br>CAAGCATCCGCTTTATTATTATTCAACACAT<br>CTGACCGATTAAGCTACCATGAAATCATGA<br>CTCAGTTGAACTTATCGGACGATGATGTC<br>ATCCGGCTACTTCATTCTCTTTCATGTGCG<br>AAATACAAAATTCTTTTAAAGGAGCCAAAT<br>ACCAAAACCATCTCCCCCACAGACTCCTT<br>TGAGTTTAACTCAAAGTTTACGGATAAAAT<br>GAGGAGGATCAAGGTATTTGGCGGATTAT<br>TTATTTATAATGTTTTGGAAGGAAGAAAGA<br>AATGAATGAGGAGTATTATGTGCAGATTCC<br>TTTACCACCAGTGGACGAGAAGAAGAAG<br>GTGATTGAGGATGTGGACAAAGACAGAC<br>GGTACGCGATTGATGCTTCGATTGTGCGC<br>ATAATGAAGAGCAGAAAGGTGCTTGGATA<br>CCAGCAGTTGGTTATGGAGTGTGTTGAAC<br>AGCTGGGCCGTATGTTTAAGGTAAATAAAA<br>TCAAATCTTTTTACAAATTATAACGCCAACA<br>TGCTTACCATTTGTTAACTGTGCAGCCTGA<br>TGTAAAGGCGATCAAGAAGCGGATTGAAG<br>ATCTTATTACTCGGGATTATCTTGAAAGAG<br>ATAAAGAAAACCCTAACTTGTTCAAGTACT<br>TGGCGTGATTCCTTTCCCATTATTAGATCC<br>AAAGCATGAAAGTTGAAGATGTTTGAGTG<br>TCTGTTTTGGATTTAATGATTGATATGTCTC<br>TCTTTTTTTTTTTGTTCCTTCTAACCTAAAA<br>AAAAGCCAATATCTTGTCCCTGTGGATATT |

| | | | |
|---|---|---|---|
| | | | GTAATATTCTCAGTTGTGTTTACATTTTAGTTTACAAATTAGACAGATTTGGGTTTTCTTGTGTACTTTAATCGCT |
| pTKS_L0_036 *Taraxacum kok-saghyz EIF2S3* | Terminator | This study | GCTTAATAAAGAATACATACATTTGGGATTGTTTTTTCTCCATTTTTGCCTGTTGTTTTTTTGCTTTACTACTTGGGTCTATTTGGTTTAGCTTTTGGTAGAATATTTGTCATGTGTAACACACAACTTTGGATGGTGTTTGAAGGGAGGATCATAAGACATGGTTGTGCTTTTTCCTTTTTTATTCTTGCTCTTGCTCTTTTATATTTATTATCTTGTACTTTATCATGAAACGTAATGAAGCAATAAAGTTGATTACATTAAGAGTTAAGAAAGTCTTTTGCTTCATAAAAAAGTTACGAATTAGTTGTACTATGTCTAACTTGTGTAAGATGCTAAATAATAACTCAGAACATCAAAGTTTGATATAAATAGTTGAACAATCGAAGGAAAACAAATGTGCATCAACGCT |
| pTKS_L0_037 *Taraxacum kok-saghyz EIF3B* | Terminator | This study | GCTTAATGGGACTATTTGAGAGTTTATTTATTTTTGGCTTTTGATTTTTGAGACATGGTTGAGAAGACTTTTGAGTTCTTTTTTTGTTGGTTTGTTTGTTTAAGATGTTTCAACAATAACGGTTATTAGAGCCATCTTCAATGTCATGACCTCTCGTTATTGTTACAATATGTTTTCTTTATCAAAAACTGGGTGTCTCCTAACTATTAGAAAAGGTTTGTATCACGGTGTTCTAAATGATGGTTTCCTCAAACCTTGAGTAGGTGAAGCCTAGGGAGCTTTTTCTATAGTGGTAGCTGATAACCGTAAATAATTTTTTTTGTCCAAGGTTTTGGTTTCGAGTTTGATAAGAAGCTCTACTCTTTCACTTTCTCATGGATTTTTTTTCGCT |
| pTKS_L0_038 *Taraxacum kok-saghyz LUL2* | Terminator | This study | GCTTAATTAATCACCGTTACCGTTAACTATTAACCGTAATCATATTACGTGTAATGATGTTCTGTTTTTTTTATAAAACATATATATGTGTATGTTTGAGTTATATCGAAATATTGATTGGTGTTTTATGTTTTGTGTGGCAAGTTAAGATATTTAAGTTGGGAAAAAACTTTAGATATTTAGATTTATTTATTTCTATTGGTGAAAAGGCACATGTTTCTATTTTGGATTGCATTTTTAGCATGTTTTTAGTGGGAAGGTACACCTTTTTGGTAGTGGGTGTGCTATGGATTTGGGTAGGGGATAAATTAGATGAGAGTGATGGGTTTTAGAAGAGATTTAAAGTTAATTATTAGTTAGAAAACAAAATTTAGATTGTGTAGTCGCT |
| pTKS_L0_039 *Taraxacum kok-saghyz PGM* | Terminator | This study | GCTTAAATATACAAATGACATGACATGATGATGGTTGATGTCTACAACACAAGCGTATATGTATTTTTCGTGTTTTTGTAGTAGTAAGTAA |

| | | | |
|---|---|---|---|
| | | | TAAACTTAGGTTTATGTGGTGTTGTTAGTTTCAGAGGCATTGCTGTTGTTGAATGCTTTATCATTTACTTACTGTGTTTTCTTTTCTTGTGGTTAATAATTCAGTTGTATGTTGAGAACTTCTTTTAAACATTTACGGCTTGTTCATAATGAGCGTGATCCTAGTTTTTTGTATTTATTTCTGTTTTATGTCTTATTTAAATAATCAGCGTCAATGCGTCATCCTAGATTTTTTTTACTTAAATTCAACATCAAAGTCTCAGTTTGGCTCCATTTAGTCAATGAAGATCTTATTTAAATAATCAGCGTCATCCTAGCTAACAATATGTTTGTTGATTTCCGAGTCTTAAAAAAATTTAACTTTTTTATTCTCTCGCT |
| pTKS_L0_040<br>*Taraxacum kok-saghyz PSMB6* | Terminator | This study | GCTTAAAAGCTTGTATGGAATTGGAATGCAGTTGAGCGTTTTCGTTTGGTAGTGTAATTGTTTCATGCCAATGTACCTTTCGACTTTTTATTTGACACAAACTTATTACTATAAACTTTTTTTATGATTGGCCTTGCTCTTTCTTATTTTTTTAACTTAAAATTTATTCGGTTCTCATGTTTATCAACTGTCTAATTTGTCATTTTTAGAAAGATTTTAATTGACTACCATTGTTTAAAAGAAATGTATTATAATAGAAAAAGTTAAAAGTATGATTTCCCCATAGCTATTTAGGGCCGCAACGCAATATGGCTTTTTGCTCTCCAGAAAGTCTAATTGGAGGTGCTTATAAGTTATATATGAAGGCGCT |
| pTKS_L0_041<br>*Taraxacum kok-saghyz PTI1* | Terminator | This study | GCTTAATTTGATTGGTGGAGGGGTTTGGTTGGTTGGTTATATACACGCGCATATATAATATAGTGTTTTTCTTTGGATTATTTTTTGGCTTTGAGGACATGGATTGGATTGGATTTGGATGGGTGTGGACTTGTGTTACATAGCTTAGCTTTGCTTTATTCGAGATTTGTTTAATAATGGAAACATGGTTTGATGGTGATTCAAGTAATTTACTGTTTTTTCTTTTGTTACACACATTTCATGGTGTTATCTTTTCGCAACTAACCATTATATGTTACATTTTATGGTGTTATAATGGTGTTACACACATTATATGTTCAAAAGAAAGATGACTCTTTTCCGGTATTTTTTTTTTTCTGTTTTATTCGTTTTGGGAGTCTTAATCTTTATTTCATATTGCGTGAAGTAAAAAAGATGGTCATTTGTATGATCAGCGGTAAAGAAAACAGCTCGAATAAATGTGTGTTTTGAAAATTTTTACCTACAATGAAACCGCT |
| pTKS_L0_042<br>*Taraxacum kok-saghyz RPL28* | Terminator | This study | GCTTAAAGAAATGTAATAGTGCTTTTGTGAGCTCAGTTATTTTCCATAGTATTTTCAAGTTTAGACTCCTAAAATTATCTTTGTTTTGGTTCTTTTTGTTTTACATCTTAATGATGAGAGTGT |

| | | | |
|---|---|---|---|
| | | | ACTAGATTTTGATTTGGTTATTTGGGTTAA<br>CAAGGTTGCTTTGATATCTTGTGGCTTAAT<br>TTTGACTTTTACCTATTCTGCTATTGTTTAA<br>TTTGTATTGTTCAGTATTAAGTGACTTAATC<br>AAAAGTGATTAATAGATTAGGAAGGCTAGT<br>TGGTACGTTCTACAAACAAAACCCTACCTT<br>TGCTATTTACAGAAAACTAACCACCTGTTT<br>CTCAAGTTTAGTTAAGGTAAAGAAACATTA<br>AGGTTTAGGAATATATCGACGCT |
| pTKS_L0_043<br>*Taraxacum kok-saghyz RPL31* | Terminator | This study | GCTTAATTTATTTATCTTGAAATATGTTTTTA<br>TTTTTGAGTTTCGGTTTTGATATTTGGTAC<br>GCTTTGTTATGATTGTAGGGTTTATGTTATT<br>TTGAAATTTTAAACTTTATATGTGATGGAAA<br>ATTTTCGTACTTGTTTGCTTTCTGCTTCTG<br>TTAGTGTGACAAATTCTGTCCTGTTTATTT<br>CATAAACATTGGTTAGAAATTTTTATGTGCA<br>CAAAATCTTAGAAAGATTTATTTGTTAAATC<br>AGTTGATGGCTTGTTTTTTTTTGTTTAGATT<br>TGTTATTTTTTAGAGGCTAAGCTGTGGAAT<br>GGTTATTTTTTGCTCTTCAGCTGGAAGGG<br>ACAAAGTTCGCT |
| pTKS_L0_044<br>*Taraxacum kok-saghyz RPL35A* | Terminator | This study | GCTTAAGGTATCCTTTATATCTGTTTTATCT<br>ATTCGTGTTCATTATTCTTTCAATCCTGTTT<br>ATGAATGGAATTTACTGCATATAGTTTATTA<br>GTTATCCCCCAAATATACAAGAAACATTTG<br>TTCATTGTGTTTGCAATTACAATGTTTGCTT<br>GAAGTAATAAATAACCTAAATTCATTTTAAT<br>CTTATGTGTGCGTGCAGGATAAATCGAGA<br>GTAGTATGGAGGATGTAATCGTTTCTGTTT<br>TTTTGTAGTAGTTTTGTTTTGGACGATTTG<br>TGATGGGAAAAAGATTTTATTTTTACATGG<br>GACATGTGTAGAACATTCAAGTGTCTTGTT<br>CCTCATCTGAAAAAAATGCAAGATCACATG<br>TTCTGATTATTTTATTATAACTTGATATGCAT<br>GGAATGATCAATTGCAGTTTGATTTAGTAT<br>CTGATTTAAGGCTAACATCTTGGTTTCTAT<br>CATTTAATTGTCTTTGTTATTGTTGAAAAAT<br>TTACCAATATTGGGTTTTTGTATCAATAAAA<br>GTTTAAATGCTACCCAAATAAATTTTTAAAG<br>CTTATATTTATGTTATTCGCT |
| pTKS_L0_045<br>*Taraxacum kok-saghyz RPSA* | Terminator | This study | GCTTAACTGCACCAATTGCTGGTGCACCT<br>GTGGCCGCGGTGCCACTGGATGGACTGG<br>TGCTGATGGTAAGGATTTATAAATCAGATT<br>TAGTTTTGTTTATAAATGGATAATGAGGTTG<br>GTTTTTATGTTTTTTTTTGGTTGGGTTTTTA<br>GCTCCGGTTGCTGGCGGTGATGGGTGGG<br>AGGCGGTTGCTGGTCCACCGCAAGCGGA |

| | | | |
| --- | --- | --- | --- |
| | | | AGGTGGTGCTGCTGCTGCCACTGGTTGG<br>GAATGAAATGGCGTTGTGTCTTTGGGTCT<br>AAACTTTACTTTTTTGTTCTTGTTTGAAACT<br>AAGTATGTTGGAACTAGTTTTTGATGAGTA<br>TTTTATAAATTTTTGAAGATTTTGGTATCATA<br>GTGTTTAATTTTATCTCTTGGATATTGTTGA<br>AGTTGATTAGTTATTAAACAGTCAAAATGG<br>TTGCTGCTTTGTTGTTTTGTTGGCGTGATA<br>CGGTTTTGTTGTTTTAGATGTGTTTAGAGG<br>TGTTGCTTTGCTCTTTATATTTTTATTTTAAA<br>ATACAATTAGACAAAAACTAGTCATCGTGT<br>TCCGTTTTTATTTTTTTTTGGAACCGGCTAT<br>ATATAAAATCACTGCCTAAAAAAGGAAAAG<br>GCAGGGAAAGCAGAAACGCT |
| pTKS_L0_046<br>*Taraxacum kok-saghyz VPS4* | Terminator | This study | GCTTAATTTAATGAGAAAAAAAAAAGTGAT<br>TCATGTGGAAATGTATTTTAATATAATACTT<br>GATGTTGGATTTTTTTTTATACAAGTTTGAG<br>CCTGTTCAAGCTTTTTATTTCAGGTCAGAA<br>ACCGTCATCCTGTTTTTCCTTCCTTATCAA<br>CGAATTCAAAATCCAAGTGTGATTAACTTT<br>TTATATTGTTTATCTTCTTTTTTTGATGCAAA<br>AATGCGGGTTTTCAAAAATAAAACGATTGA<br>GAGATTAAGATCATTCAATACTAAATGATTT<br>TGATATATGCTAAATCTCCATCATAAGCTTC<br>AATTTTTTGTAAATCCATACACAACTTTTTG<br>TTGTTTTAATTATAAATTCAATAATGGGTCG<br>TTTCAGTGAACGCT |
| pME_G_0_6_003<br>3C1SR | 3' Connector | Used in lvl1 cloning; allows for lvl2 assembly | CGCTTGTTGGAGACGAGAC |
| pME_G_0_6_027<br>3C7SF | 3' Connector | Used in lvl1 cloning; allows for lvl2 assembly | CGCTAGACGGAGACGAGAC |
| pTKS_L0_047<br>Carb/ColE1_pVS_C58 | Backbone | Backbone for lvl1 assembly, Carbenicillin resistance - pMB1/pUC origin of replication (*E. coli*) - pVS1 OriV (*A. tumefaciens)* - C58 borders | AACATGAGACCAGAGAAAGTGAAACGTG<br>ATTTCATGCGTCATTTTGAACATTTTGTAAA<br>TCTTATTTAATAATGTGTGCGGCAATTCAC<br>ATTTAATTTATGAATGTTTTCTTAACATCGC<br>GGCAACTCAAGAAACGGCAGGTTCGGAT<br>CTTAGCTACTAGAGAAAGAGGAGAAATAC<br>TAGATGCGTAAAGGCGAAGCAGTGATCAA<br>AGAATTTATGCGCTTCAAAGTTCACATGGA<br>AGGTTCTATGAACGGCCACGAATTTGAAA<br>TTGAAGGTGAAGGCGAAGGTCGTCCATAC<br>GAAGGTACTCAAACCGCAAAACTGAAAGT<br>TACCAAAGGTGGTCCACTGCCATTTTCTT<br>GGGATATTCTGTCTCCACAATTTATGTACG |

| | | | |
|---|---|---|---|
| | | | GTTCTCGTGCATTTATCAAACACCCAGCA<br>GATATTCCAGACTACTACAAACAATCTTTT<br>CCGGAAGGTTTCAAATGGGAACGTGTTAT<br>GAATTTTGAAGATGGTGGTGCAGTTACGG<br>TTACCCAAGATACCTCTCTGGAAGATGGTA<br>CTCTGATCTACAAAGTTAAACTGCGTGGTA<br>CTAACTTTCCACCAGATGGTCCAGTTATGC<br>AGAAAAAAACCATGGGTTGGGAAGCATCT<br>ACCGAACGTCTGTACCCAGAAGATGGCGT<br>TCTGAAAGGTGATATCAAAATGGCACTGC<br>GTCTGAAAGATGGCGGTCGTTACCTGGCA<br>GATTTCAAAACCACCTACAAAGCGAAAAA<br>ACCAGTTCAAATGCCAGGTGCATACAACG<br>TTGATCGTAAACTGGATATTACCAGCCACA<br>ACGAAGATTACACCGTTGTTGAACAATAC<br>GAACGTTCTGAAGGCCGTCACTCTACCG<br>GTGGTATGGATGAACTGTACAAATAACCA<br>GGCATCAAATAAAACGAAAGGCTCAGTCG<br>AAAGACTGGGCCTTTCGTTTTATCTGTTGT<br>TTGTCGGTGAACGCTCTCTACTAGAGTCA<br>CACTGGCTCACCTTCGGGTGGGCCTTTC<br>TGCGTTTATAGGTCTCAAGACTGTTTAAAC<br>TATCAGTGTTTGACAGGATATATTGGCGGG<br>TAAACCTAAGAGAAAAGAGCGTTTATTAGA<br>ATAATCGGATATTTAAAAGGGCGTGAAAAG<br>GTTTATCCGTTCGTCCATTTGTATGTGCCA<br>TCATGACCAAAATCCCTTAACGTGAGTTTT<br>CGTTCCACTGAGCGTCAGACCCCGTAGA<br>AAAGATCAAAGGATCTTCTTGAGATCCTTT<br>TTTTCTGCGCGTAATCTGCTGCTTGCAAA<br>CAAAAAAACCACCGCTACCAGCGGTGGTT<br>TGTTTGCCGGATCAAGAGCTACCAACTCT<br>TTTTCCGAAGGTAACTGGCTTCAGCAGAG<br>CGCAGATACCAAATACTGTTCTTCTAGTGT<br>AGCCGTAGTTAGGCCACCACTTCAAGAAC<br>TCTGTAGCACCGCCTACATACCTCGCTCT<br>GCTAATCCTGTTACCAGTGGCTGCTGCCA<br>GTGGCGATAAGTCGTGTCTTACCGGGTTG<br>GACTCAAGACGATAGTTACCGGATAAGGC<br>GCAGCGGTCGGGCTGAACGGGGGGTTC<br>GTGCACACAGCCCAGCTTGGAGCGAACG<br>ACCTACACCGAACTGAGATACCTACAGCG<br>TGAGCTATGAGAAAGCGCCACGCTTCCC<br>GAAGGGAGAAAGGCGGACAGGTATCCGG<br>TAAGCGGCAGGGTCGGAACAGGAGAGCG<br>CACGAGGGAGCTTCCAGGGGGAAACGCC<br>TGGTATCTTTATAGTCCTGTCGGGTTTCGC<br>CACCTCTGACTTGAGCGTCGATTTTTGTG<br>ATGCTCGTCAGGGGGGCGGAGCCTATGG<br>AAAAACGCCAGCAACGCGGCCTTTTTACG |

| | | | |
|---|---|---|---|
| | | | GTTCCTGGCCTTTTGCTGGCCTTTTGCTC<br>ACATGTTCTTTCCTGCGTTATCCCCTGATT<br>CTGTGGATAACCGTCTGAAGAAACCGAGC<br>GCCGCCGTCTAAAAAGGTGATGTGTATTT<br>GAGTAAAACAGCTTGCGTCATGCGGTCGC<br>TGCGTATATGATGCGATGAGTAAATAAACA<br>AATACGCAAGGGGAACGCATGAAGGTTAT<br>CGCTGTACTTAACCAGAAAGGCGGGTCA<br>GGCAAGACGACCATCGCAACCCATCTAGC<br>CCGCGCCCTGCAACTCGCCGGGGCCGAT<br>GTTCTGTTAGTCGATTCCGATCCCCAGGG<br>CAGTGCCCGCGATTGGGCGGCCGTGCG<br>GGAAGATCAACCGCTAACCGTTGTCGGCA<br>TCGACCGCCCGACGATTGACCGCGACGT<br>GAAGGCCATCGGCCGGCGCGACTTCGTA<br>GTGATCGACGGAGCGCCCCAGGCGGCG<br>GACTTGGCTGTGTCCGCGATCAAGGCAG<br>CCGACTTCGTGCTGATTCCGGTGCAGCC<br>AAGCCCTTACGACATATGGGCCACCGCCG<br>ACCTGGTGGAGCTGGTTAAGCAGCGCATT<br>GAGGTCACGGATGGAAGGCTACAAGCGG<br>CCTTTGTCGTGTCGCGGGCGATCAAAGG<br>CACGCGCATCGGCGGTGAGGTTGCCGAG<br>GCGCTGGCCGGGTACGAGCTGCCCATTC<br>TTGAGTCCCGTATCACGCAGCGCGTGAG<br>CTACCCAGGCACTGCCGCCGCCGGCACA<br>ACCGTTCTTGAATCAGAACCCGAGGGCG<br>ACGCTGCCCGCGAGGTCCAGGCGCTGG<br>CCGCTGAAATTAAATCAAAACTCATTTGAG<br>TTAATGAGGTAAAGAGAAAATGAGCAAAA<br>GCACAAACACGCTAAGTGCCGGCCGTCC<br>GAGCGCACGCAGCAGCAAGGCTGCAACG<br>TTGGCCAGCCTGGCAGACACGCCAGCCA<br>TGAAGCGGGTCAACTTTCAGTTGCCGGC<br>GGAGGATCACACCAAGCTGAAGATGTACG<br>CGGTACGCCAAGGCAAGACCATTACCGA<br>GCTGCTATCTGAATACATCGCGCAGCTAC<br>CAGAGTAAATGAGCAAATGAATAAATGAGT<br>AGATGAATTTTAGCGGCTAAAGGAGGCGG<br>CATGGAAAATCAAGAACAACCAGGCACCG<br>ACGCCGTGGAATGCCCCATGTGTGGAGG<br>AACGGGCGGTTGGCCAGGCGTAAGCGGC<br>TGGGTTGCCTGCCGGCCCTGCAATGGCA<br>CTGGAACCCCCAAGCCCGAGGAATCGGC<br>GTGAGCGGTCGCAAACCATCCGGCCCGG<br>TACAAATCGGCGCGGCGCTGGGTGATGA<br>CCTGGTGGAGAAGTTGAAGGCCGCGCAG<br>GCCGCCCAGCGGCAACGCATCGAGGCAG<br>AAGCACGCCCCGGTGAATCGTGGCAAGC<br>GGCCGCTGATCGAATCCGCAAAGAATCCC |

| | | | |
|---|---|---|---|
| | | | GGCAACCGCCGGCAGCCGGTGCGCCGT<br>CGATTAGGAAGCCGCCCAAGGGCGACGA<br>GCAACCAGATTTTTTCGTTCCGATGCTCTA<br>TGACGTGGGCACCCGCGATAGTCGCAGC<br>ATCATGGACGTGGCCGTTTTCCGTCTGTC<br>GAAGCGTGACCGACGAGCTGGCGAGGT<br>GATCCGCTACGAGCTTCCAGACGGGCAC<br>GTAGAGGTTTCCGCAGGGCCGGCCGGCA<br>TGGCCAGTGTGTGGGATTACGACCTGGTA<br>CTGATGGCGGTTTCCCATCTAACCGAATC<br>CATGAACCGATACCGGGAAGGGAAGGGA<br>GACAAGCCCGGCCGCGTGTTCCGTCCAC<br>ACGTTGCGGACGTACTCAAGTTCTGCCG<br>GCGAGCCGATGGCGGAAAGCAGAAAGAC<br>GACCTGGTAGAAACCTGCATTCGGTTAAA<br>CACCACGCACGTTGCCATGCAGCGTACG<br>AAGAAGGCCAAGAACGGCCGCCTGGTGA<br>CGGTATCCGAGGGTGAAGCCTTGATTAGC<br>CGCTACAAGATCGTAAAGAGCGAAACCGG<br>GCGGCCGGAGTACATCGAGATCGAGCTA<br>GCTGATTGGATGTACCGCGAGATCACAGA<br>AGGCAAGAACCCGGACGTGCTGACGGTT<br>CACCCCGATTACTTTTTGATCGATCCCGG<br>CATCGGCCGTTTTCTCTACCGCCTGGCAC<br>GCCGCGCCGCAGGCAAGGCAGAAGCCA<br>GATGGTTGTTCAAGACGATCTACGAACGC<br>AGTGGCAGCGCCGGAGAGTTCAAGAAGT<br>TCTGTTTCACCGTGCGCAAGCTGATCGGG<br>TCAAATGACCTGCCGGAGTACGATTTGAA<br>GGAGGAGGCGGGGCAGGCTGGCCCGAT<br>CCTAGTCATGCGCTACCGCAACCTGATCG<br>AGGGCGAAGCATCCGCCGGTTCCTAATGT<br>ACGGAGCAGATGCTAGGGCAAATTGCCCT<br>AGCAGGGGAAAAAGGTCGAAAAGGCCTC<br>TTTCCTGTGGATAGCACGTACATTGGGAA<br>CCCAAAGCCGTACATTGGGAACCGGAAC<br>CCGTACATTGGGAACCCAAAGCCGTACAT<br>TGGGAACCGGTCACACATGTAAGTGACTG<br>ATATAAAAGAGAAAAAAGGCGATTTTTCCG<br>CCTAAAACTCTTTAAAACTTATTAAAACTCT<br>TAAAACCCGCCTGGCCTGTGCATAACTGT<br>CTGGCCAGCGCACAGCCCAAGAGCTGCA<br>AAAAGCGCCTACCCTTCGGTCGCTGCGC<br>TCCCTACGCCCCGCCGCTTCGCGTCGGC<br>CTATCGCGGCCGCTGGCCGCTCAAAAAT<br>GGCTGGCCTACGGCCAGGCAATCTACCA<br>GGGCGCGGACAAGCCAGGTGGCACTTTT<br>CGGGGAAATGTGCGCGGAACCCCTATTT<br>GTTTATTTTTCTAAATACATTCAAATATGTAT<br>CCGCTCATGAGACAATAACCCTGATAAATG |

| | | | |
|---|---|---|---|
| | | | CTTCAATAATATTGAAAAAGGAAGAGTATG<br>AGTATTCAACATTTCCGTGTCGCCCTTATT<br>CCCTTTTTTGCGGCATTTTGCCTTCCTGTT<br>TTTGCTCACCCAGAAACGCTGGTGAAAGT<br>AAAAGATGCTGAAGATCAGTTGGGTGCAC<br>GAGTGGGTTACATCGAACTGGATCTCAAC<br>AGCGGTAAGATCCTTGAGAGTTTTCGCCC<br>CGAAGAACGTTTTCCAATGATGAGCACTT<br>TTAAAGTTCTGCTATGTGGCGCGGTATTAT<br>CCCGTATTGACGCCGGGCAAGAGCAACT<br>CGGTCGCCGCATACACTATTCTCAGAATG<br>ACTTGGTTGAGTACTCACCAGTCACAGAA<br>AAGCATCTTACGGATGGCATGACAGTAAG<br>AGAATTATGCAGTGCTGCCATAACCATGA<br>GTGATAACACTGCGGCCAACTTACTTCTG<br>ACAACGATCGGAGGACCGAAGGAGCTAA<br>CCGCTTTTTTGCACAACATGGGGGATCAT<br>GTAACTCGCCTTGATCGTTGGGAACCGGA<br>GCTGAATGAAGCCATACCAAACGACGAGC<br>GTGACACCACGATGCCTGTAGCAATGGCA<br>ACAACGTTGCGCAAACTATTAACTGGCGA<br>ACTACTTACTCTAGCTTCCCGGCAACAATT<br>AATAGACTGGATGGAGGCGGATAAAGTTG<br>CAGGACCACTTCTGCGCTCGGCCCTTCC<br>GGCTGGCTGGTTTATTGCTGATAAATCTG<br>GAGCCGGTGAGCGTGGGTCCCGCGGTAT<br>CATTGCAGCACTGGGGCCAGATGGTAAG<br>CCCTCCCGTATCGTAGTTATCTACACGAC<br>GGGGAGTCAGGCAACTATGGATGAACGA<br>AATAGACAGATCGCTGAGATAGGTGCCTC<br>ACTGATTAAGCATTGGTAACTGTCAGACCA<br>AGTTTACTCATATATACTTTAGATTGATTTAA<br>AACTTCATTTTTAATTTAAAAGGATCTAGGT<br>GAAGATCCTTTTTGATAATCTGATGGGCTG<br>CCTGTATCGAGTGGTGATTTTGTGCCGAG<br>CTGCCGGTCGGGGAGCTGTTGGCTGGCT<br>GGTGGCAGGATATATTGTGGTGTAAACAA<br>ATTGACGCTTAGACAACTTAATAACACATT<br>GCGGACGTTTTTAATGTACTGGGGT |
| pTKS_L1_001<br>Kan/ColE1_pVS_C58 | Backbone | Backbone for lvl2 assembly; Kanamycin resistance - pMB1/pUC (*E. coli*) - pVS1 OriV (*A. tumefaciens)* - C58 borders | AACATGAGACGAGAGAAAGTGAAACGTG<br>ATTTCATGCGTCATTTTGAACATTTTGTAAA<br>TCTTATTTAATAATGTGTGCGGCAATTCAC<br>ATTTAATTTATGAATGTTTTCTTAACATCGC<br>GGCAACTCAAGAAACGGCAGGTTCGGAT<br>CTTAGCTACTAGAGAAAGAGGAGAAATAC<br>TAGATGCGTAAAGGCGAAGCAGTGATCAA<br>AGAATTTATGCGCTTCAAAGTTCACATGGA<br>AGGTTCTATGAACGGCCACGAATTTGAAA<br>TTGAAGGTGAAGGCGAAGGTCGTCCATAC |

| | | | |
|---|---|---|---|
| | | | GAAGGTACTCAAACCGCAAAACTGAAAGT<br>TACCAAAGGTGGTCCACTGCCATTTTCTT<br>GGGATATTCTGTCTCCACAATTTATGTACG<br>GTTCTCGTGCATTTATCAAACACCCAGCA<br>GATATTCCAGACTACTACAAACAATCTTTT<br>CCGGAAGGTTTCAAATGGGAACGTGTTAT<br>GAATTTTGAAGATGGTGGTGCAGTTACGG<br>TTACCCAAGATACCTCTCTGGAAGATGGTA<br>CTCTGATCTACAAAGTTAAACTGCGTGGTA<br>CTAACTTTCCACCAGATGGTCCAGTTATGC<br>AGAAAAAAACCATGGGTTGGGAAGCATCT<br>ACCGAACGTCTGTACCCAGAAGATGGCGT<br>TCTGAAAGGTGATATCAAAATGGCACTGC<br>GTCTGAAAGATGGCGGTCGTTACCTGGCA<br>GATTTCAAAACCACCTACAAAGCGAAAAA<br>ACCAGTTCAAATGCCAGGTGCATACAACG<br>TTGATCGTAAACTGGATATTACCAGCCACA<br>ACGAAGATTACACCGTTGTTGAACAATAC<br>GAACGTTCTGAAGGCCGTCACTCTACCG<br>GTGGTATGGATGAACTGTACAAATAACCA<br>GGCATCAAATAAAACGAAAGGCTCAGTCG<br>AAAGACTGGGCCTTTCGTTTTATCTGTTGT<br>TTGTCGGTGAACGCTCTCTACTAGAGTCA<br>CACTGGCTCACCTTCGGGTGGGCCTTTC<br>TGCGTTTATACGTCTCAAGACTGTTTAAAC<br>TATCAGTGTTTGACAGGATATATTGGCGGG<br>TAAACCTAAGAGAAAAGAGCGTTTATTAGA<br>ATAATCGGATATTTAAAAGGGCGTGAAAAG<br>GTTTATCCGTTCGTCCATTTGTATGTGCCA<br>TCATGACCAAAATCCCTTAACGTGAGTTTT<br>CGTTCCACTGAGCGTCAGACCCCGTAGA<br>AAAGATCAAAGGATCTTCTTGAGATCCTTT<br>TTTTCTGCGCGTAATCTGCTGCTTGCAAA<br>CAAAAAAACCACCGCTACCAGCGGTGGTT<br>TGTTTGCCGGATCAAGAGCTACCAACTCT<br>TTTTCCGAAGGTAACTGGCTTCAGCAGAG<br>CGCAGATACCAAATACTGTTCTTCTAGTGT<br>AGCCGTAGTTAGGCCACCACTTCAAGAAC<br>TCTGTAGCACCGCCTACATACCTCGCTCT<br>GCTAATCCTGTTACCAGTGGCTGCTGCCA<br>GTGGCGATAAGTCGTGTCTTACCGGGTTG<br>GACTCAAGACGATAGTTACCGGATAAGGC<br>GCAGCGGTCGGGCTGAACGGGGGGTTC<br>GTGCACACAGCCCAGCTTGGAGCGAACG<br>ACCTACACCGAACTGAGATACCTACAGCG<br>TGAGCTATGAGAAAGCGCCACGCTTCCC<br>GAAGGGAGAAAGGCGGACAGGTATCCGG<br>TAAGCGGCAGGGTCGGAACAGGAGAGCG<br>CACGAGGGAGCTTCCAGGGGGAAACGCC<br>TGGTATCTTTATAGTCCTGTCGGGTTTCGC |

| | | | |
|---|---|---|---|
| | | | CACCTCTGACTTGAGCGTCGATTTTTGTG<br>ATGCTCGTCAGGGGGGCGGAGCCTATGG<br>AAAAACGCCAGCAACGCGGCCTTTTTACG<br>GTTCCTGGCCTTTTGCTGGCCTTTTGCTC<br>ACATGTTCTTTCCTGCGTTATCCCCTGATT<br>CTGTGGATAACCGTCTGAAGAAACCGAGC<br>GCCGCCGTCTAAAAAGGTGATGTGTATTT<br>GAGTAAAACAGCTTGCGTCATGCGGTCGC<br>TGCGTATATGATGCGATGAGTAAATAAACA<br>AATACGCAAGGGGAACGCATGAAGGTTAT<br>CGCTGTACTTAACCAGAAAGGCGGGTCA<br>GGCAAGACGACCATCGCAACCCATCTAGC<br>CCGCGCCCTGCAACTCGCCGGGGCCGAT<br>GTTCTGTTAGTCGATTCCGATCCCCAGGG<br>CAGTGCCCGCGATTGGGCGGCCGTGCG<br>GGAAGATCAACCGCTAACCGTTGTCGGCA<br>TCGACCGCCCGACGATTGACCGCGACGT<br>GAAGGCCATCGGCCGGCGCGACTTCGTA<br>GTGATCGACGGAGCGCCCCAGGCGGCG<br>GACTTGGCTGTGTCCGCGATCAAGGCAG<br>CCGACTTCGTGCTGATTCCGGTGCAGCC<br>AAGCCCTTACGACATATGGGCCACCGCCG<br>ACCTGGTGGAGCTGGTTAAGCAGCGCATT<br>GAGGTCACGGATGGAAGGCTACAAGCGG<br>CCTTTGTCGTGTCGCGGGCGATCAAAGG<br>CACGCGCATCGGCGGTGAGGTTGCCGAG<br>GCGCTGGCCGGGTACGAGCTGCCCATTC<br>TTGAGTCCCGTATCACGCAGCGCGTGAG<br>CTACCCAGGCACTGCCGCCGCCGGCACA<br>ACCGTTCTTGAATCAGAACCCGAGGGCG<br>ACGCTGCCCGCGAGGTCCAGGCGCTGG<br>CCGCTGAAATTAAATCAAAACTCATTTGAG<br>TTAATGAGGTAAAGAGAAAATGAGCAAAA<br>GCACAAACACGCTAAGTGCCGGCCGTCC<br>GAGCGCACGCAGCAGCAAGGCTGCAACG<br>TTGGCCAGCCTGGCAGACACGCCAGCCA<br>TGAAGCGGGTCAACTTTCAGTTGCCGGC<br>GGAGGATCACACCAAGCTGAAGATGTACG<br>CGGTACGCCAAGGCAAGACCATTACCGA<br>GCTGCTATCTGAATACATCGCGCAGCTAC<br>CAGAGTAAATGAGCAAATGAATAAATGAGT<br>AGATGAATTTTAGCGGCTAAAGGAGGCGG<br>CATGGAAAATCAAGAACAACCAGGCACCG<br>ACGCCGTGGAATGCCCCATGTGTGGAGG<br>AACGGGCGGTTGGCCAGGCGTAAGCGGC<br>TGGGTTGCCTGCCGGCCCTGCAATGGCA<br>CTGGAACCCCCAAGCCCGAGGAATCGGC<br>GTGAGCGGTCGCAAACCATCCGGCCCGG<br>TACAAATCGGCGCGGCGCTGGGTGATGA<br>CCTGGTGGAGAAGTTGAAGGCCGCGCAG |

| | | | |
|---|---|---|---|
| | | | GCCGCCCAGCGGCAACGCATCGAGGCAG<br>AAGCACGCCCCGGTGAATCGTGGCAAGC<br>GGCCGCTGATCGAATCCGCAAAGAATCCC<br>GGCAACCGCCGGCAGCCGGTGCGCCGT<br>CGATTAGGAAGCCGCCCAAGGGCGACGA<br>GCAACCAGATTTTTTCGTTCCGATGCTCTA<br>TGACGTGGGCACCCGCGATAGTCGCAGC<br>ATCATGGACGTGGCCGTTTTCCGTCTGTC<br>GAAGCGTGACCGACGAGCTGGCGAGGT<br>GATCCGCTACGAGCTTCCAGACGGGCAC<br>GTAGAGGTTTCCGCAGGGCCGGCCGGCA<br>TGGCCAGTGTGTGGGATTACGACCTGGTA<br>CTGATGGCGGTTTCCCATCTAACCGAATC<br>CATGAACCGATACCGGGAAGGGAAGGGA<br>GACAAGCCCGGCCGCGTGTTCCGTCCAC<br>ACGTTGCGGACGTACTCAAGTTCTGCCG<br>GCGAGCCGATGGCGGAAAGCAGAAAGAC<br>GACCTGGTAGAAACCTGCATTCGGTTAAA<br>CACCACGCACGTTGCCATGCAGCGTACG<br>AAGAAGGCCAAGAACGGCCGCCTGGTGA<br>CGGTATCCGAGGGTGAAGCCTTGATTAGC<br>CGCTACAAGATCGTAAAGAGCGAAACCGG<br>GCGGCCGGAGTACATCGAGATCGAGCTA<br>GCTGATTGGATGTACCGCGAGATCACAGA<br>AGGCAAGAACCCGGACGTGCTGACGGTT<br>CACCCCGATTACTTTTTGATCGATCCCGG<br>CATCGGCCGTTTTCTCTACCGCCTGGCAC<br>GCCGCGCCGCAGGCAAGGCAGAAGCCA<br>GATGGTTGTTCAAGACGATCTACGAACGC<br>AGTGGCAGCGCCGGAGAGTTCAAGAAGT<br>TCTGTTTCACCGTGCGCAAGCTGATCGGG<br>TCAAATGACCTGCCGGAGTACGATTTGAA<br>GGAGGAGGCGGGGCAGGCTGGCCCGAT<br>CCTAGTCATGCGCTACCGCAACCTGATCG<br>AGGGCGAAGCATCCGCCGGTTCCTAATGT<br>ACGGAGCAGATGCTAGGGCAAATTGCCCT<br>AGCAGGGGAAAAAGGTCGAAAAGGCCTC<br>TTTCCTGTGGATAGCACGTACATTGGGAA<br>CCCAAAGCCGTACATTGGGAACCGGAAC<br>CCGTACATTGGGAACCCAAAGCCGTACAT<br>TGGGAACCGGTCACACATGTAAGTGACTG<br>ATATAAAAGAGAAAAAAGGCGATTTTTCCG<br>CCTAAAACTCTTTAAAACTTATTAAAACTCT<br>TAAAACCCGCCTGGCCTGTGCATAACTGT<br>CTGGCCAGCGCACAGCCCAAGAGCTGCA<br>AAAAGCGCCTACCCTTCGGTCGCTGCGC<br>TCCCTACGCCCCGCCGCTTCGCGTCGGC<br>CTATCGCGGCCGCTGGCCGCTCAAAAAT<br>GGCTGGCCTACGGCCAGGCAATCTACCA<br>GGGCGCGGACAAGCCTGATCCTTCAACT |

| | | | |
| --- | --- | --- | --- |
| | | | CAGCAAAAGTTCGATTTATTCAACAAAGCC<br>ACGTTGTGTCTCAAAATCTCTGATGTTACA<br>TTGCACAAGATAAAAATATATCATCATGAAC<br>AATAAAACTGTCTGCTTACATAAACAGTAAT<br>ACAAGGGGTGTTATGAGCCATATTCAACG<br>GGAAACGTCTTGCTCCAGGCCGCGATTAA<br>ATTCCAACATGGATGCTGATTTATATGGGT<br>ATAAATGGGCTCGCGATAATGTCGGGCAA<br>TCAGGTGCGACAATCTATCGATTGTATGG<br>GAAGCCCGATGCGCCAGAGTTGTTTCTGA<br>AACATGGCAAAGGTAGCGTTGCCAATGAT<br>GTTACAGATGAGATGGTCAGACTAAACTG<br>GCTGACGGAATTTATGCCTCTTCCGACCA<br>TCAAGCATTTTATCCGTACTCCTGATGATG<br>CATGGTTACTCACCACTGCGATCCCCGGG<br>AAAACAGCATTCCAGGTATTAGAAGAATAT<br>CCTGATTCAGGTGAAAATATTGTTGATGCG<br>CTGGCAGTGTTCCTGCGCCGGTTGCATTC<br>GATTCCTGTTTGTAATTGTCCTTTTAACAG<br>CGATCGCGTATTTCGCCTCGCTCAGGCGC<br>AATCACGAATGAATAACGGTTTGGTTGATG<br>CGAGTGATTTTGATGACGAGCGTAATGGC<br>TGGCCTGTTGAACAAGTCTGGAAAGAAAT<br>GCATAAGCTTTTGCCATTCTCACCGGATTC<br>AGTCGTCACTCATGGTGATTTCTCACTTG<br>ATAACCTTATTTTTGACGAGGGGAAATTAA<br>TAGGTTGTATTGATGTTGGACGAGTCGGA<br>ATCGCAGACCGATACCAGGATCTTGCCAT<br>CCTATGGAACTGCCTCGGTGAGTTTTCTC<br>CTTCATTACAGAAACGGCTTTTTCAAAAAT<br>ATGGTATTGATAATCCTGATATGAATAAATT<br>GCAGTTTCATTTGATGCTCGATGAGTTTTT<br>CTAATCAGAATTGGTTAATTGGTTGTAACA<br>CAATCTGATGGGCTGCCTGTATCGAGTGG<br>TGATTTTGTGCCGAGCTGCCGGTCGGGG<br>AGCTGTTGGCTGGCTGGTGGCAGGATATA<br>TTGTGGTGTAAACAAATTGACGCTTAGAC<br>AACTTAATAACACATTGCGGACGTTTTTAA<br>TGTACTGGGGT |
| pTKS_L1_002<br>Kan/ColE1_pVS_K599 | Backbone | Backbone for lvl2 assembly; Kanamycin resistance - pMB1/pUC (*E. coli*) - pVS1 OriV (*R. rhizogenes)* - K599 borders | AACATGAGACGAGAGAAAGTGAAACGTG<br>ATTTCATGCGTCATTTTGAACATTTTGTAAA<br>TCTTATTTAATAATGTGTGCGGCAATTCAC<br>ATTTAATTTATGAATGTTTTCTTAACATCGC<br>GGCAACTCAAGAAACGGCAGGTTCGGAT<br>CTTAGCTACTAGAGAAAGAGGAGAAATAC<br>TAGATGCGTAAAGGCGAAGCAGTGATCAA<br>AGAATTTATGCGCTTCAAAGTTCACATGGA<br>AGGTTCTATGAACGGCCACGAATTTGAAA<br>TTGAAGGTGAAGGCGAAGGTCGTCCATAC |

| | | | |
|---|---|---|---|
| | | | GAAGGTACTCAAACCGCAAAACTGAAAGT<br>TACCAAAGGTGGTCCACTGCCATTTTCTT<br>GGGATATTCTGTCTCCACAATTTATGTACG<br>GTTCTCGTGCATTTATCAAACACCCAGCA<br>GATATTCCAGACTACTACAAACAATCTTTT<br>CCGGAAGGTTTCAAATGGGAACGTGTTAT<br>GAATTTTGAAGATGGTGGTGCAGTTACGG<br>TTACCCAAGATACCTCTCTGGAAGATGGTA<br>CTCTGATCTACAAAGTTAAACTGCGTGGTA<br>CTAACTTTCCACCAGATGGTCCAGTTATGC<br>AGAAAAAAACCATGGGTTGGGAAGCATCT<br>ACCGAACGTCTGTACCCAGAAGATGGCGT<br>TCTGAAAGGTGATATCAAAATGGCACTGC<br>GTCTGAAAGATGGCGGTCGTTACCTGGCA<br>GATTTCAAAACCACCTACAAAGCGAAAAA<br>ACCAGTTCAAATGCCAGGTGCATACAACG<br>TTGATCGTAAACTGGATATTACCAGCCACA<br>ACGAAGATTACACCGTTGTTGAACAATAC<br>GAACGTTCTGAAGGCCGTCACTCTACCG<br>GTGGTATGGATGAACTGTACAAATAACCA<br>GGCATCAAATAAAACGAAAGGCTCAGTCG<br>AAAGACTGGGCCTTTCGTTTTATCTGTTGT<br>TTGTCGGTGAACGCTCTCTACTAGAGTCA<br>CACTGGCTCACCTTCGGGTGGGCCTTTC<br>TGCGTTTATACGTCTCAAGACTGGGTGATA<br>TTATTACCTAACATGAGATTGTTATTTGACA<br>GGATATATCCCCTTGTCTAGTTCGTCAGTT<br>CGTCAGTTCGTCAGTTCGTCAGTTCGTCA<br>GTTCGTCAGTTCGTCAGTTCGTCAGTTCG<br>TCAGTTCGTCAGTTCGTCAGTTCGTCAGT<br>TCGTCAGTTCGTCAGTTCGTCAGTTCGTC<br>AGTTCGTCAGTTCATTAACATTGCTCCGC<br>GCTTGCCTGATTTGAGAGGTTGTCTCATG<br>ACCAAAATCCCTTAACGTGAGTTTTCGTTC<br>CACTGAGCGTCAGACCCCGTAGAAAAGAT<br>CAAAGGATCTTCTTGAGATCCTTTTTTTCT<br>GCGCGTAATCTGCTGCTTGCAAACAAAAA<br>AACCACCGCTACCAGCGGTGGTTTGTTTG<br>CCGGATCAAGAGCTACCAACTCTTTTTCC<br>GAAGGTAACTGGCTTCAGCAGAGCGCAG<br>ATACCAAATACTGTTCTTCTAGTGTAGCCG<br>TAGTTAGGCCACCACTTCAAGAACTCTGT<br>AGCACCGCCTACATACCTCGCTCTGCTAA<br>TCCTGTTACCAGTGGCTGCTGCCAGTGG<br>CGATAAGTCGTGTCTTACCGGGTTGGACT<br>CAAGACGATAGTTACCGGATAAGGCGCAG<br>CGGTCGGGCTGAACGGGGGGTTCGTGC<br>ACACAGCCCAGCTTGGAGCGAACGACCT<br>ACACCGAACTGAGATACCTACAGCGTGAG<br>CTATGAGAAAGCGCCACGCTTCCCGAAG |

| | | | |
|---|---|---|---|
| | | | GGAGAAAGGCGGACAGGTATCCGGTAAG<br>CGGCAGGGTCGGAACAGGAGAGCGCAC<br>GAGGGAGCTTCCAGGGGGAAACGCCTG<br>GTATCTTTATAGTCCTGTCGGGTTTCGCCA<br>CCTCTGACTTGAGCGTCGATTTTTGTGAT<br>GCTCGTCAGGGGGGCGGAGCCTATGGAA<br>AAACGCCAGCAACGCGGCCTTTTTACGGT<br>TCCTGGCCTTTTGCTGGCCTTTTGCTCAC<br>ATGTTCTTTCCTGCGTTATCCCCTGATTCT<br>GTGGATAACCGTCTGAAGAAACCGAGCG<br>CCGCCGTCTAAAAAGGTGATGTGTATTTG<br>AGTAAAACAGCTTGCGTCATGCGGTCGCT<br>GCGTATATGATGCGATGAGTAAATAAACAA<br>ATACGCAAGGGGAACGCATGAAGGTTATC<br>GCTGTACTTAACCAGAAAGGCGGGTCAG<br>GCAAGACGACCATCGCAACCCATCTAGCC<br>CGCGCCCTGCAACTCGCCGGGGCCGATG<br>TTCTGTTAGTCGATTCCGATCCCCAGGGC<br>AGTGCCCGCGATTGGGCGGCCGTGCGG<br>GAAGATCAACCGCTAACCGTTGTCGGCAT<br>CGACCGCCCGACGATTGACCGCGACGTG<br>AAGGCCATCGGCCGGCGCGACTTCGTAG<br>TGATCGACGGAGCGCCCCAGGCGGCGG<br>ACTTGGCTGTGTCCGCGATCAAGGCAGC<br>CGACTTCGTGCTGATTCCGGTGCAGCCAA<br>GCCCTTACGACATATGGGCCACCGCCGAC<br>CTGGTGGAGCTGGTTAAGCAGCGCATTG<br>AGGTCACGGATGGAAGGCTACAAGCGGC<br>CTTTGTCGTGTCGCGGGCGATCAAAGGC<br>ACGCGCATCGGCGGTGAGGTTGCCGAGG<br>CGCTGGCCGGGTACGAGCTGCCCATTCT<br>TGAGTCCCGTATCACGCAGCGCGTGAGC<br>TACCCAGGCACTGCCGCCGCCGGCACAA<br>CCGTTCTTGAATCAGAACCCGAGGGCGA<br>CGCTGCCCGCGAGGTCCAGGCGCTGGC<br>CGCTGAAATTAAATCAAAACTCATTTGAGT<br>TAATGAGGTAAAGAGAAAATGAGCAAAAG<br>CACAAACACGCTAAGTGCCGGCCGTCCG<br>AGCGCACGCAGCAGCAAGGCTGCAACGT<br>TGGCCAGCCTGGCAGACACGCCAGCCAT<br>GAAGCGGGTCAACTTTCAGTTGCCGGCG<br>GAGGATCACACCAAGCTGAAGATGTACGC<br>GGTACGCCAAGGCAAGACCATTACCGAG<br>CTGCTATCTGAATACATCGCGCAGCTACC<br>AGAGTAAATGAGCAAATGAATAAATGAGTA<br>GATGAATTTTAGCGGCTAAAGGAGGCGGC<br>ATGGAAAATCAAGAACAACCAGGCACCGA<br>CGCCGTGGAATGCCCCATGTGTGGAGGA<br>ACGGGCGGTTGGCCAGGCGTAAGCGGCT<br>GGGTTGCCTGCCGGCCCTGCAATGGCAC |

| | | | |
|---|---|---|---|
| | | | TGGAACCCCCAAGCCCGAGGAATCGGCG<br>TGAGCGGTCGCAAACCATCCGGCCCGGT<br>ACAAATCGGCGCGGCGCTGGGTGATGAC<br>CTGGTGGAGAAGTTGAAGGCCGCGCAGG<br>CCGCCCAGCGGCAACGCATCGAGGCAGA<br>AGCACGCCCCGGTGAATCGTGGCAAGCG<br>GCCGCTGATCGAATCCGCAAAGAATCCCG<br>GCAACCGCCGGCAGCCGGTGCGCCGTC<br>GATTAGGAAGCCGCCCAAGGGCGACGAG<br>CAACCAGATTTTTTCGTTCCGATGCTCTAT<br>GACGTGGGCACCCGCGATAGTCGCAGCA<br>TCATGGACGTGGCCGTTTTCCGTCTGTCG<br>AAGCGTGACCGACGAGCTGGCGAGGTGA<br>TCCGCTACGAGCTTCCAGACGGGCACGT<br>AGAGGTTTCCGCAGGGCCGGCCGGCATG<br>GCCAGTGTGTGGGATTACGACCTGGTACT<br>GATGGCGGTTTCCCATCTAACCGAATCCA<br>TGAACCGATACCGGGAAGGGAAGGGAGA<br>CAAGCCCGGCCGCGTGTTCCGTCCACAC<br>GTTGCGGACGTACTCAAGTTCTGCCGGC<br>GAGCCGATGGCGGAAAGCAGAAAGACGA<br>CCTGGTAGAAACCTGCATTCGGTTAAACA<br>CCACGCACGTTGCCATGCAGCGTACGAA<br>GAAGGCCAAGAACGGCCGCCTGGTGACG<br>GTATCCGAGGGTGAAGCCTTGATTAGCCG<br>CTACAAGATCGTAAAGAGCGAAACCGGGC<br>GGCCGGAGTACATCGAGATCGAGCTAGCT<br>GATTGGATGTACCGCGAGATCACAGAAGG<br>CAAGAACCCGGACGTGCTGACGGTTCAC<br>CCCGATTACTTTTTGATCGATCCCGGCATC<br>GGCCGTTTTCTCTACCGCCTGGCACGCC<br>GCGCCGCAGGCAAGGCAGAAGCCAGATG<br>GTTGTTCAAGACGATCTACGAACGCAGTG<br>GCAGCGCCGGAGAGTTCAAGAAGTTCTG<br>TTTCACCGTGCGCAAGCTGATCGGGTCAA<br>ATGACCTGCCGGAGTACGATTTGAAGGAG<br>GAGGCGGGGCAGGCTGGCCCGATCCTAG<br>TCATGCGCTACCGCAACCTGATCGAGGG<br>CGAAGCATCCGCCGGTTCCTAATGTACGG<br>AGCAGATGCTAGGGCAAATTGCCCTAGCA<br>GGGGAAAAAGGTCGAAAAGGCCTCTTTC<br>CTGTGGATAGCACGTACATTGGGAACCCA<br>AAGCCGTACATTGGGAACCGGAACCCGTA<br>CATTGGGAACCCAAAGCCGTACATTGGGA<br>ACCGGTCACACATGTAAGTGACTGATATAA<br>AAGAGAAAAAAGGCGATTTTTCCGCCTAA<br>AACTCTTTAAAACTTATTAAAACTCTTAAAA<br>CCCGCCTGGCCTGTGCATAACTGTCTGG<br>CCAGCGCACAGCCCAAGAGCTGCAAAAA<br>GCGCCTACCCTTCGGTCGCTGCGCTCCC |

| | | | |
| --- | --- | --- | --- |
| | | | TACGCCCCGCCGCTTCGCGTCGGCCTAT<br>CGCGGCCGCTGGCCGCTCAAAAATGGCT<br>GGCCTACGGCCAGGCAATCTACCAGGGC<br>GCGGACAAGCCTGATCCTTCAACTCAGCA<br>AAAGTTCGATTTATTCAACAAAGCCACGTT<br>GTGTCTCAAAATCTCTGATGTTACATTGCA<br>CAAGATAAAAATATATCATCATGAACAATAA<br>AACTGTCTGCTTACATAAACAGTAATACAA<br>GGGGTGTTATGAGCCATATTCAACGGGAA<br>ACGTCTTGCTCCAGGCCGCGATTAAATTC<br>CAACATGGATGCTGATTTATATGGGTATAA<br>ATGGGCTCGCGATAATGTCGGGCAATCAG<br>GTGCGACAATCTATCGATTGTATGGGAAG<br>CCCGATGCGCCAGAGTTGTTTCTGAAACA<br>TGGCAAAGGTAGCGTTGCCAATGATGTTA<br>CAGATGAGATGGTCAGACTAAACTGGCTG<br>ACGGAATTTATGCCTCTTCCGACCATCAA<br>GCATTTTATCCGTACTCCTGATGATGCATG<br>GTTACTCACCACTGCGATCCCCGGGAAAA<br>CAGCATTCCAGGTATTAGAAGAATATCCTG<br>ATTCAGGTGAAAATATTGTTGATGCGCTGG<br>CAGTGTTCCTGCGCCGGTTGCATTCGATT<br>CCTGTTTGTAATTGTCCTTTTAACAGCGAT<br>CGCGTATTTCGCCTCGCTCAGGCGCAATC<br>ACGAATGAATAACGGTTTGGTTGATGCGA<br>GTGATTTTGATGACGAGCGTAATGGCTGG<br>CCTGTTGAACAAGTCTGGAAAGAAATGCA<br>TAAGCTTTTGCCATTCTCACCGGATTCAGT<br>CGTCACTCATGGTGATTTCTCACTTGATAA<br>CCTTATTTTTGACGAGGGGAAATTAATAGG<br>TTGTATTGATGTTGGACGAGTCGGAATCG<br>CAGACCGATACCAGGATCTTGCCATCCTA<br>TGGAACTGCCTCGGTGAGTTTTCTCCTTC<br>ATTACAGAAACGGCTTTTTCAAAAATATGG<br>TATTGATAATCCTGATATGAATAAATTGCAG<br>TTTCATTTGATGCTCGATGAGTTTTTCTAAT<br>CAGAATTGGTTAATTGGTTGTAACACAATC<br>CGAATAGGTTGCGGCTATCATCGCTCTTG<br>ATCATGGCGCACCTCATAAGCGACCCAAG<br>GCAAAGCACGATGTCGCCTTATGTGGGGT<br>GGCAGGATATATTGTGGTGTAAACGAGCT<br>AAGTACAAGAGCTTTGAAGCGATTTTTGA<br>GCACGTTTTTGC |
